# Compact recirculating flow tanks for biological experiments

**DOI:** 10.64898/2026.11.25.769203

**Authors:** Eric D. Tytell, Naman Daga

## Abstract

Flow tanks allow researchers to study how fish swim against a controlled current. For these experiments, the water should move evenly and steadily through the area where the fish swim. Commercial systems are expensive, so many researchers build their own flow tanks, with relatively little guidance on how best to construct them. Our goal was to design affordable compact flow tanks, one large enough for small to medium-sized fishes (up to 20-30cm total) length, and a small inexpensive version for fishes around the size of zebrafish (up to 2-3cm total length). We started from a design by Vogel and LaBarbera that drives water around a closed loop of roughly constant cross-section with a slow propeller, but some of its construction guidelines were based on experience rather than systematic tests. We therefore used computational fluid dynamics (CFD) to compare corner shapes and vane layouts before building our tank. The CFD showed that a smooth curve leading into the working section made the flow most even, and that vanes raised the slow flow near the floor. We then built the large tank, with a 25 × 25 cm cross-section, and a mini flow tank, a smaller and more accessible version for fishes around the size of zebrafish. We measured their flow using particle image velocimetry (PIV) and compared it with the CFD. The large tank produced currents of about 4.4–50 cm/s, with relatively steady flow at higher speeds (turbulence intensity below 4%). Flow straighteners removed most of the difference in water speed from the bottom to the top of the tank. With both straighteners and vanes installed, speeds stayed within about 10% of the average over most of the water depth. However, averaged across flow speeds, water near the side walls moved about 35% slower than the mean, a difference that a 3D CFD model of the tank did not predict. The mini tank produced currents of about 0.6–6.6 cm/s. These results show that CFD can help researchers choose a tank layout before building it, but direct measurements are still needed to establish the flow conditions fish actually experience.

## 1. Introduction

Most aquatic animals live in moving water, and much of their shape and behavior makes sense only in light of that flow (Statzner et al., 1988; Vogel, 1994; Vogel and LaBarbera, 1978). Sessile animals have to withstand drag without breaking or being torn loose (Koehl, 1984), and fishes have to produce enough thrust to hold their position in a current. Flow tanks let biologists study these problems in the laboratory by putting an animal or a model of one into a flow that they control. Flow tanks have become standard tools for measuring swimming performance and energetics in fishes (Brett, 1964; Ellerby and Herskin, 2013) and for visualizing the flow around the body (Tytell and Lauder, 2004).

These experiments depend on the flow in the tank’s working section being even and steady. If speed varies across the section, a fish’s swimming speed depends on where it holds station, and two trials at the same motor setting may not be comparable. Turbulence matters as well. Depending on its intensity and scale, turbulence can raise or lower the energy a fish spends swimming (Enders et al., 2003; Liao, 2007; van der Hoop et al., 2018), so turbulence made by the tank itself can change the result of an experiment. Flumes used for biological work differ considerably in the flow they produce (Jonsson et al., 2006), so the flow in each tank has to be measured rather than assumed.

Getting such flow usually takes space and money. Engineering water and wind tunnels reach very even, low-turbulence flow with a series of flow-conditioning parts upstream of the working section, which often include a settling chamber, a honeycomb (a flow straightener made of many short tubes), screens that straighten the flow and break up large eddies, and a contraction section that accelerates the flow and evens it out further (Barlow et al., 1999; Mehta and Bradshaw, 1979). Placed one after another, these parts make the tunnel long (Barlow et al., 1999; Mehta and Bradshaw, 1979).

Such systems often recirculate the flow with standard circular pipes and pumps, which simplifies some aspects of the design, but leads to problems when joining the circular pipe cross-section with the rectangular cross-section of the working section and flow conditioning sections. Without an extensive flow conditioning section, the pipe would cause a jet through the center of the working section, leading to uneven flow.

Making such a tunnel compact without losing flow quality is a design problem even for specialist facilities (Breuer et al., 2022). Commercial swim tunnels save the work of building one, but even small systems can cost more than US$20,000 (Drown et al., 2020), and small commercial flumes often come with little information about their flow (Lewis et al., 2024). Many researchers thus resort to designing and building their own flow tanks, with relatively little guidance on how best to construct them.

Vogel and LaBarbera (1978) provided a design that suits these limits and is appropriate for primarily biological studies. Rather than using piping, they suggested a closed loop of roughly constant cross-section, with no settling tank, driven by a slowly turning propeller and with bundles of short tubes to straighten the flow. Since no water has to be lifted and a slow propeller makes little turbulence, this design needs much less power and space than an engineering water tunnel (Vogel and LaBarbera, 1978). They also gave rules of thumb, for example that corners should be eased with pipe elbows or with flat plates set at 45° (Vogel and LaBarbera, 1978). These rules came from experience with several tanks rather than from systematic tests, and the authors presented their construction details as examples rather than fixed rules (Vogel and LaBarbera, 1978). As far as we know, no one has systematically tested which features of this simpler kind of tank control how even the flow is in its working section.

Several design choices could matter: the number and shape of the corners, the number and type of vanes used to even out the flow around the corners, flow straighteners, and the position of the propeller. Testing each one by building it is slow and expensive. Computational fluid dynamics (CFD) makes it possible to compare layouts before anything is cut, and it has been used to improve the vanes and the honeycomb flow straightener of a larger circulating water channel (Pullinger and Sargison, 2007). But CFD only helps if its predictions match the flow in the real tank.

Here we describe a compact recirculating flow tank with a 25 × 25 cm cross-section for small to medium-sized fishes, based on Vogel and LaBarbera’s design (1978), and a smaller, more accessible version for fishes around the size of zebrafish (Fig. 1). Our aim was a tank that fits limited floor space and budget, gives flow even and steady enough for fish experiments, and can be built by other labs. We used CFD to choose the corner and vane layout. Then we built both tanks and measured their flow with particle image velocimetry (PIV). We report their speed range and turbulence, show which parts of the design made the flow even, and compare the PIV with the CFD, so that others can judge how far to trust CFD when designing their own tank.

**Fig. 1.**
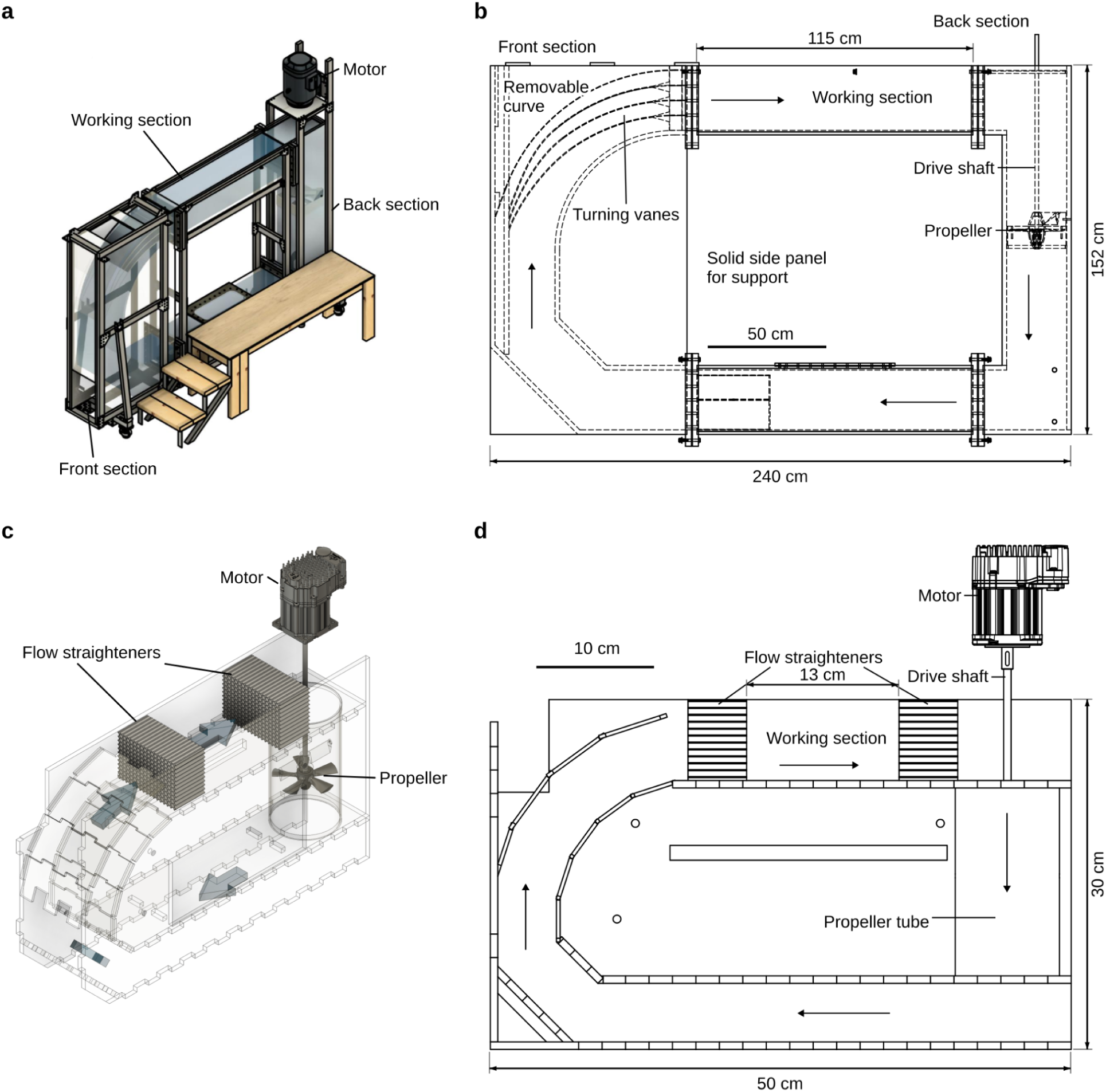
The large tank (a,b) and the mini tank (c,d). (a,c) 3D views of the Fusion 360 models. (b,d) Side views, with the main dimensions labeled. Arrows in (b,d) and the blue arrows in (c) show the direction of flow. Dashed lines in (b) are edges hidden behind the near wall. Scale bars: 50 cm (b) and 10 cm (d).

## 2. Methods

### 2.1 CFD in COMSOL

We used CFD to compare design options before building the tank and, once it was built, to compare with the PIV. All models were built and solved in COMSOL Multiphysics 6.3 with the CFD Module (COMSOL AB, Stockholm, Sweden). We used two kinds of models. To compare corner layouts and vanes, we used 2D models of a vertical cross-section along the length of the tank, which solve quickly and are easy to change. To compare with the PIV measurements, we used a 3D model of the whole tank with the final layout and three vanes, because only a 3D model includes the side walls and can be sliced at the positions of both light sheets.

We used the 2D models to compare the number and type of corners in the loop: square (90°) corners, corners cut at 45° and a smooth curve leading into the working section. In these models, water flows along the working section at the top of the loop, down the right-hand leg, back along the bottom and up the left-hand leg. As a baseline, we used the original design of Vogel and LaBarbera (1978), with all four corners cut at 45°. We compared it with a layout with a smooth curve into the working section and square corners elsewhere, and with two layouts that also had one or two 45° corners: the bottom corner of the front section, or that corner and the corner at the downstream end of the working section.

We then used the 2D models to test whether vanes could even out the flow, speeding up the slow region near the bottom of the working section and slowing the fast region near the top. These models used the loop shape we built: a smooth curve into the working section, an angled bottom corner and square corners elsewhere. We compared no vanes with two layouts of three vanes (1 and 2) that differed in how the vanes were spaced.

The vanes were spaced to even out the flow profile based on the computed flow through the front section. We integrated the flow profile and chose the spacing between vanes so that each inflow section between the vanes captured the same volume flux. The outflow sections were then equally spaced so that the volume flux would be relatively constant over the profile. Because each vane has its own boundary layer that slows the flow, we experimented with different numbers of vanes. Higher numbers of vanes potentially even out the volume flux more, but also create more slow flow regions near the vanes.

The models did not include the propeller or flow straighteners. Instead, the loop was cut open in the right-hand leg, and water entered through an inlet at a uniform 20 cm/s and left through an outlet. The 3D model was 25 cm deep. In the real tank, the water was about 23 cm deep on average and varied by about ±1.5 cm between experiments. We could not fill it much above 24 cm, because water spilled out at high speeds.

All models were solved for steady (time-averaged) flow. The corner models and the 3D model used the standard k–ε turbulence model (Launder and Spalding, 1974), and the vane models used the SST model (Menter, 1994). To see how much the choice of turbulence model mattered, we also solved the 2D model of the final layout with the SST (Menter, 1994) and v2-f (Durbin, 1991) models. All vane models used the same settings, so they can be compared with each other.

The 2D layout models used COMSOL’s ‘Normal’ mesh (3,489–5,057 elements), and the vane models used the ‘Fine’ mesh (13,778 elements without vanes and about 40,000 with vanes, because the mesh is refined around each vane). All 2D meshes were physics-controlled, with quadrilateral boundary-layer elements along the walls. The 3D model had about 2.4 million elements (mostly tetrahedra, with prism boundary-layer elements along the walls).

We exported the CFD results from COMSOL and analyzed and plotted them in R (R Core Team, 2025).

### 2.2 Design in Fusion

Both tanks were designed using Fusion 360. Full 3D models and 2D drawings for assembly are available (supplemental materials stored on LabArchives; doi to be issued upon publication). The large tank was designed to fit in a room about 290 cm across and the mini tank was designed to fit into a standard 10-gallon glass aquarium. For both tanks, our goal was to simplify fabrication as much as possible.

#### 2.2.1 Large flow tank

The large tank was designed in four sections, joined with flanges and gaskets, all constructed from 0.75” thick acrylic. The working section and back section are open at the top, allowing a fish to be placed in the working section, and providing space so that the drive shaft from the motor comes down from above. This design avoids the need for any sort of sealed rotary bearing for a motor shaft that could potentially leak. The bottom section is closed, but has an access hatch that can be opened if parts fall into the bottom or if an animal escapes the working section. The inner wall of the front section contains a bent and curved piece of acrylic, formed in a large oven. The inner section is sandwiched between two pieces of acrylic, and the upper part of the curve is a separate piece that inserts from the top, which guides the flow around the curve but is not fully sealed. Vanes are made from flexible polycarbonate and are inserted in slots in the sides of the front section.

#### 2.2.2 Mini flow tank

The mini flow tank was designed to be laser cut from 0.25” and 0.125” thick acrylic and then assembled without glue. The pieces are held in place with tabs and notches and are held together with two long screws. It is not designed to be watertight, but instead to sit inside a standard aquarium. The structure guides the water around in the loop, providing a steady flow.

### 2.3 Construction

The large tank was fabricated by Altec Plastics (South Boston, MA) based on the design (supplemental materials stored on LabArchives; doi to be issued upon publication), with most walls made from 0.75” thick clear acrylic. The cost could be reduced by making the walls for the front and back sections from an opaque plastic, 0.625” thick. Most pieces were cut to size then had slots machined to glue corners together. The inner curved section for the front section was formed into shape using an oven.

The flanges that join each section are made from 1” thick acrylic, which was then machined flat to ensure a good seal with the gasket material. Gaskets were made from 0.125” thick EPDM flat gasket material and cut to size with a scalpel or a 0.375” hole punch. The flanges are secured together with 3/8-16 bolts with locknuts.

The upper curved piece in the front section guides the water around the bend, but is not watertight and is removable. Both it and the vanes are constructed from polycarbonate, which is flexible enough to bend into the correct radius. The vanes slide into slots in the outer walls, holding them in place. The slots closest to the working section open up into ‘V’ shapes, so that the vanes can be adjusted up or down slightly to even out the vertical flow profile.

The tank is supported on an aluminum frame (80/20) with casters so that it can be moved and adjustable feet to secure it in place. There is also a frame around the upper parts of the acrylic tank and working section, which serves to support the weight and to help prevent the walls from bowing outward.

The motor and controller are an SEW-Eurodrive inverter-duty AC motor, 3.7 kW (5 hp), driven by a SEW-Eurodrive MOVITRAC LTE drive (4 kW, MCLTEB00405A3420). The shaft is made from fiberglass to prevent transmitting electrical noise into the water, which helps for making low-noise electromyography recordings. Similarly, the motor is supported on an aluminum frame that is separate from the frame around the tank, to reduce the vibrations that are transmitted to the tank. The motor weighs about 56 kg. For safety, it was therefore also secured to the wall. The shaft is secured in place with a 3D printed guide that holds a simple Teflon bearing, and is then connected to a 3D printed propeller. We include several propeller designs that produce different ranges of flow speeds (supplemental materials stored on LabArchives; doi to be issued upon publication).

Fig. 1 shows both tanks, and Table 1 lists their specifications.

**Table 1.** Specifications of the two tanks. Costs are approximate.

|  | Large tank | Mini tank |
|---|---|---|
| Working section (length × width × height) | 115 × 25 × 25 cm (water about 23 cm deep) | About 13 × 10 × 7 cm (water about 4 cm deep) |
| Speed range | About 4.4–50 cm/s | About 0.6–6.6 cm/s |
| Water volume | About 385 L at the 23 cm fill depth | About 8.6 L |
| Overall size (length × width × height) | About 240 × 35.7 × 152 cm, without the stairs | About 49.5 × 11.3 × 30 cm (about 44 cm tall with the motor); sits inside a standard 10-gallon aquarium |
| Motor and controller | SEW-Eurodrive inverter-duty AC motor, 3.7 kW (5 hp), driven by a SEW-Eurodrive MOVITRAC LTE drive (4 kW, MCLTEB00405A3420) | Teknic ClearPath CPM-MCPV-2310D-ELN integrated servo motor, with a Teknic E3PS12-75 power supply (75 VDC); speed set in RPM in the ClearPath-MSP software |
| Flow conditioners | Three vanes and flow straighteners (straws 7 mm in diameter, 15.24 cm long) | Flow straighteners (straws 7 mm in diameter) |
| Approximate cost | Tank materials: about US\$3,800–5,000. Motor and accessories: about US\$2,300–3,500 | Tank: about US\$115–160. Motor and accessories: about US\$640 |

The large tank (a) has flow straighteners and three vanes in the corner just upstream of the working section, at 6.4, 12.6 and 18.9 cm above the floor. Its flow straighteners are standard circular straw honeycombs (polypropylene; Plascore Inc., Zeeland, MI, USA), made of straws 15.24 cm long and 7 mm in diameter, at the upstream and downstream ends of the working section. The mini tank has flow straighteners but no vanes.

### 2.4 PIV

We measured the flow in the working section of both tanks with 2D PIV. We seeded the water with near-neutrally buoyant plastic particles, about 50 µm across (V3V large size seed particles, model 10090; TSI Inc., Shoreview, MN, USA), and let them spread through the tank for a few minutes before recording. A continuous laser (Opus MPC 6000) made the light sheet with a power of 1600 mW in the large tank and 50 mW in the mini tank. A high-speed camera (Phantom Miro LAB 340) recorded the sheet through the side wall of the working section, at 2048 × 952 pixels and 500 images per second in the large tank (consecutive images 2 ms apart), and at 1024 × 640 pixels and 300 images per second in the mini tank (3.3 ms apart). The exposure was 1000 µs and the lens aperture was f/2.8. We recorded with the room lights off and set the scale from an image of a ruler placed in the light sheet. In the large tank, we used two light sheets: a vertical sheet along the flow at mid-width, parallel to the side walls to within about 1 mm, and a horizontal sheet at mid-depth, about 12.5 cm above the floor. The camera view of the vertical sheet started at the upstream flow straightener and covered about 50 cm along the flow and almost the full water depth (0.25 mm per pixel). The view of the horizontal sheet started at the same straightener and covered the central 23 cm of the 25 cm width. In the mini tank, we used a vertical sheet at the center of the working section. The PIV analysis covered a region about 1 cm long in the middle of the working section, from 0.2 to 3.8 cm above the floor.

For the speed calibration, we recorded the large tank at 14 motor settings from 3 to 28 (arbitrary units), stepping down from the highest setting, with 10 images at each setting. We recorded the mini tank at settings from 20 to 400 RPM, with 10 images at each setting. We recorded the horizontal sheet in the large tank, with vanes and straighteners in place, at 13 settings from 2.5 to 25.

To test the flow conditioners, we made vertical-sheet recordings in the large tank with no vanes or straighteners, with straighteners only, and with both vanes and straighteners. All three were recorded at the same place in the working section as the speed calibration, with 10 images per setting. We compared their profiles after dividing each by its own mean (see below), at the three settings all of them share (3, 10 and 20).

We converted the raw recordings from Cine files to TIFF images and processed them in PIVlab 3.12 (Thielicke and Stamhuis, 2014) in MATLAB R2025b (MathWorks, Natick, MA, USA), pairing the images in order. We used interrogation windows of 64 × 64 pixels, or 96 × 96 pixels for the recordings with fewer or no flow conditioners, where smaller windows gave many spurious vectors. Windows overlapped by 50%, and all other settings were PIVlab’s defaults. All further analysis was done in R (R Core Team, 2025).

To find the mean speed, we first averaged the along-flow velocity, u, over all vectors in the light sheet in each frame. The mean speed at a motor setting is the mean of these frame averages, and we give its spread as the standard deviation across frames. We fitted a straight line to the motor setting against the mean speed for each tank by least squares.

To describe turbulence, we used both measured velocity components from the vertical planes: the along-flow velocity *u* and the vertical velocity *w*. At each vector position, we calculated the standard deviations of *u* and *w* across frames (σ*_u_* and σ*_w_*), the turbulent kinetic energy, 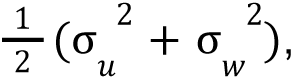 and the turbulence intensity, 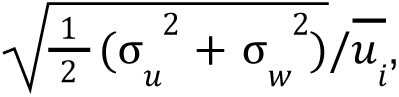 where 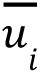 is the time-averaged mean speed at that position. Because PIV measured only two of the three velocity components, TKE leaves out the across-tank component. We report the median of each quantity over the light sheet, because the median keeps a few spurious vectors from inflating the value. We computed averages of the flow velocity over 10 frames.

To compare the shape of speed profiles between motor settings and setups, we divided each profile by its own mean speed (u/ū). For the conditioner tests, we took the median u in each 1 cm height bin in each frame, and then the mean and standard deviation of these values across frames. We used heights from 2.5 to 18.5 cm above the floor, the range covered by all three recordings.

To compare PIV with CFD, we took the median PIV speed in each 1 cm bin at each motor setting, either through the height (0.5–23.5 cm above the floor) or across the width (11.5 cm either side of the center). We divided each profile by its mean and then averaged the profiles across motor settings. The CFD profiles were taken from the part of the model’s working section between 20 and 120 cm along the flow, averaged in the same 1 cm bins and divided by their own mean. We report the root-mean-square and the largest difference between the PIV and CFD profiles, as a percentage of the mean speed.

## 3. Results

### 3.1 Design choices from CFD

We used 2D CFD to test how the shape of the corners and the layout of the vanes affected the flow in the working section.

We compared four corner layouts (Fig. 2a). Speeds are given relative to the mean speed along the vertical line across the working section (ū). The original Vogel and LaBarbera layout, with all four corners cut at 45°, produced the most uneven flow (Fig. 2). All of the layouts with a smooth curve leading into the working section produced similar flow profiles, with speed increasing from about 0.5ū at the floor to 1.25ū at 20 cm (Fig. 2b). The layouts differed more just before the curve into the working section (Fig. 2c). With no angled corners, the water in the front section ran fastest along the outer wall, at up to 1.51ū, whereas with an angled bottom corner or two angled corners it reached 1.30ū, and with four angled corners 1.25ū.

**Fig. 2.**
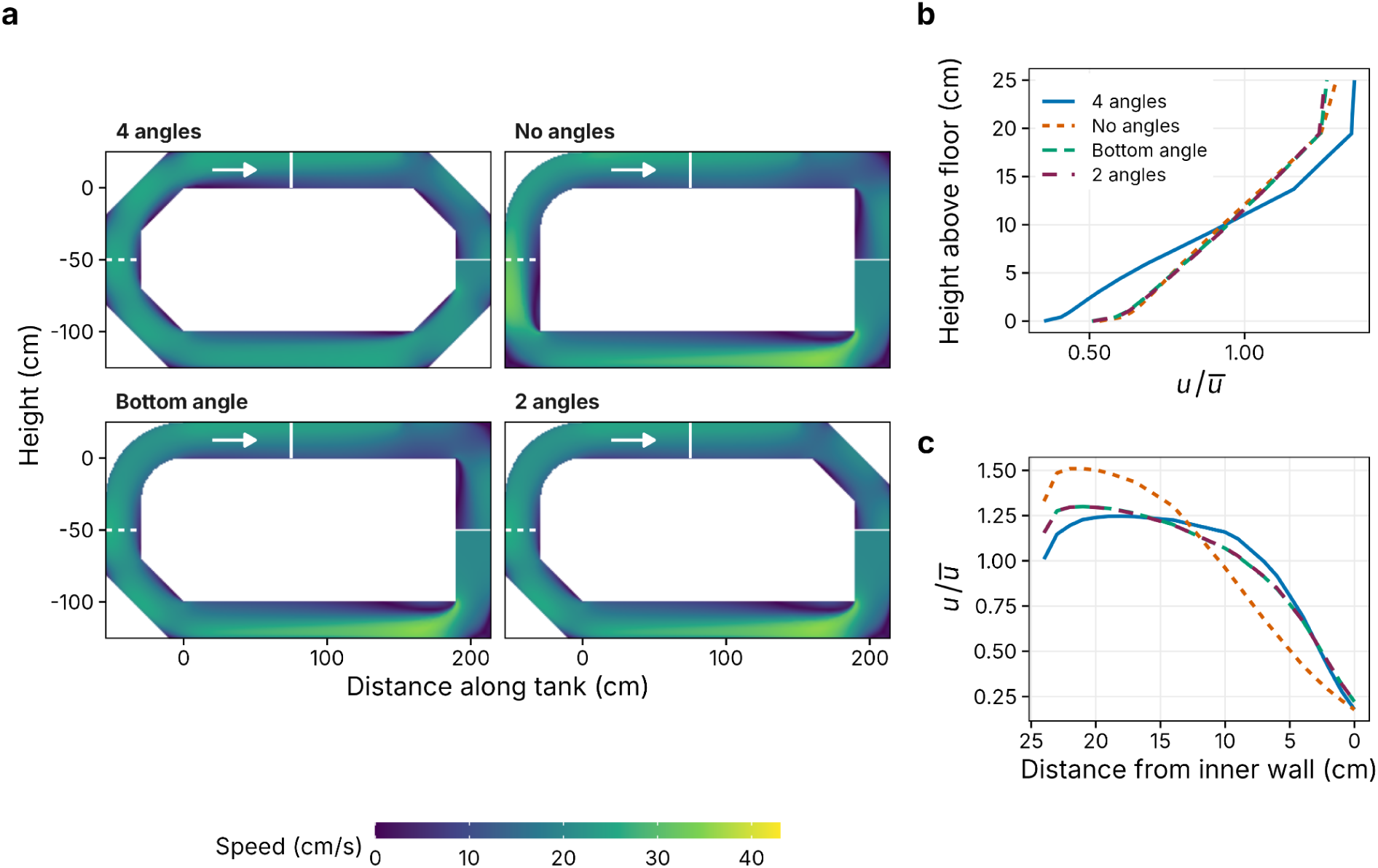
Effect of corner layout on flow in the large tank, from 2D CFD. (a) Flow speed in a 2D vertical section along the tank for four corner layouts: four 45° corners (the original Vogel and LaBarbera layout) and a smooth curve with no angled corners, an angled bottom corner, and two angled corners. All panels share the same color scale. The white arrow shows the flow direction in the working section; the solid white vertical line marks the transect plotted in b; and the dashed white line in the front section marks the cross-section plotted in c. The short white horizontal line in the right-hand leg marks where the loop was cut open for the model inlet and outlet. (b) Speed along the transect, from the floor to the surface of the working section, for each layout. (c) Speed across the front section just before the curve into the working section, from the inner wall to the outer wall. Speed (u) is divided by the mean speed along each line (ū). All models are steady k–ε simulations with an inlet speed of 20 cm/s.

We built the layout with the angled bottom corner, because it reduced the fast flow along the outer wall before the curve, compared with the layout with no angled corners, and a second angled corner gave no further improvement (Fig. 2c). Flow that reaches the curve more evenly leaves less for the vanes in the curve to correct.

In the 2D models, the vanes made the speed profile in the working section more even, raising the speed in the lower part and lowering it near the surface (Fig. 3b). Layout 2 gave the most even profile. At 2 cm above the floor, speed was 0.53ū with no vanes, 0.66ū with layout 1 and 0.71ū with layout 2, and at 20 cm it was 1.29ū, 1.24ū and 1.18ū. In the corner, the vanes split the flow into separate channels and the water sped up between them: the fastest flow in the corner was about 28 cm/s with no vanes, 38 cm/s with layout 1 and 45 cm/s with layout 2 (Fig. 3a).

**Fig. 3.**
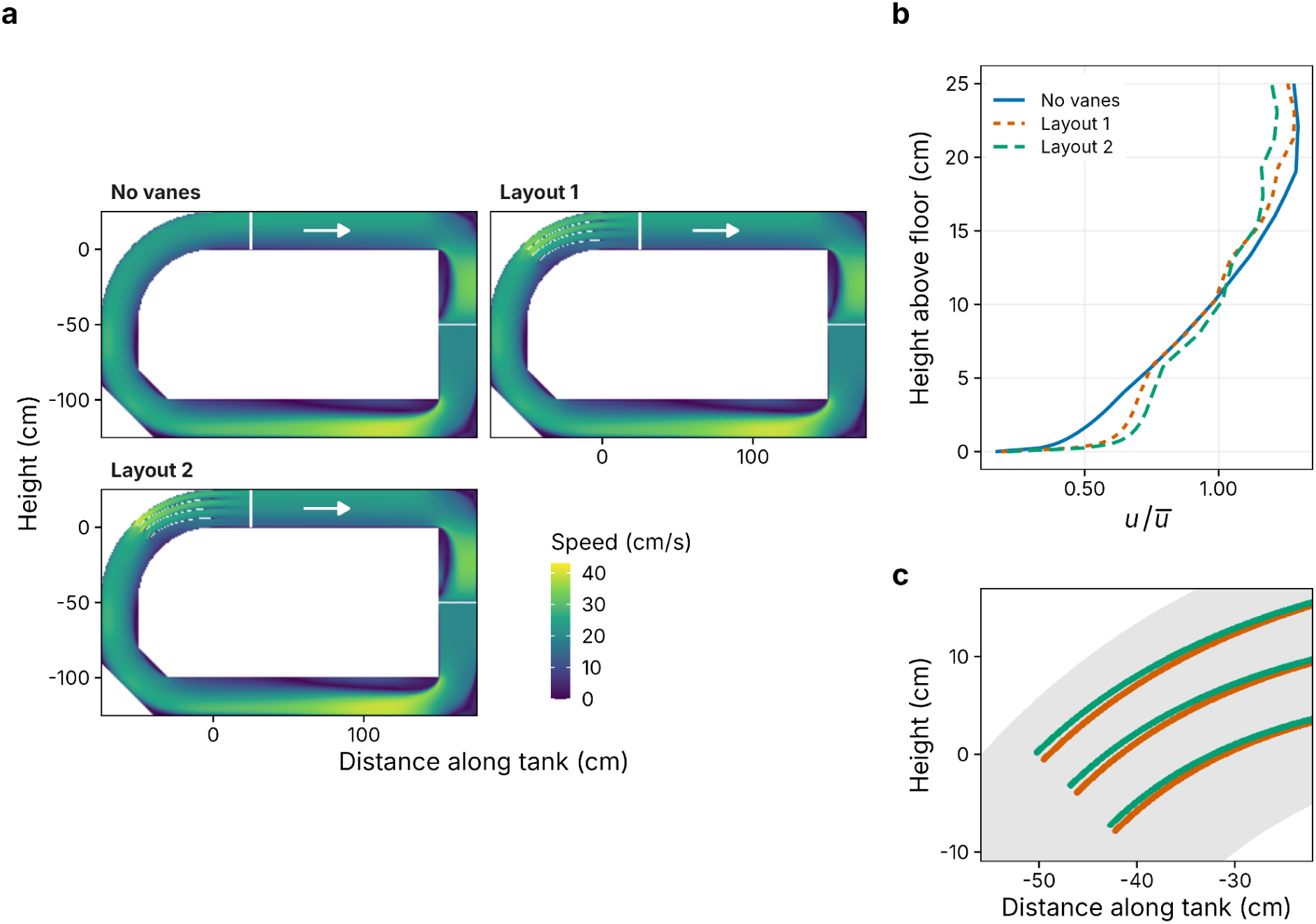
Effect of vanes on flow in the working section, from 2D CFD. (a) Flow speed with no vanes and with two vane layouts (1 and 2) in the corner upstream of the working section, in the loop shape we built (a smooth curve into the working section and an angled bottom corner). The vanes appear as thin white curves. The color scale and arrow are as in Fig. 2. The white vertical line, 25 cm into the working section, marks the transect plotted in b. (b) Speed along the transect (u/ū) for each case. (c) Close-up of the upstream ends of the vanes in layouts 1 and 2 (colors as in b); gray shows the water. The vanes in layout 2 start about 1 cm closer to the outer wall, and both layouts end at the same heights where they meet the working section. All models are steady SST simulations with an inlet speed of 20 cm/s.

We built the tank with three vanes, because in the models they raised the slow flow near the floor of the working section.

### 3.2 Speed calibration and turbulence

To find the speed range of each tank, we used PIV to measure the mean flow speed in the working section across motor settings (Fig. 4a). In the large tank, speed rose from about 4.4 cm/s to about 50 cm/s, close to a straight line (R² = 0.999). In the mini tank, motor speeds of 20 and 40 RPM barely moved the water (less than 0.1 cm/s). From 60 to 400 RPM, speed rose from about 0.6 to 6.6 cm/s, again close to a straight line (R² = 0.996). The mean speed changed very little from frame to frame in the large tank (standard deviation at most 0.12 cm/s), and by up to about 0.35 cm/s in the mini tank.

**Fig. 4.**
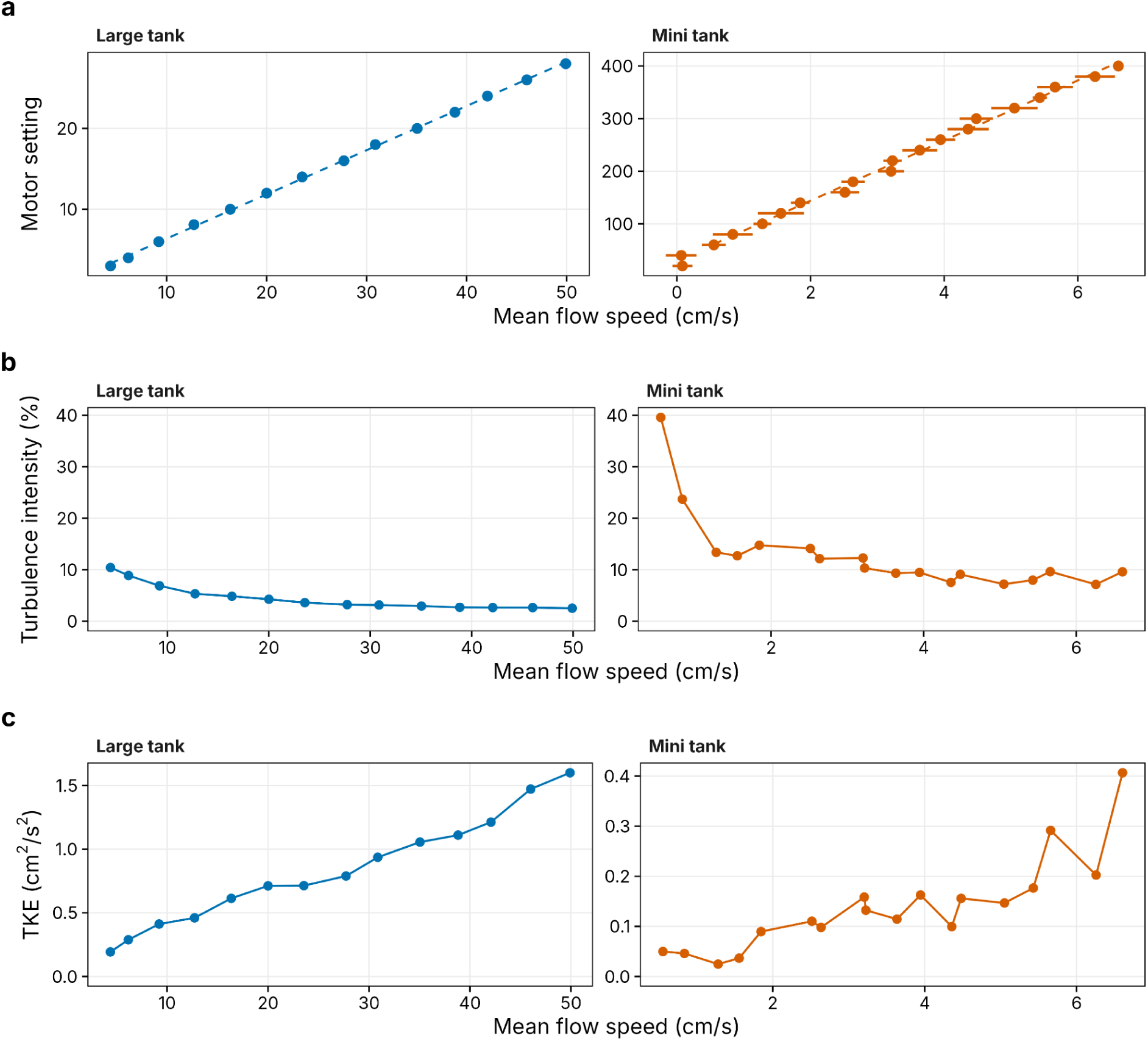
Speed calibration and turbulence in the two tanks, from PIV. (a) Motor setting against the mean flow speed in the working section, for the large tank (left; arbitrary units) and the mini tank (right; RPM). Points are means across frames and bars are ±s.d. across frames; in the large tank the bars are smaller than the symbols. Dashed lines are least-squares fits; in the mini tank, settings 20 and 40 RPM, where the water barely moved, are left out of the fit. (b) 2D turbulence intensity in the vertical profile. (c) 2D turbulent kinetic energy (TKE) as a median across the vertical light sheet. In (b) and (c), each point is one motor setting, plotted against its mean flow speed.

Turbulence intensity fell as flow speed rose in both tanks (Fig. 4b). In the large tank, it fell from about 10% at the lowest speed to below 4% at speeds above about 23 cm/s, and was about 2.5% at the highest speeds. In the mini tank, it was 40% at the lowest speed (about 0.6 cm/s) and 24% at about 0.8 cm/s, and stayed between about 7% and 15% at speeds from about 1.3 to 6.6 cm/s. Turbulent kinetic energy, which is not divided by the flow speed, rose with speed in both tanks (Fig. 4c), from about 0.2 to 1.6 cm²/s² in the large tank and from about 0.02 to 0.4 cm²/s² in the mini tank.

### 3.3 Flow quality in the working section

To test how even the flow in the large tank’s working section was, we measured speed profiles with PIV and compared them with the 3D CFD model.

Flow conditioners made the vertical speed profile in the large tank much more even (Fig. 5). We compared the three setups at three motor settings, with mean speeds of about 5, 18 and 38 cm/s (averaged across the three setups at each setting). With no vanes or straighteners, speed rose steadily with height, from 0.60ū on average at 3 cm above the floor (0.55–0.69ū) to 1.21–1.41ū at 18 cm. Straighteners alone removed most of this slope and kept speed within 10–17% of the mean. With both vanes and straighteners, speed stayed within about ±10% of the mean between 3 and 18 cm above the floor. The largest difference between the setups was near the floor: at 3 cm, speed was 0.60ū with no flow conditioners, 0.89ū with straighteners only and 0.99ū with both vanes and straighteners. With vanes and straighteners, speed was still 0.81–0.86ū at 1 cm above the floor; the camera view in the recordings without vanes started about 3 cm above the floor. The same pattern held at all three speeds.

**Fig. 5.**
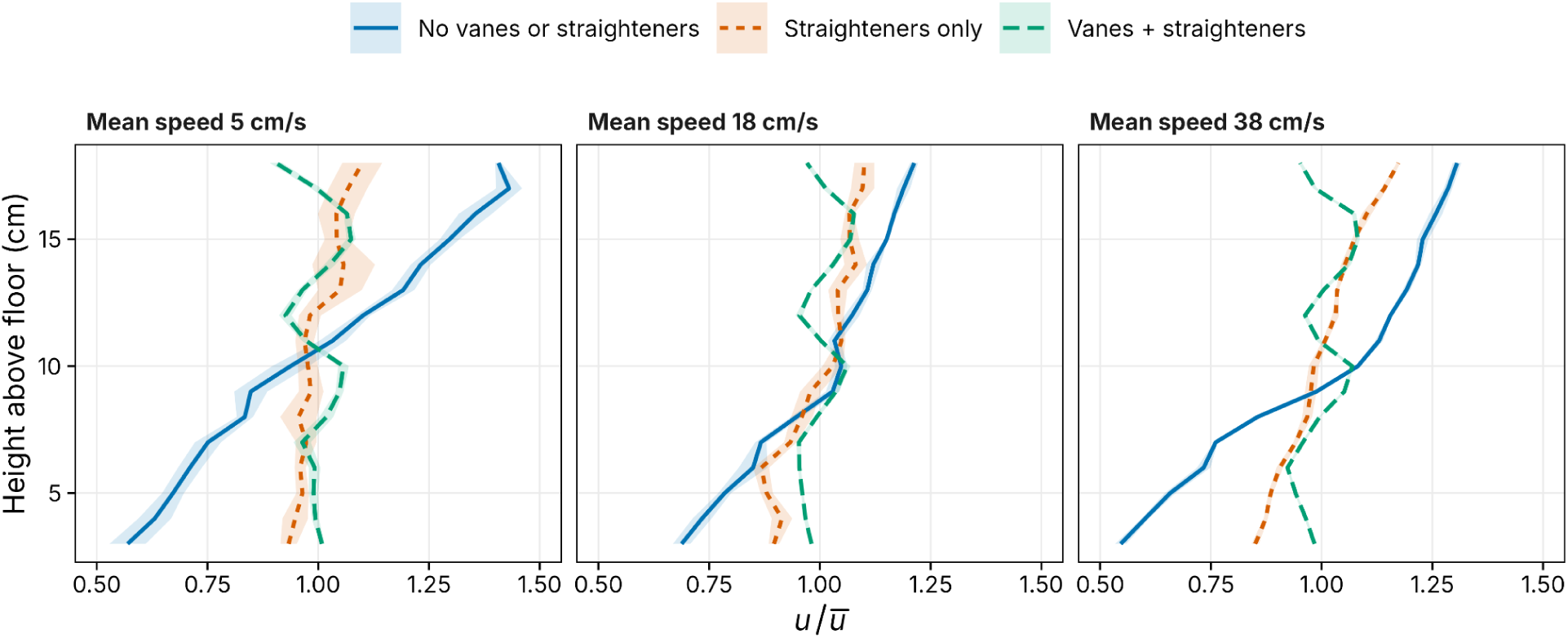
Effect of flow conditioners on the vertical speed profile in the large tank, from PIV. Profiles with no vanes or straighteners, with straighteners only, and with vanes and straighteners, at mean speeds of about 5, 18 and 38 cm/s (averaged across the three setups at each motor setting). Speed (u) is divided by the mean of each profile (ū). Lines are means across frames of the median speed in each 1 cm height bin, and shading shows ±s.d. across frames.

Over the full depth, the 3D CFD model and the PIV showed the same general pattern, but the effect of the vanes was much more pronounced in the PIV data (Fig. 6a). Both gave about 0.7–0.8ū at 1 cm above the floor and about 1.15ū near the surface. Between these, CFD predicted a steady rise in speed with height, whereas the PIV profile stayed flatter (0.93–1.07ū) from 2 to 19 cm and rose only in the top 4 cm. The PIV profile had slow and fast regions at the heights of the vanes, which were not present in the CFD even though the model included vanes. The two profiles differed by 9% on average (root-mean-square) and by at most 18%. In 2D CFD of the final layout, the k–ε turbulence model also matched the PIV height profile better (9.8% on average and at most 20.3%) than the SST (13.0% and 24.6%) and v2-f (16.8% and 35.5%) models.

**Fig. 6.**
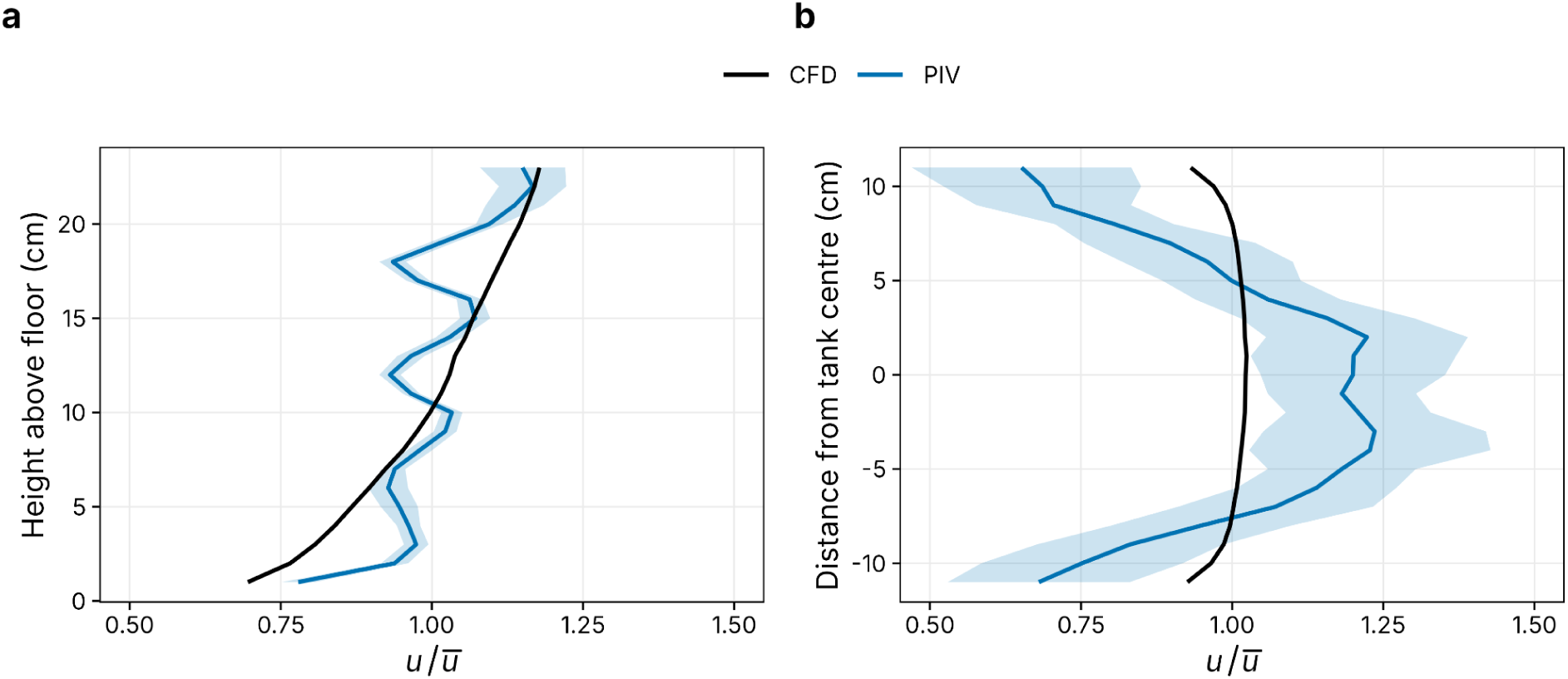
Comparison of PIV and 3D CFD in the working section of the large tank. (a) Speed through the height at mid-width (vertical light sheet). (b) Speed across the width at mid-depth (horizontal light sheet, about 12.5 cm above the floor). Speeds are u/ū. PIV (blue): the median speed in each 1 cm bin at each motor setting, divided by the profile mean, then averaged across motor settings (line, mean; shading, ±s.d. across motor settings). CFD (black): steady k–ε model of the whole tank, averaged over 20–120 cm of the working section in model coordinates (see 2.4).

In the horizontal light sheet at mid-depth, the PIV showed that the flow in the large tank was not even across the width (Fig. 6b). Averaged over motor settings, it was fastest in a central band about 13 cm wide, peaking at about 1.2ū, and slowest near the side walls, at about 0.65ū, 11 cm from the center. The shape of this profile changed between motor settings: the peak ranged from about 1.2ū to 1.7ū, and at the highest speed (about 44 cm/s), flow near both walls was within 7% of the mean. The CFD model did not predict this uneven flow and showed nearly even flow across the width (0.93–1.02ū). Across the width, the CFD and PIV profiles differed by 18% on average and by up to 28%.

## Discussion

We designed a compact recirculating flow tank for small to medium-sized fishes and a mini flow tank for fishes around the size of zebrafish. Our goal was to have a working section large enough for up to a 30 cm long fish in the large tank and for a 3 cm long fish in the mini tank. Flow speeds should increase uniformly with motor speed and should span a range in which many fish swim steadily. The flow profile should be as uniform as possible, especially avoiding slow flow regions near the bottom or sides of the working section. We largely achieved these goals in both tanks.

Starting from Vogel and LaBarbera’s design (1978), we used CFD to choose the corner and vane layout, built both tanks and measured their flow with PIV. With vanes and straighteners in place, the large tank produced speeds of about 4.4–50 cm/s, with turbulence intensity below 4% at speeds above about 23 cm/s. Its speed stayed within about ±10% of the mean between 3 and 18 cm above the floor. For a 15 cm long fish, these speeds correspond to about 0.3–3 body lengths per second (BL/s), which covers the range of steady swimming speeds for many fish species (Videler, 1993). The mini tank produced speeds of about 0.6–6.6 cm/s, or about 0.4–4 BL/s for a 1.5 cm long zebrafish.

CFD was useful for choosing between layouts, but it did not remove the need to measure the flow in the tanks after they were built. The original Vogel and LaBarbera layout, with all four corners cut at 45°, performed worst, and all of the layouts with a smooth curve into the working section performed better (Fig. 2). These 45° corners resemble the flat plates that Vogel and LaBarbera (1978) suggested for easing the corners of such tanks. Our models suggest that the smooth curve is the most important design feature, and that cutting the bottom corner of the front section at 45° gives a slight additional improvement, mainly by reducing the fast flow along the outer wall before the curve (Fig. 2c). Pullinger and Sargison (2007) likewise used CFD, checked against measurements in a scale model, to improve the flow in a larger circulating water channel. They found that changing the angle of the vanes made little difference, that a honeycomb with higher resistance made the flow more even but increased the pressure loss, and that extending the trailing edges of the vanes gave the largest improvement.

We aimed to avoid any slow flow regions, because fish naturally find those sections in flow tanks so that they can swim with less effort (Liao, 2007). The vanes, flow straighteners, and the 45° bottom corner of the front section largely prevented a slow flow region at the bottom of the tank and made the flow relatively uniform over the vertical cross section (Fig. 5). In experiments with fish, we have since found that they do not tend to move toward the bottom of the tank. The design, however, did lead to substantial variation in flow speed across the horizontal cross-section, with slower flow close to the side walls. This profile was most pronounced at the upstream end of the working section, and is therefore likely due to the geometry of the front section. It could be that the slots that support the vanes cause some recirculation along the outer walls, slowing the flow there. Future iterations may include two vertical vanes near the entry to the working section that would accelerate flow close to the walls.

The 3D CFD model missed several features of the flow measured with PIV. It predicted a steady rise in speed with height through the working section, whereas the PIV profile was nearly flat over most of the depth, with some jets that corresponded to the locations of the vanes (Fig. 6a). The CFD model left out the flow straighteners. The CFD model also replaced the propeller with a uniform inlet, so it cannot show uneven flow leaving the propeller.

The 3D CFD model did not show the narrow slow bands near the heights of the vanes either (Fig. 6a). Extending the trailing edges of our vanes, as Pullinger and Sargison (2007) did, may make the flow more even. The 2D vane models predicted that vanes raise the slow flow near the floor of the working section (Fig. 3), and the PIV agreed: at 3 cm above the floor, adding vanes to the straighteners raised the speed from 0.89ū to 0.99ū, and the profile with vanes and straighteners stayed within about ±10% of the mean, compared with up to 17% with straighteners only (Fig. 5). The CFD models had no straighteners, so they could not predict how much the straighteners alone would even out the flow. CFD is therefore most useful for comparing layouts and finding problem areas, and less useful for predicting the exact flow in a finished tank.

In the mini tank, turbulence intensity was higher than in the large tank (Fig. 4b). The mini tank may develop some turbulence due to the construction of the curved section from individual pieces rather than a smooth curve. However, since turbulence intensity is normalized to the flow velocity, this difference is due to the lower mean flow velocity rather than higher turbulence, especially since the turbulent kinetic energy (Fig. 4c) is lower in the mini tank.

Like Vogel and LaBarbera’s design (1978), our large tank is a closed loop of roughly constant cross-section, driven by a propeller, with flow straighteners and no settling chamber or contraction. Their larger tank reached 100 cm/s in a channel of 900 cm² with a 0.5 hp motor (Vogel and LaBarbera, 1978), and our large tank reached 50 cm/s. The top speed of the large tank is not limited by motor power but by water sloshing over the top. In a future design, we suggest making the side walls of the front and working sections higher, or adding a cover to both sections, to avoid this problem. Compared with their rules of thumb (Vogel and LaBarbera, 1978), our large tank has a working section about 4.6 times as long as it is wide (115 cm long and 25 cm wide), slightly shorter than the 5–10 times they suggest, and water about as deep as the working section is wide (about 23 cm in a 25 cm wide section). Their rule for motor power, (cross-section in cm² × top speed in cm/s) ÷ 200,000 hp, gives about 0.16 hp for our 625 cm² cross-section and 50 cm/s, much less than our 3.7 kW (5 hp) motor. We used a higher power motor because it was available from a previous project, and because we plan at some point to add a cover to the working section, which would allow us to go up to much higher speeds. OpenFlume, a benchtop flume with a honeycomb and contraction, reaches 4–53 cm/s with turbulence intensity of 1.7–4.1% in a 5 × 5 cm working section (Lewis et al., 2024). Our large tank covered a similar speed range in a much larger working section and without a contraction. Its turbulence intensity at higher speeds, below 4%, was in the same range. Like OpenFlume (Lewis et al., 2024), we calculated turbulence intensity from two velocity components, so the two values can be compared more directly. Because flumes used in biology differ in the flow they produce (Jonsson et al., 2006), we think every new tank should be measured and the results reported, as we have done here.

Our results suggest several practical steps for anyone building a similar flow tank. Use as smooth a curve as possible leading into the working section. In the large flow tank, we used a smooth curve, formed from acrylic in an oven. In the mini flow tank, we used 5 bends of 18° each, connected with straight segments. Although the two tanks are very different sizes, both of these structures seemed to give similarly smooth flow. Use flow straighteners and vanes together. In our tank, straighteners removed most of the vertical speed gradient, and adding vanes kept the speed within about ±10% of the mean rather than up to 17% (Fig. 5). Calibrate the speed with PIV, or another flow measurement, at the position where the animals will be. This design avoids the need for a watertight rotary bearing for the motor shaft, but that does require suspending a heavy motor above the tank. We designed a separate frame to support the motor, minimizing the vibrations that are transmitted from the motor to the tank, and also secured the motor to the wall. Together with the Fusion models and drawings (supplemental materials stored on LabArchives; doi to be issued upon publication), we hope these steps give others some of the guidance that has been missing for building flow tanks.

## Data availability

The Fusion 360 models, 2D drawings for assembly and propeller designs are available as supplemental materials stored on LabArchives (doi to be issued upon publication).

## Supporting information

Design files for both tanks: 3D models (STEP, Fusion 360), drawings (PDF), laser-cutting files (DXF) and 3D-printable parts (STL). See README.

