## Supplementary material for "Compact recirculating flow tanks for biological experiments": Design files for both tanks: 3D models (STEP, Fusion 360), drawings (PDF), laser-cutting files (DXF) and 3D-printable parts (STL). See README.: Back section drawing.pdf

| PARTS LIST | | | |
| --- | --- | --- | --- |
| ITEM | QTY | PART NUMBER | MATERIAL |
| 1 | 1 | BACK SECTION UPPER FLANGE | ACRYLIC, CLEAR |
| 2 | 1 | BACK SECTION LOWER FLANGE | ACRYLIC, CLEAR |
| 5 | 1 | BACK SECTION BOX_F932DD90-4BE1-4E4D-89EF-E77E9417D8E8 | ACRYLIC, CLEAR |

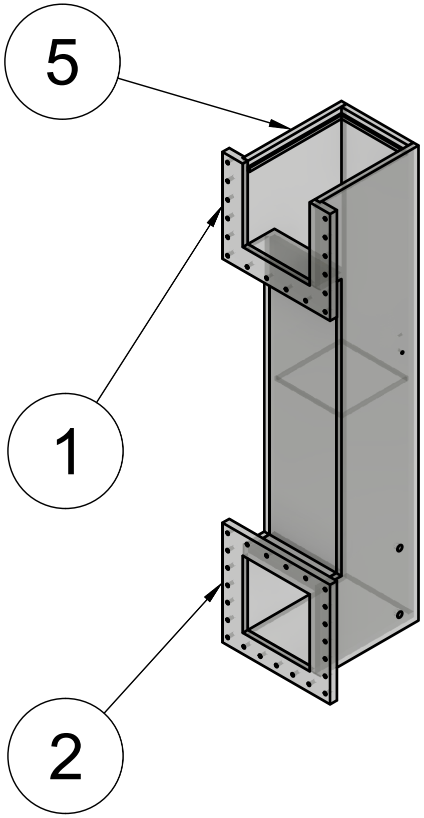


### Back section

----

Scale: 1:20

Sheet: 1/16

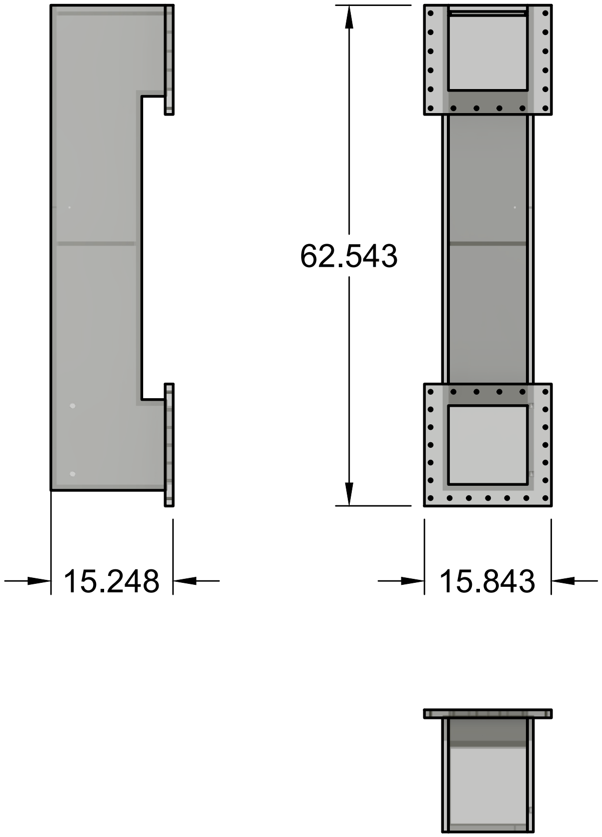


### Back section

----

Scale: 1/2" = 1'-0"

Sheet: 2/16

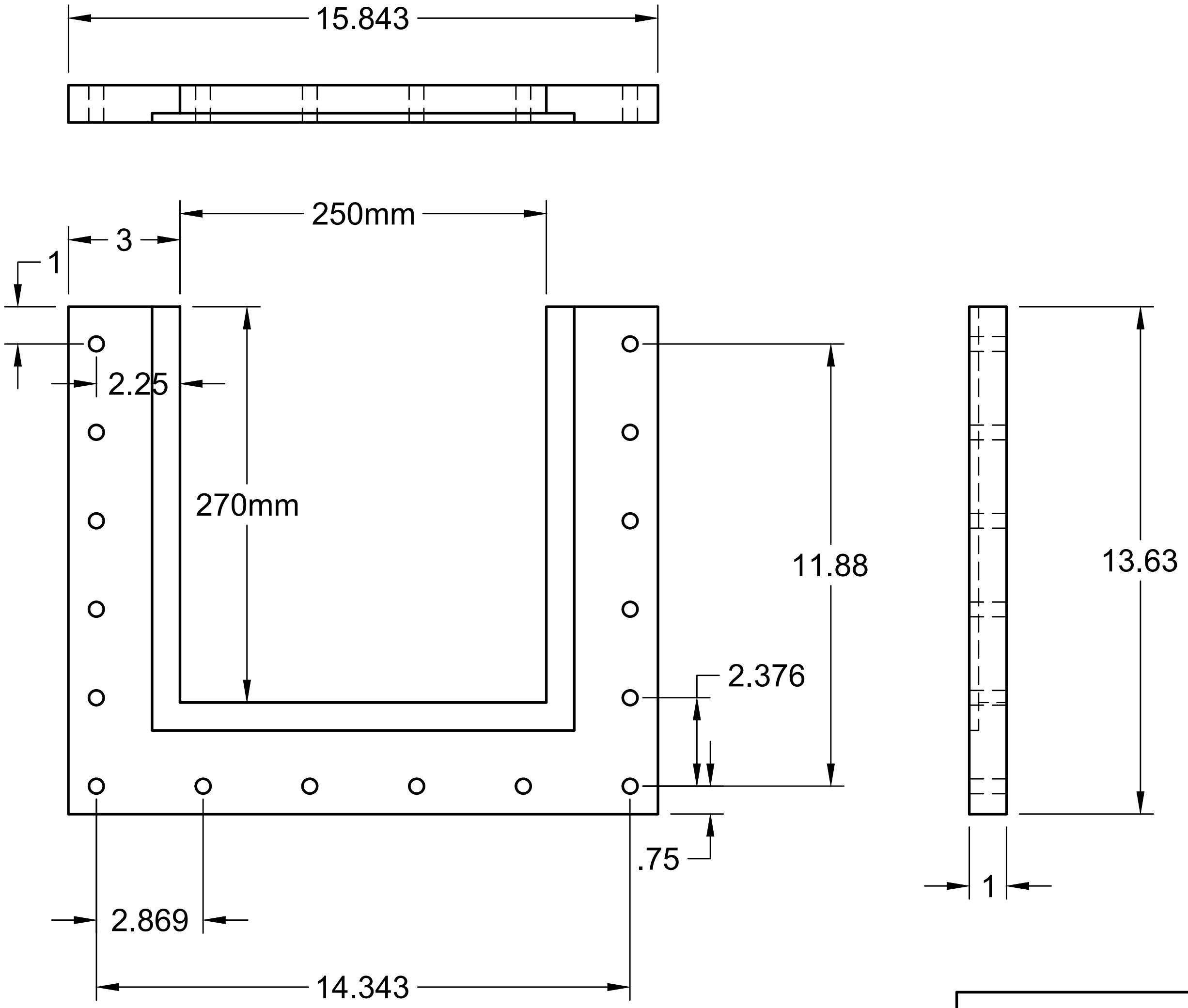


### Back section upper flange

----

Scale: 1" = 1'-0" Sheet: 3/16

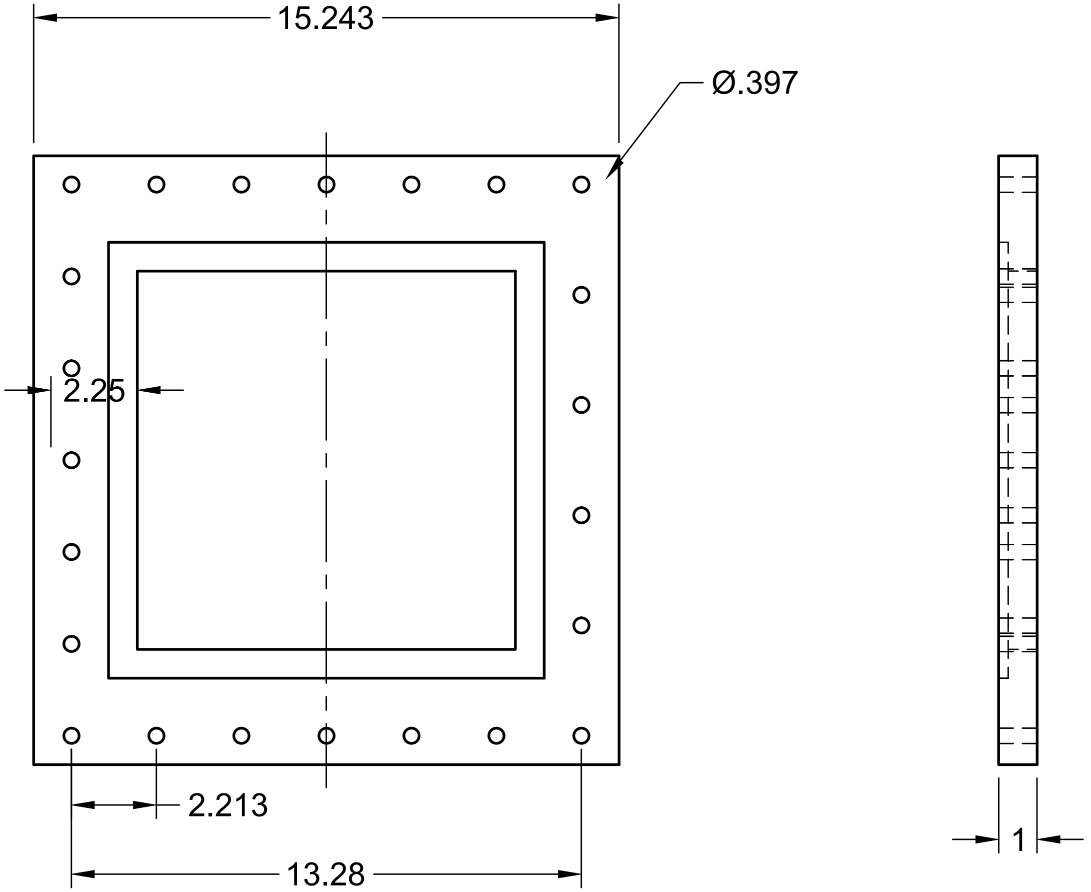


### Back section lower flange

----

Scale: 1:20

Sheet: 4/16

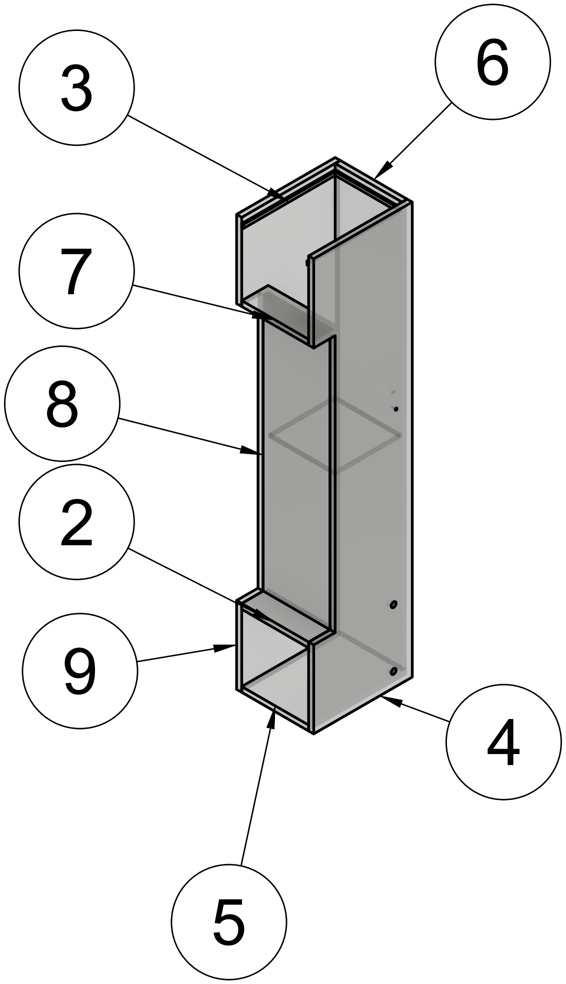


| PARTS LIST | | | |
| --- | --- | --- | --- |
| ITEM | QTY | PART NUMBER | MATERIAL |
| 1 | 1 | BACK SECTION PROPELLER RIM_CBF2722E-862E-45C5-BA77-7EAF0FAB2F7A | ACRYLIC, CLEAR |
| 2 | 1 | BACK SECTION INNER BOTTOM_C7DAF602-0FF2-474C-924E-D705198AA593 | ACRYLIC, CLEAR |
| 3 | 1 | BACK SECTION UPPER RIM_58FDB4E9-F87B-4136-BA2B-AA9813282ED8 | ACRYLIC, CLEAR |
| 4 | 1 | BACK SECTION RIGHT_D4DB9FE3-B3F3-4A4E-8E77-AB6FCC174E53 | ACRYLIC, CLEAR |
| 5 | 1 | BACK SECTION BOTTOM_18BE86F4-2EC0-4906-AC92-A216C9024BED | ACRYLIC, CLEAR |
| 6 | 1 | BACK SECTION OUTER_356AB68D-B81D-450C-A01F-9979707F995B | ACRYLIC, CLEAR |
| 7 | 1 | BACK SECTION INNER TOP_1357EA03-1346-427A-AE1C-02E5E76F03A3 | ACRYLIC, CLEAR |
| 8 | 1 | BACK SECTION INNER_3C24F9BD-E96D-49F0-AF37-4CA52BE9F12A | ACRYLIC, CLEAR |

Back section box

----

Scale: 1:20

Sheet: 5/16

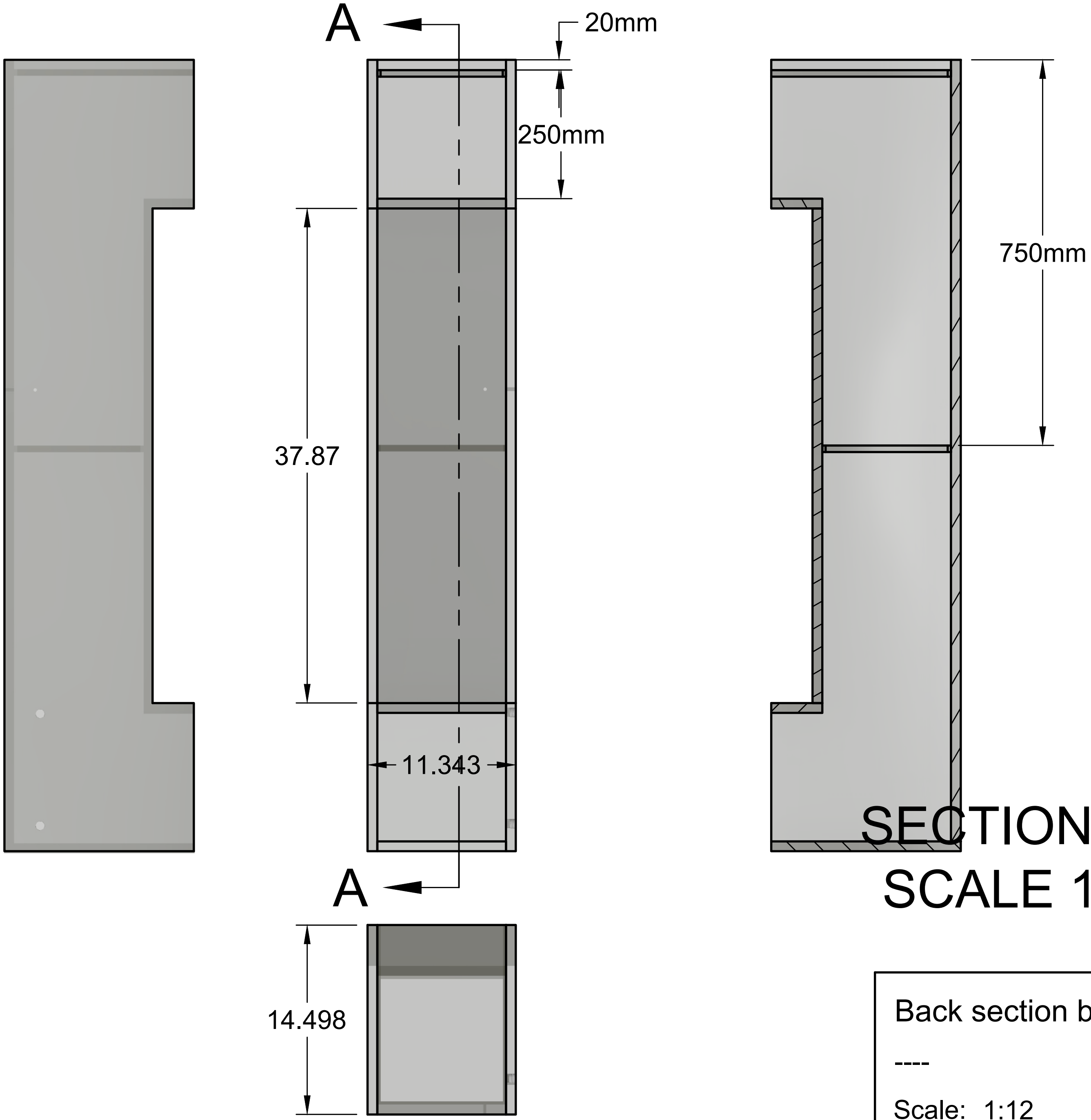


SECTION A-A
SCALE 1:12

Back section box

----

Scale: 1:12 Sheet: 6/16

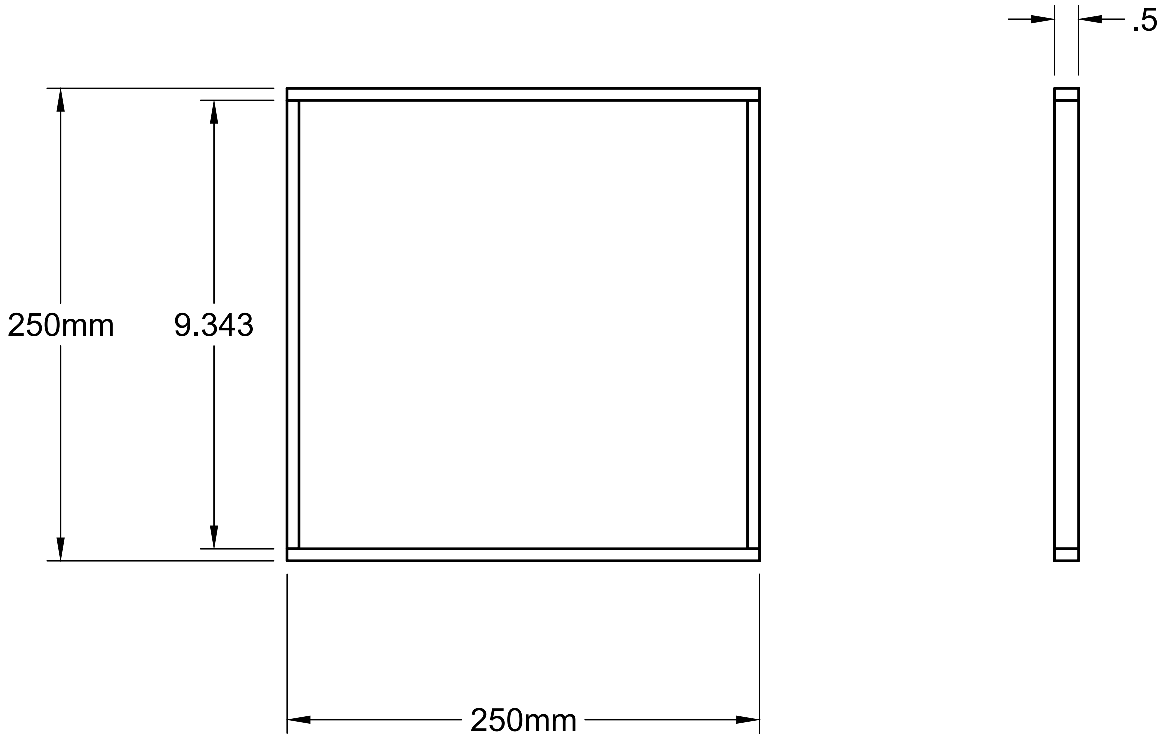


### Back section propeller rim

----

Scale: 1:4

Sheet: 7/16

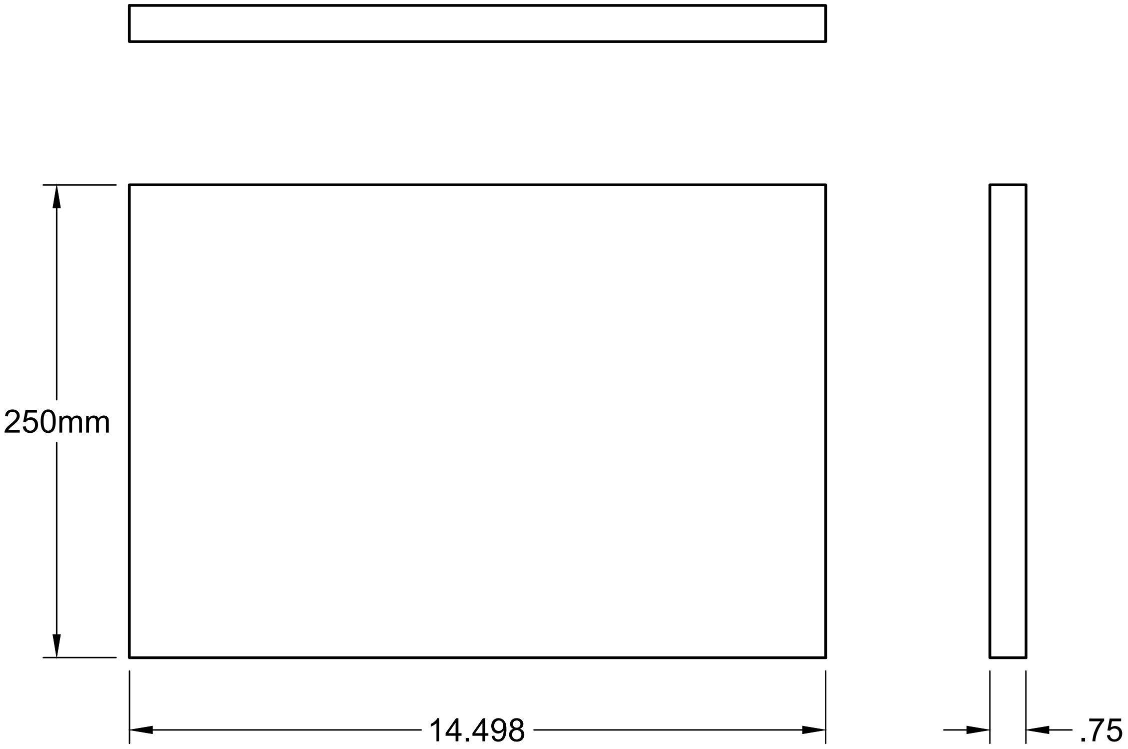


### Back section bottom

----

Scale: 1:4

Sheet: 8/16

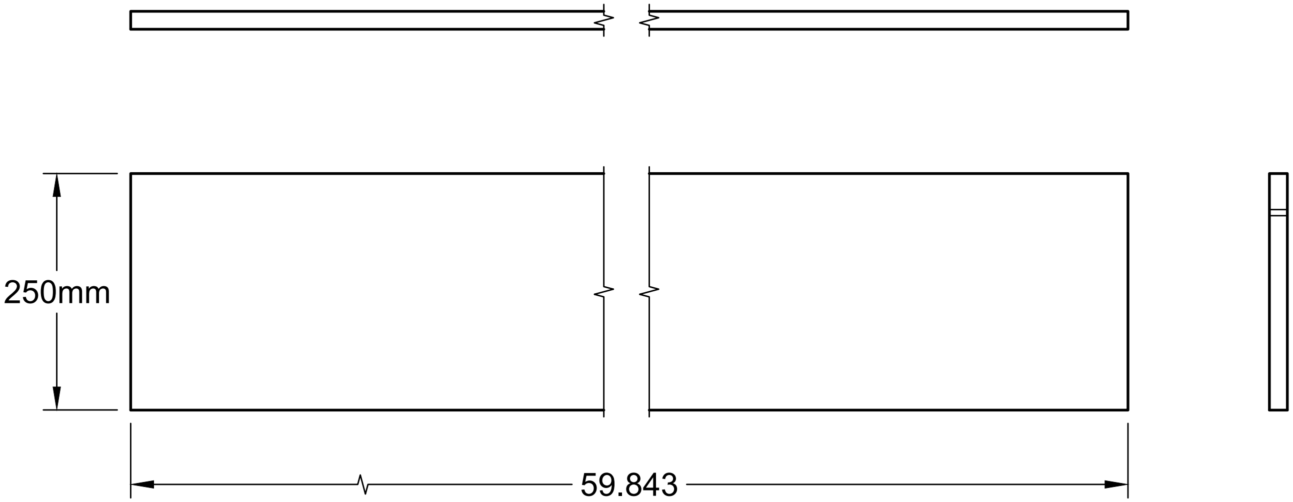


### Back section outer

----

Scale: 1:8

Sheet: 9/16

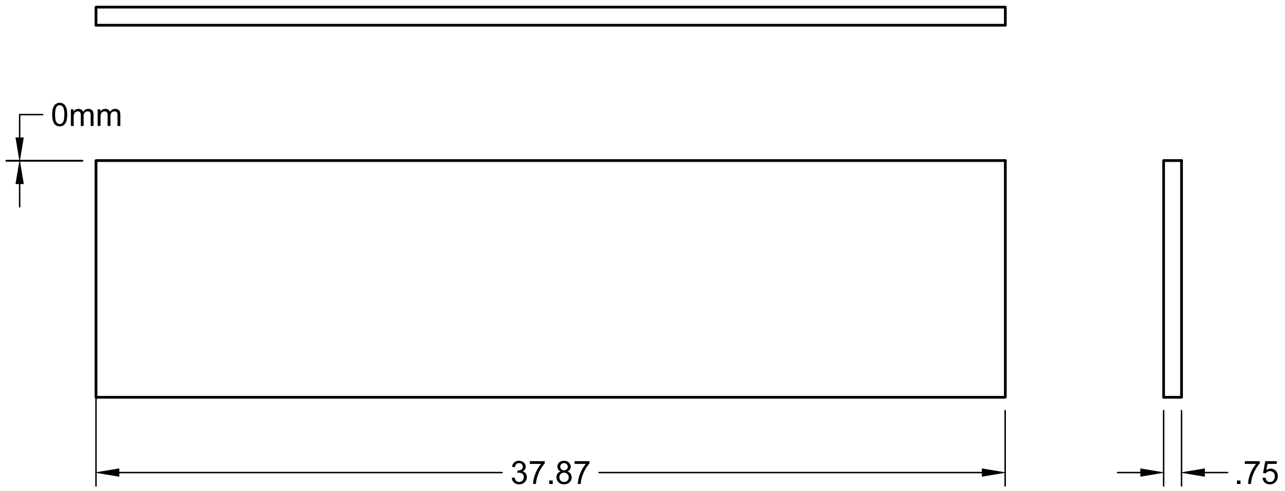


### Back section inner

----

Scale: 1:8

Sheet: 10/16

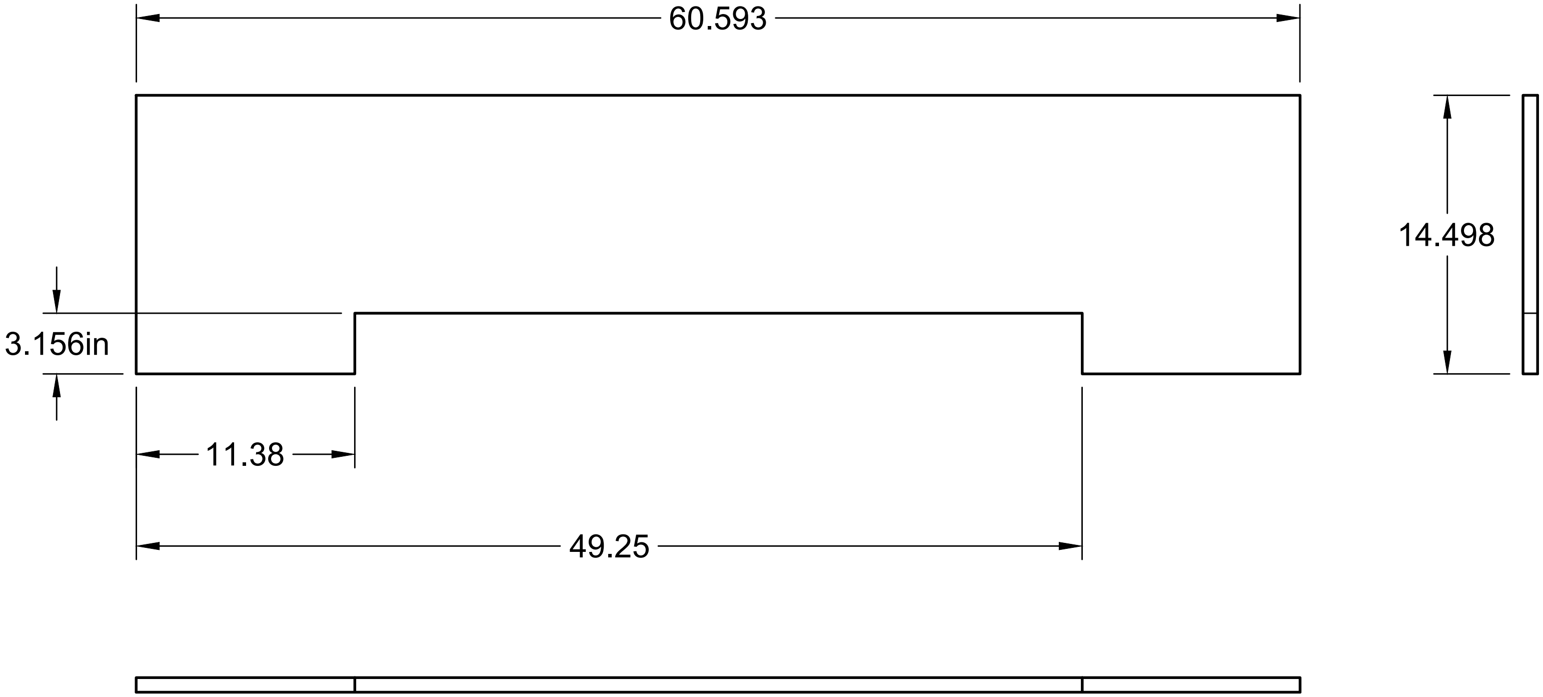


### Back section left

----

Scale: 1:10

Sheet: 11/16

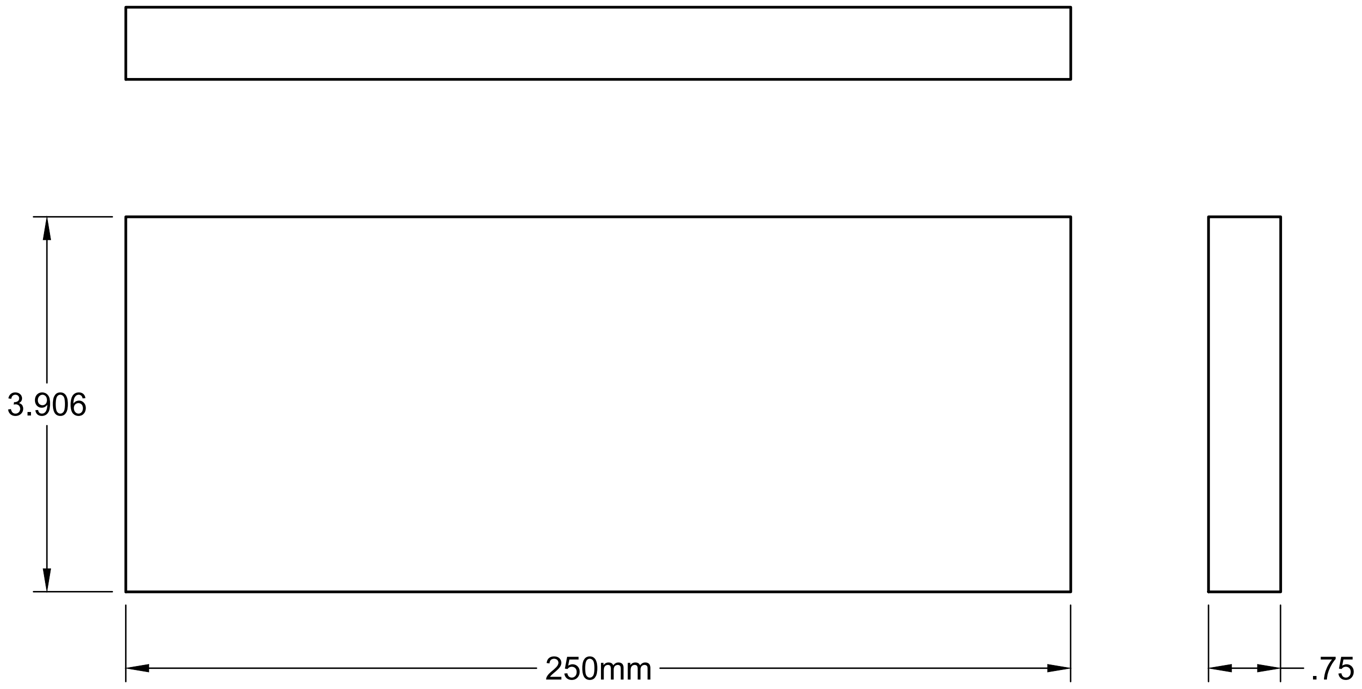


### Back section inner bottom

----

Scale: 1:2

Sheet: 12/16

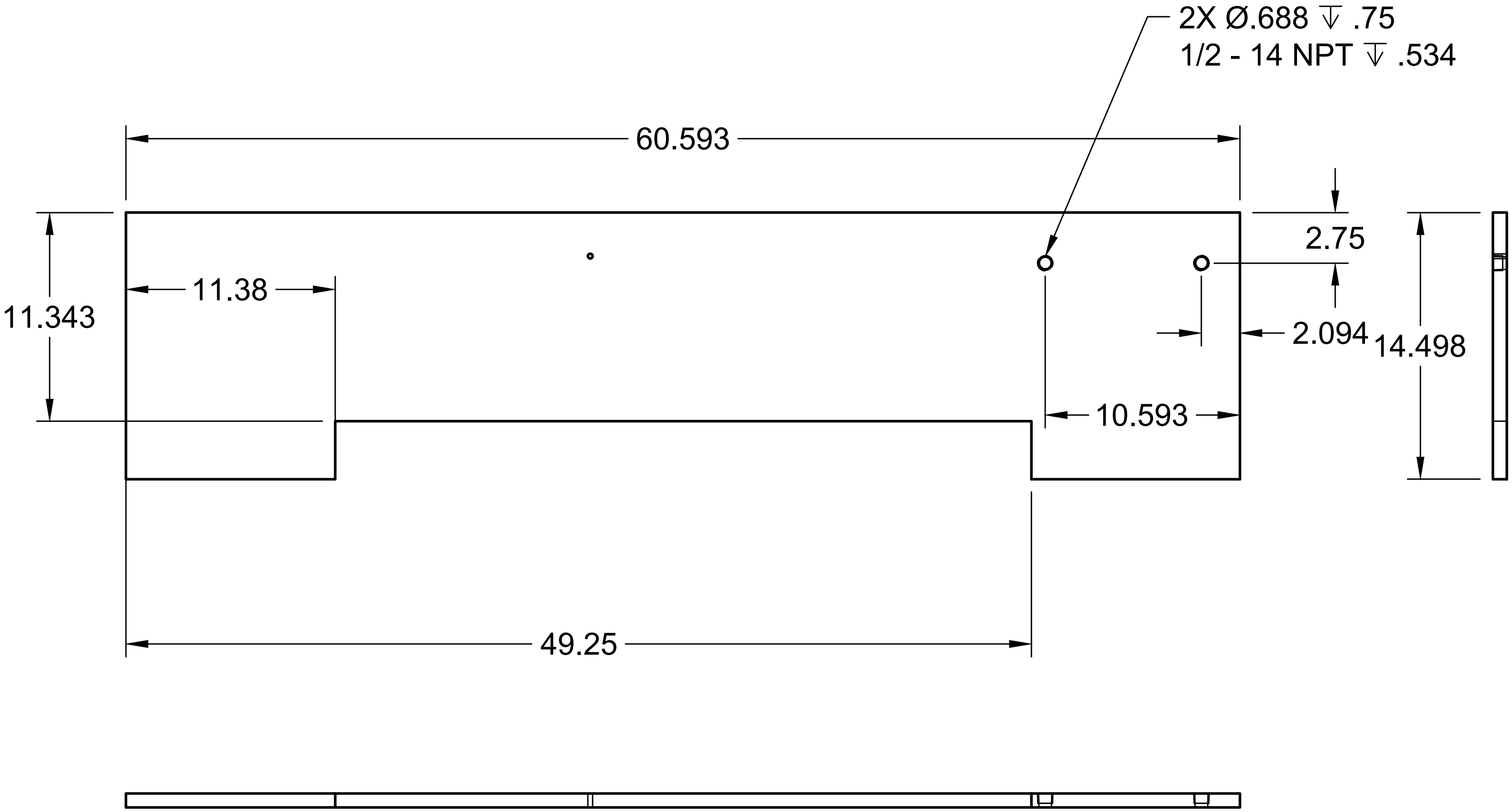


### Back section right

----

Scale: 1:10

Sheet: 13/16

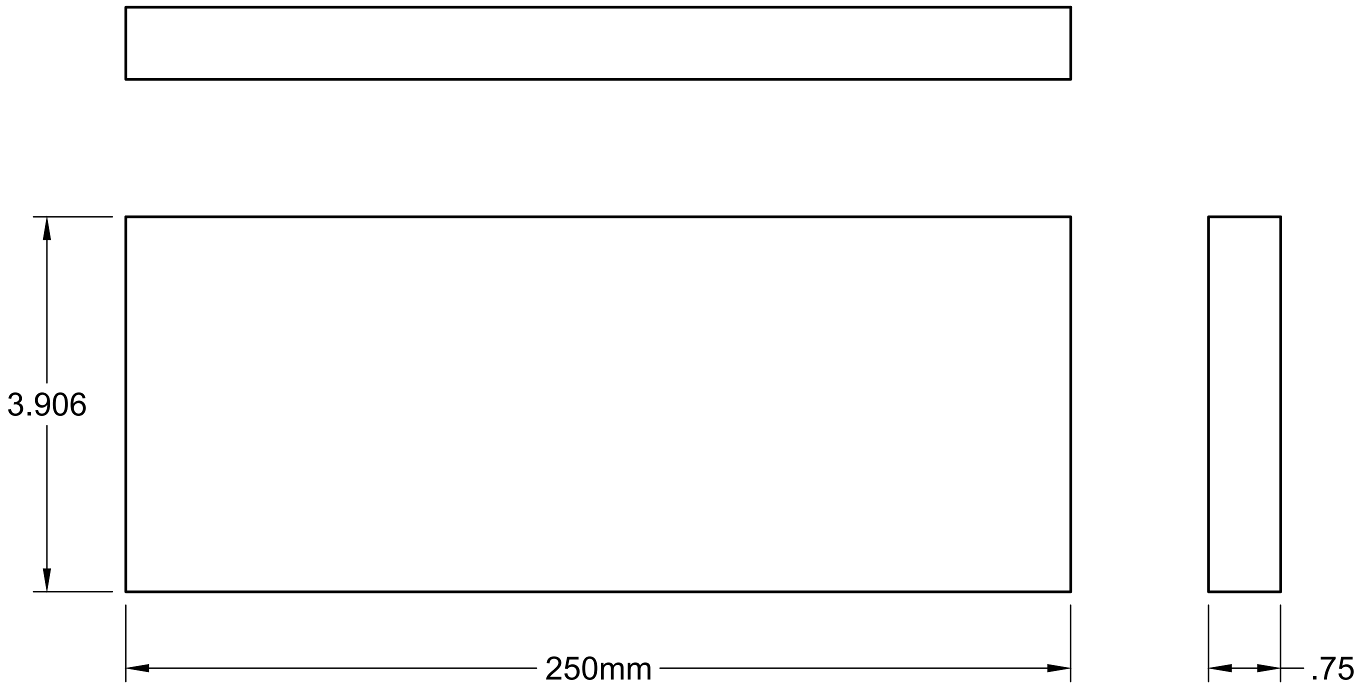


### Back section inner top

----

Scale: 1:2

Sheet: 14/16

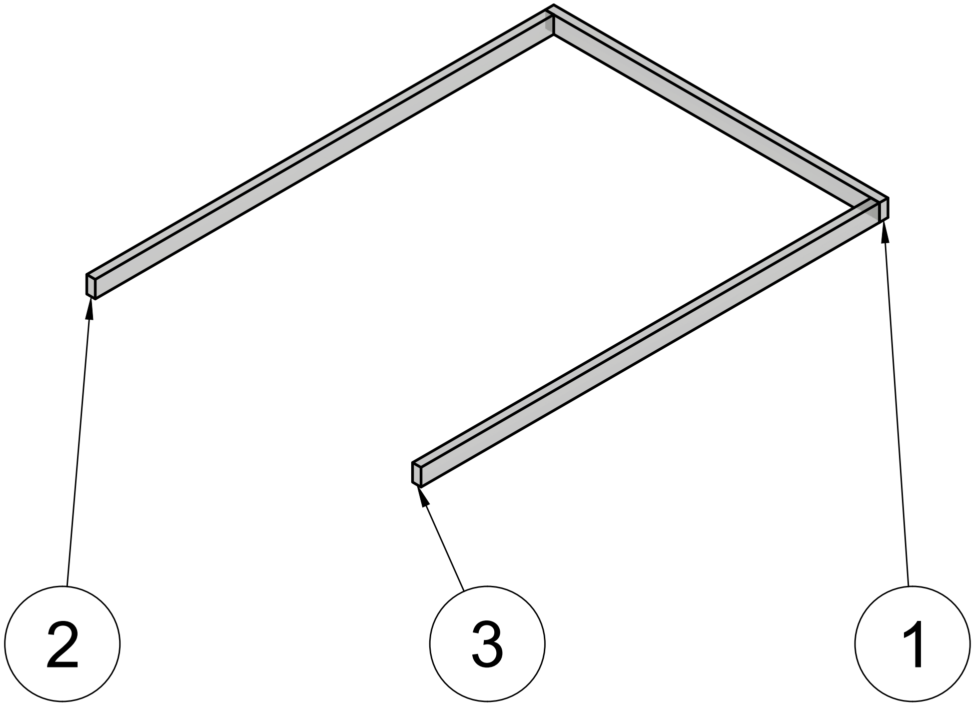


| PARTS LIST | | | |
| --- | --- | --- | --- |
| ITEM | QTY | PART NUMBER | MATERIAL |
| 1 | 1 | BACK SECTION UPPER RIM BACK_B0E75A16-9D5F-40C4-B089-5F1BD380CFB0 | ACRYLIC, CLEAR |
| 2 | 1 | BACK SECTION UPPER RIM LEFT_B5612242-3911-4E9F-8702-5DBFE4E655B2 | ACRYLIC, CLEAR |
| 3 | 1 | BACK SECTION UPPER RIM RIGHT_88A77D00-5467-4C55-BCF3-381E378AC27C | ACRYLIC, CLEAR |

Back section upper rim

----

Scale: 1:4

Sheet: 15/16

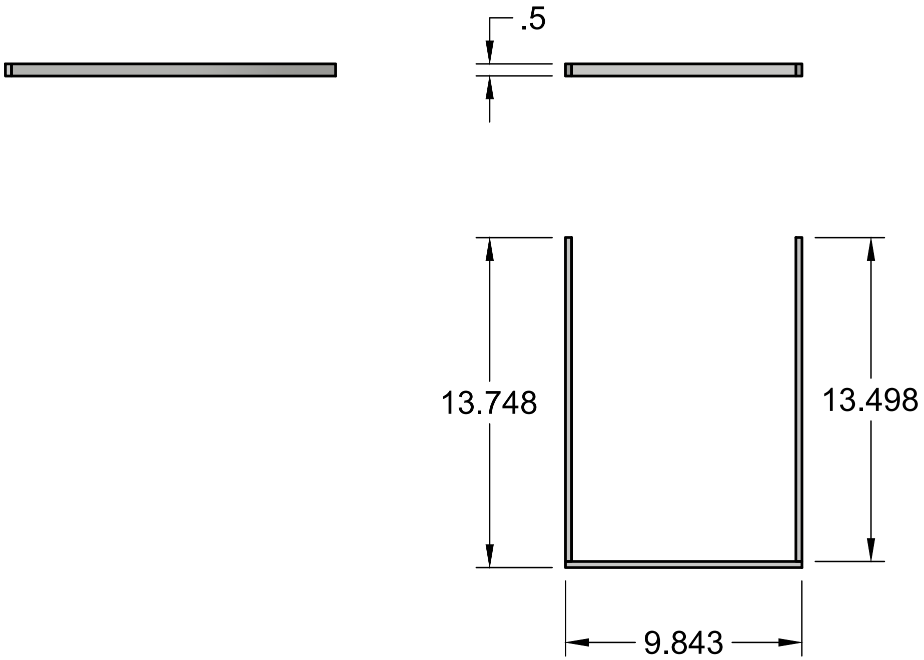


### Back section upper rim

----

Scale: 1:8

Sheet: 16/16
