## Supplementary material for "Compact recirculating flow tanks for biological experiments": Design files for both tanks: 3D models (STEP, Fusion 360), drawings (PDF), laser-cutting files (DXF) and 3D-printable parts (STL). See README.: Back section new holes.pdf

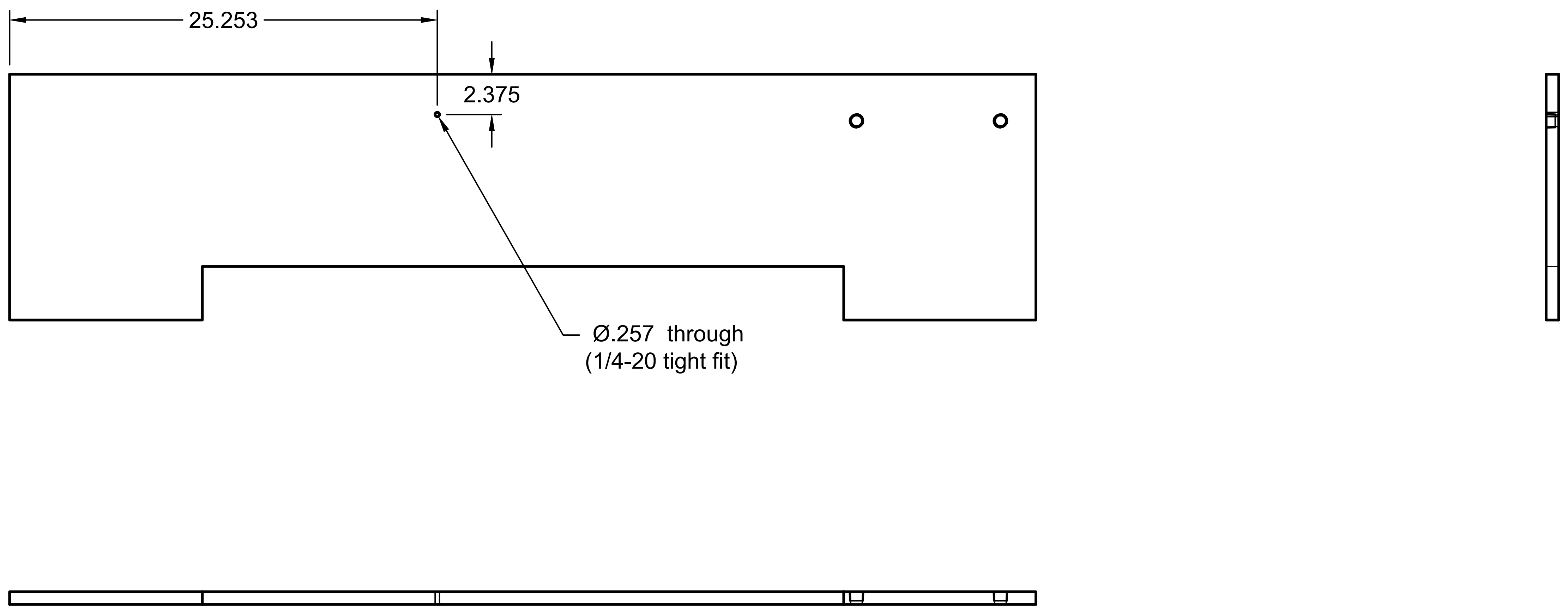


PROJECT
### Flow tank

TITLE
### Flow tank final with cuts 2<br>Back section right

| | | |
|---|---|---|
| APPROVED | | |
| CHECKED | | |
| DRAWN | Eric Tytell | 8/27/24 |

| SIZE | CODE | DWG NO | REV |
|---|---|---|---|
| B | | | |

| | | |
|---|---|---|
| SCALE 1:8 | WEIGHT | SHEET 1/2 |

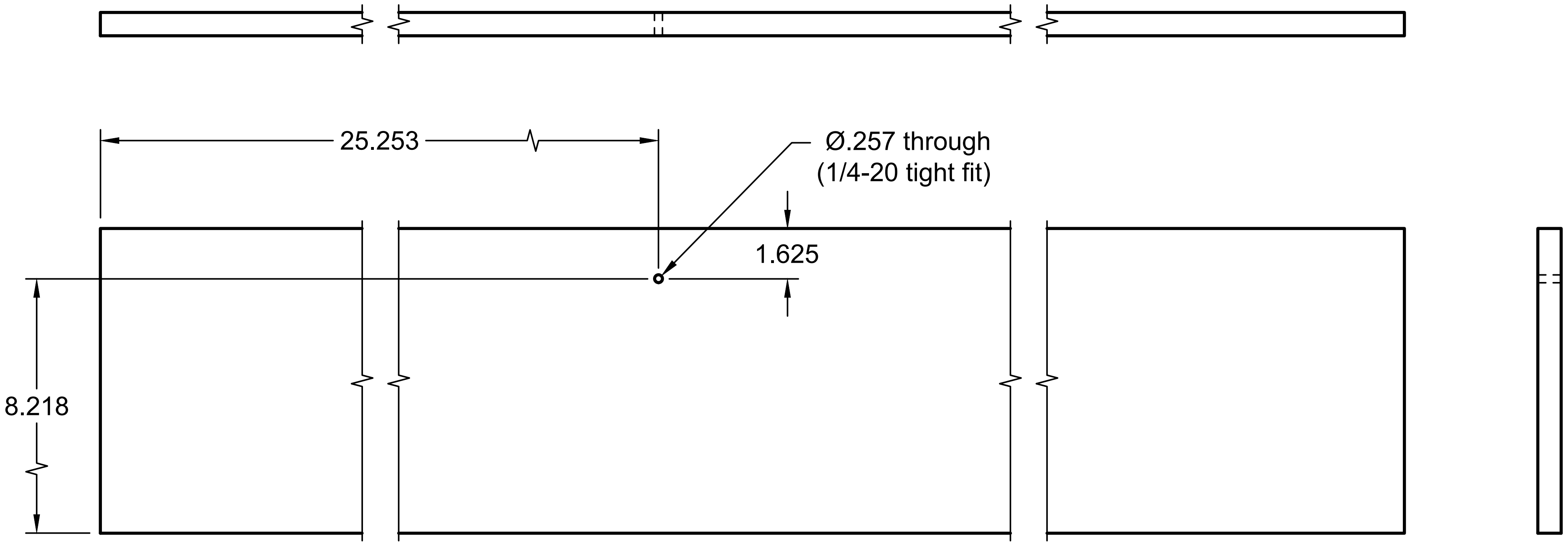


PROJECT

### Flow tank

TITLE

### Flow tank final with cuts 2<br>Back section back

| | | |
| --- | --- | --- |
| APPROVED | | |
| CHECKED | | |
| DRAWN | Eric Tytell | 8/27/24 |

| SIZE | CODE | DWG NO | REV |
| --- | --- | --- | --- |
| B | | | |

| | | |
| --- | --- | --- |
| SCALE 1:5 | WEIGHT | SHEET 2/2 |
