## Supplementary material for "Compact recirculating flow tanks for biological experiments": Design files for both tanks: 3D models (STEP, Fusion 360), drawings (PDF), laser-cutting files (DXF) and 3D-printable parts (STL). See README.: Bottom section drawing.pdf

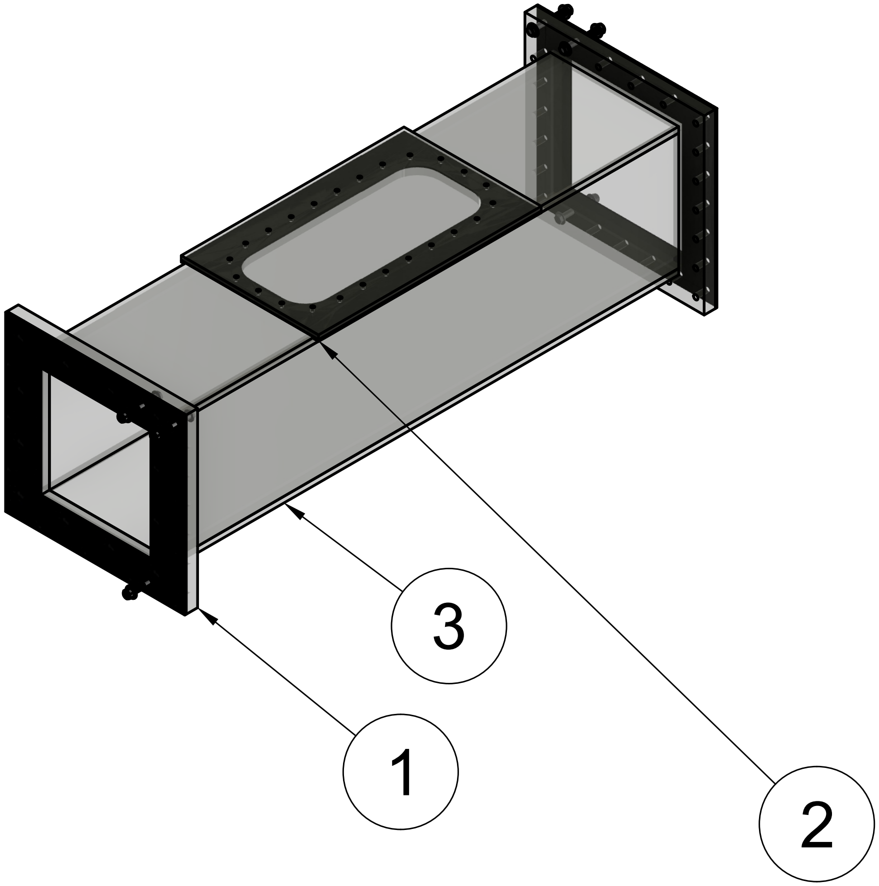


PARTS LIST

| ITEM | QTY | PART NUMBER | MATERIAL |
| --- | --- | --- | --- |
| 1 | 2 | Bottom section flange | ---- |
| 2 | 1 | Access panel_8680ec3a-7702-4b0c-9ba9-77599a7761ae | ---- |
| 3 | 1 | Bottom section box_f3da7a0b-6c78-4f14-9e20-49b0f8755de8 | Acrylic, Clear |

### Bottom section

\----

Scale: 1" = 1'-0"

Sheet: 1/15

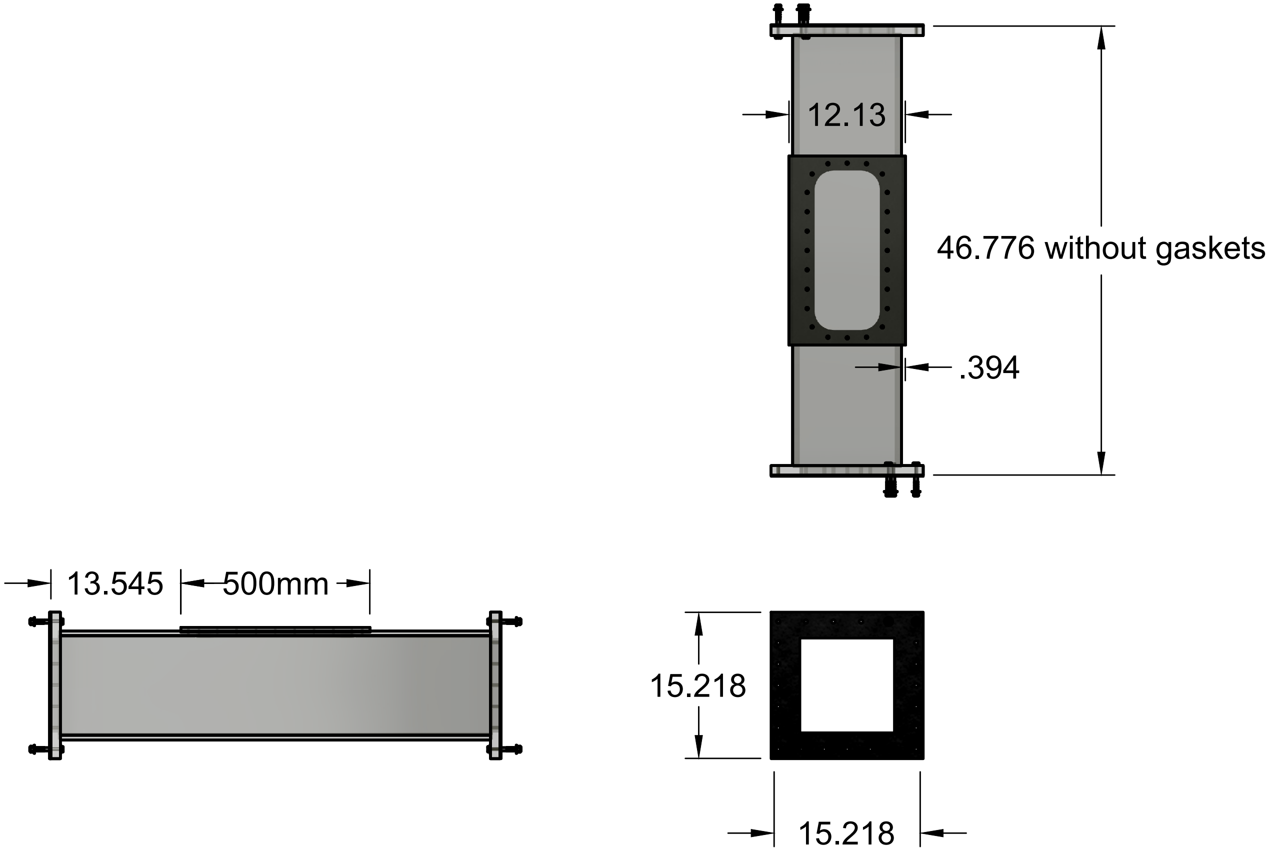


### Bottom section

----

Scale: 1:20    Sheet: 2/15

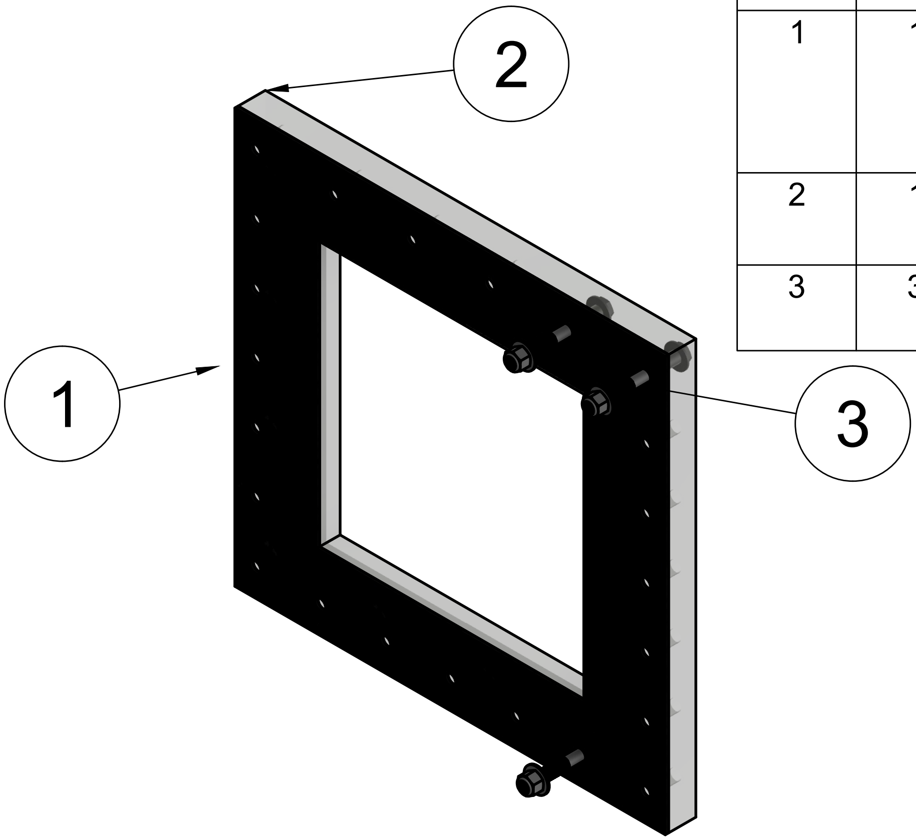


| PARTS LIST | | | |
| --- | --- | --- | --- |
| ITEM | QTY | PART NUMBER | MATERIAL |
| 1 | 1 | Gasket (1)_6e6c4765-4a2d-4d7b-96d8-11503c7e4341 | Rubber, Black |
| 2 | 1 | Bottom section flange (1) | Acrylic, Clear |
| 3 | 3 | 3-8-24 bolt assembly | Steel |

Bottom section flange

----

Scale: 1:5 Sheet: 3/15

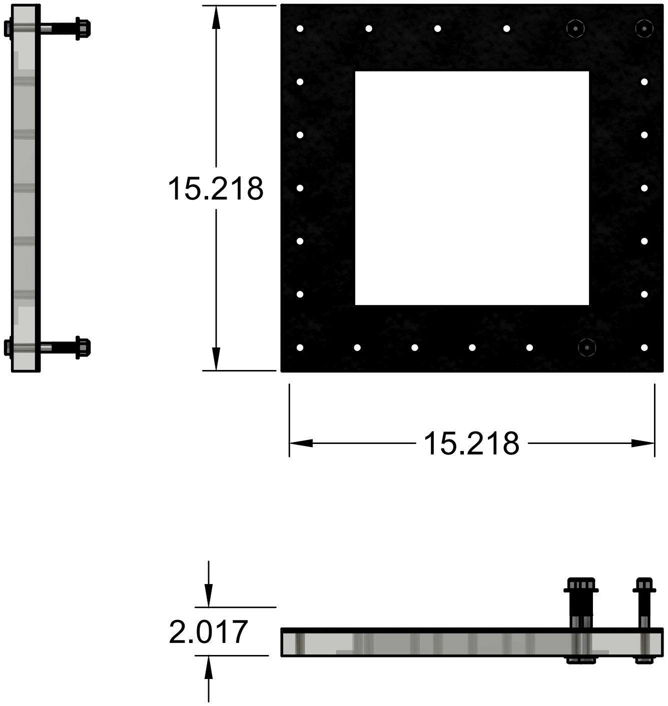


### Bottom section flange

----

Scale: 1:8

Sheet: 4/15

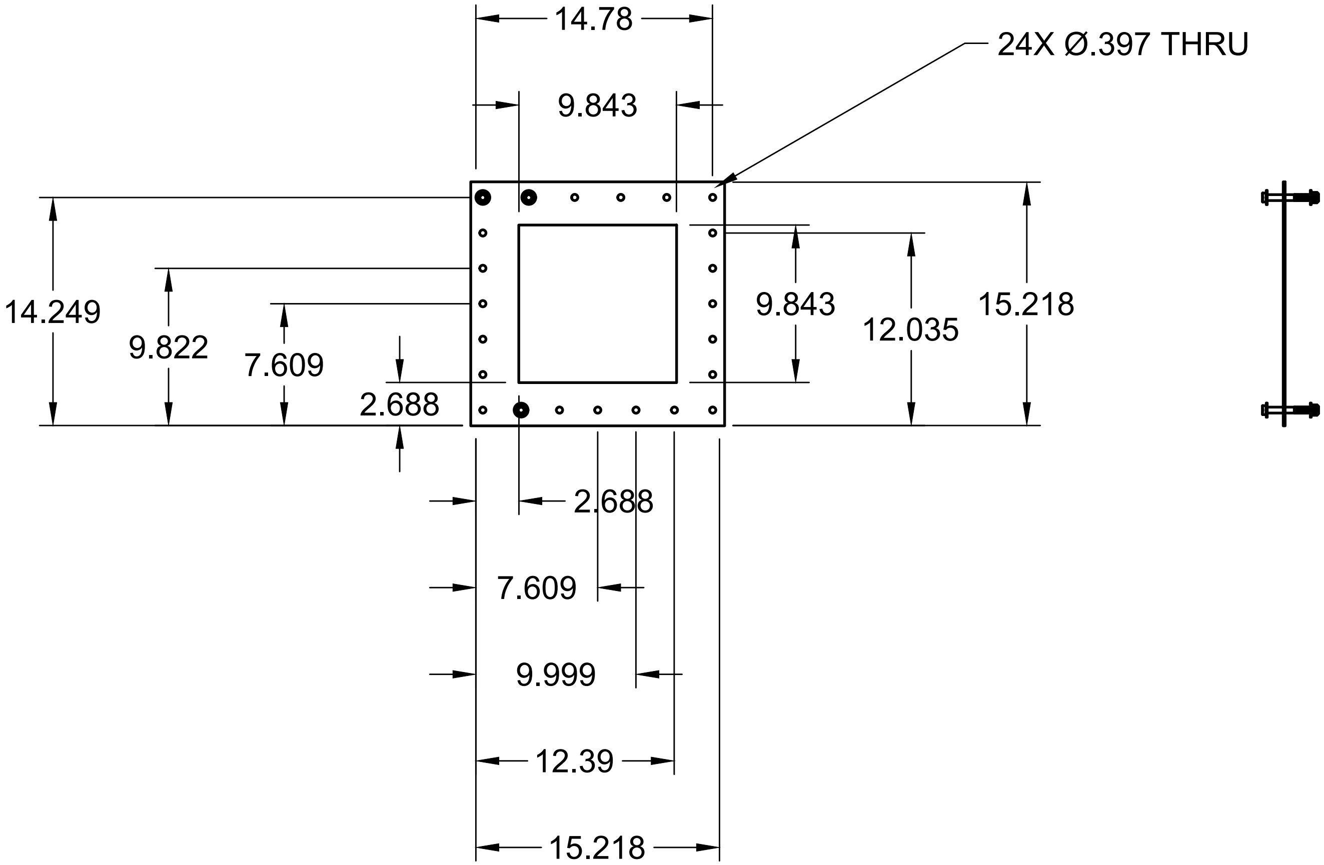


### Bottom section flange

----

Scale: 1" = 1'-0"

Sheet: 5/15

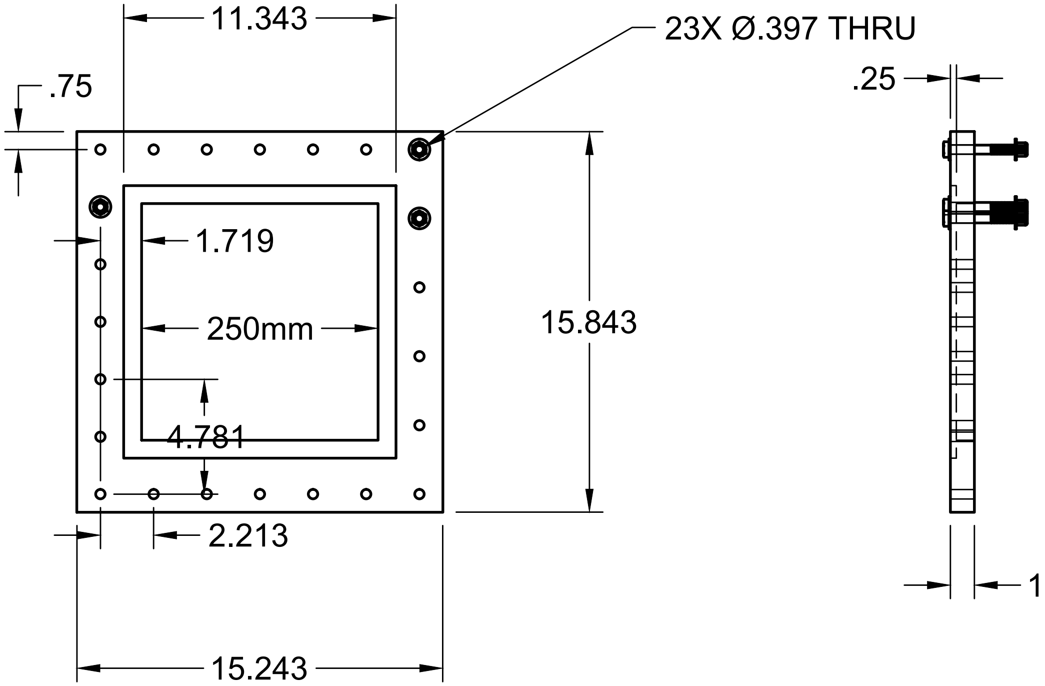


### Bottom section flange

----

Scale: 1:8

Sheet: 6/15

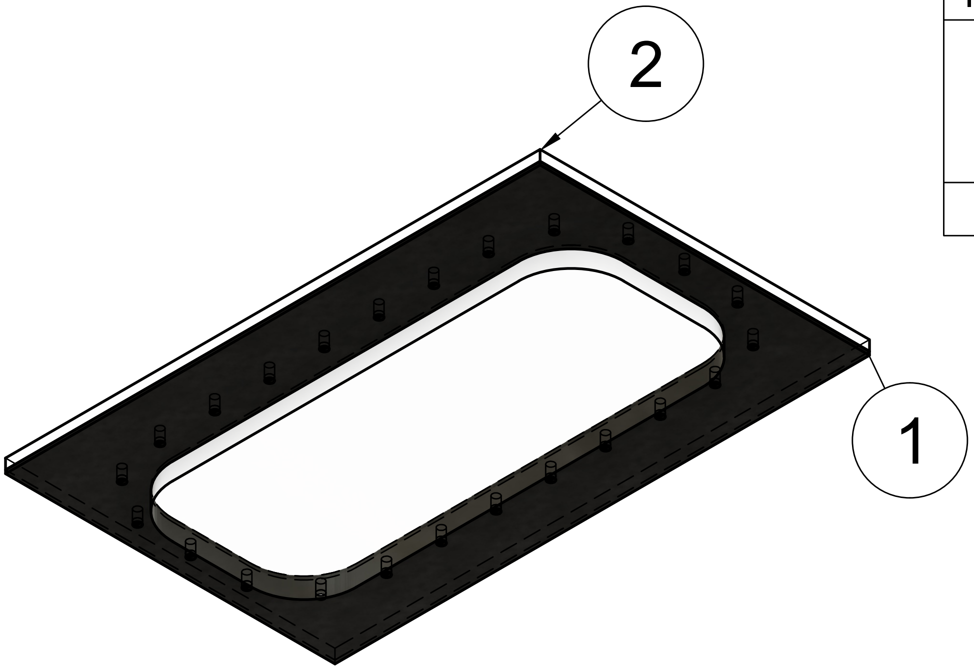


| PARTS LIST | | | |
| --- | --- | --- | --- |
| ITEM | QTY | PART NUMBER | MATERIAL |
| 1 | 1 | Gasket (2)_2c87db82-fd65-4eda-a889-f42ed2c02657 | Rubber, Black |
| 2 | 1 | Access panel (1) | Acrylic, Clear |

Access panel

----

Scale: 1:5    Sheet: 7/15

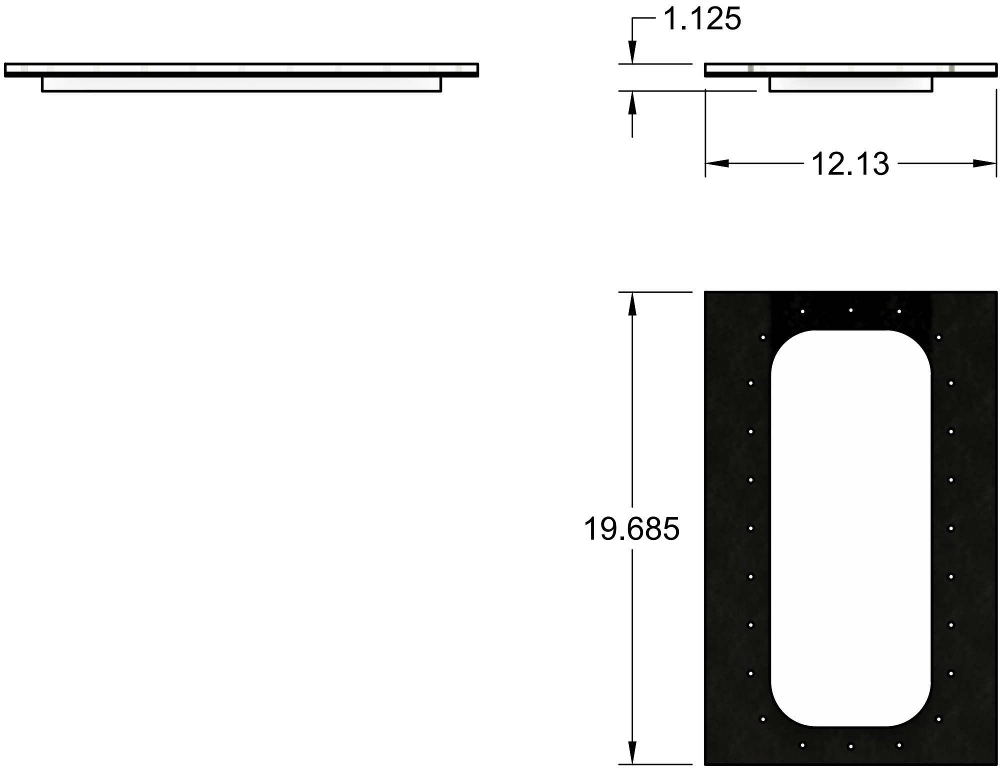


### Access panel

----

Scale: 1:8

Sheet: 8/15

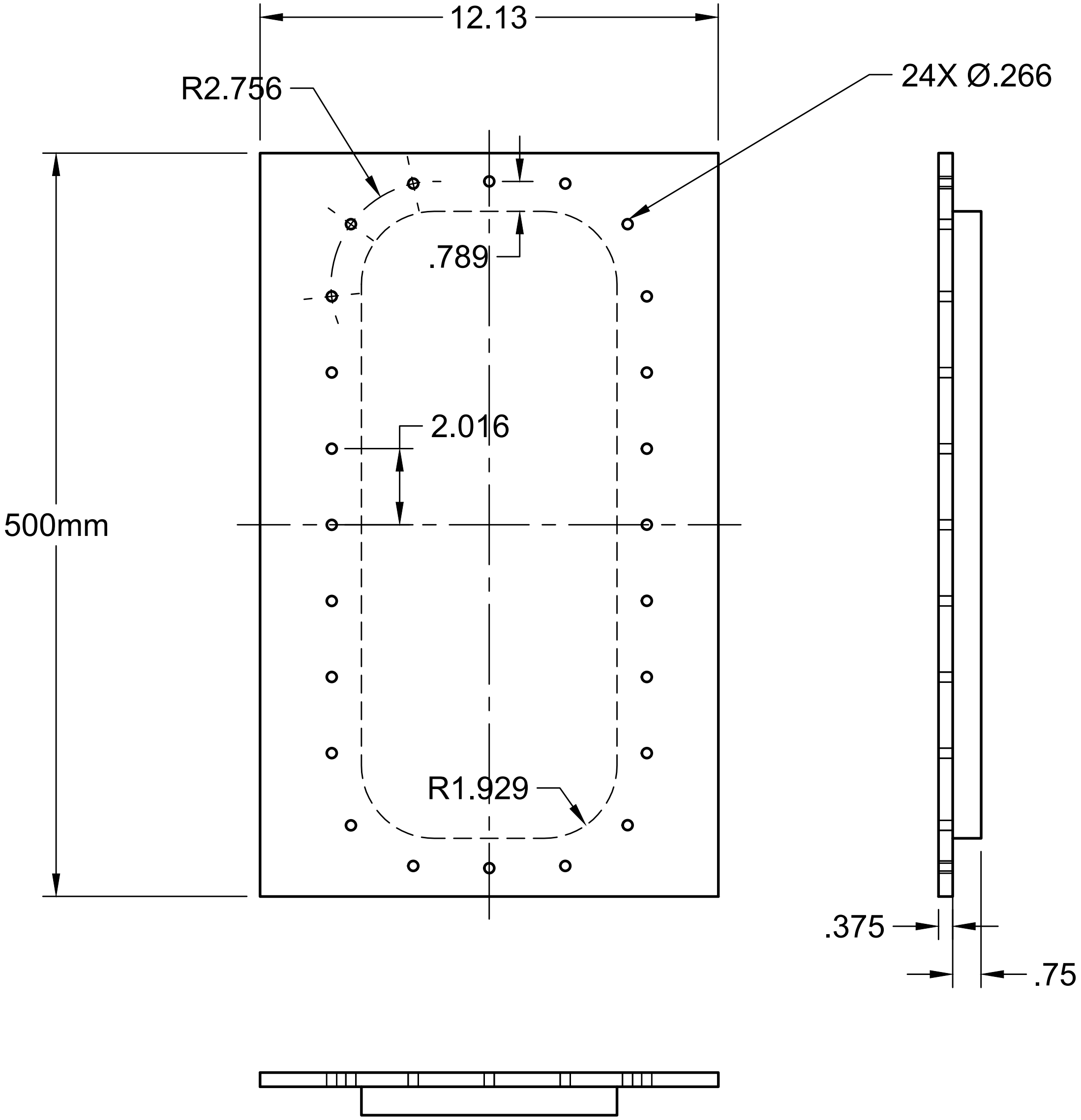


### Access panel (1)

----

Scale: 1:5

Sheet: 9/15

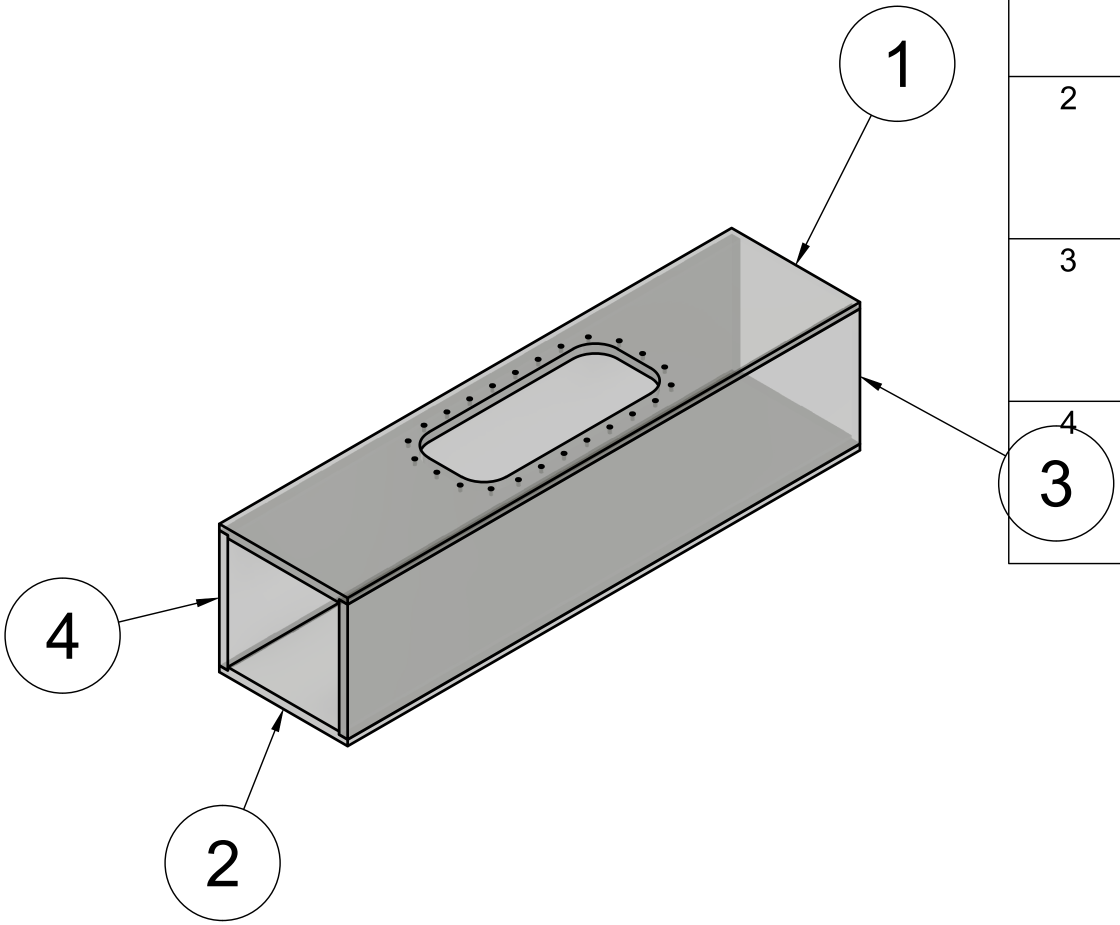


PARTS LIST

| ITEM | QTY | PART NUMBER | MATERIAL |
|---|---|---|---|
| 1 | 1 | Bottom section top_b7668044-ddf5-4e6d-b6b0-940a743659f9 | Acrylic, Clear |
| 2 | 1 | Bottom section bottom_f751f655-9e77-444c-9d05-c0ff661a9147 | Acrylic, Clear |
| 3 | 1 | Bottom section right_55100141-f4d5-4cfe-900f-3a3a4021c758 | Acrylic, Clear |
| 4 | 1 | Bottom section left_50e4e7a3-8013-4b02-8815-48c92003c753 | Acrylic, Clear |

Bottom section box

----

Scale: 1" = 1'-0"

Sheet: 10/15

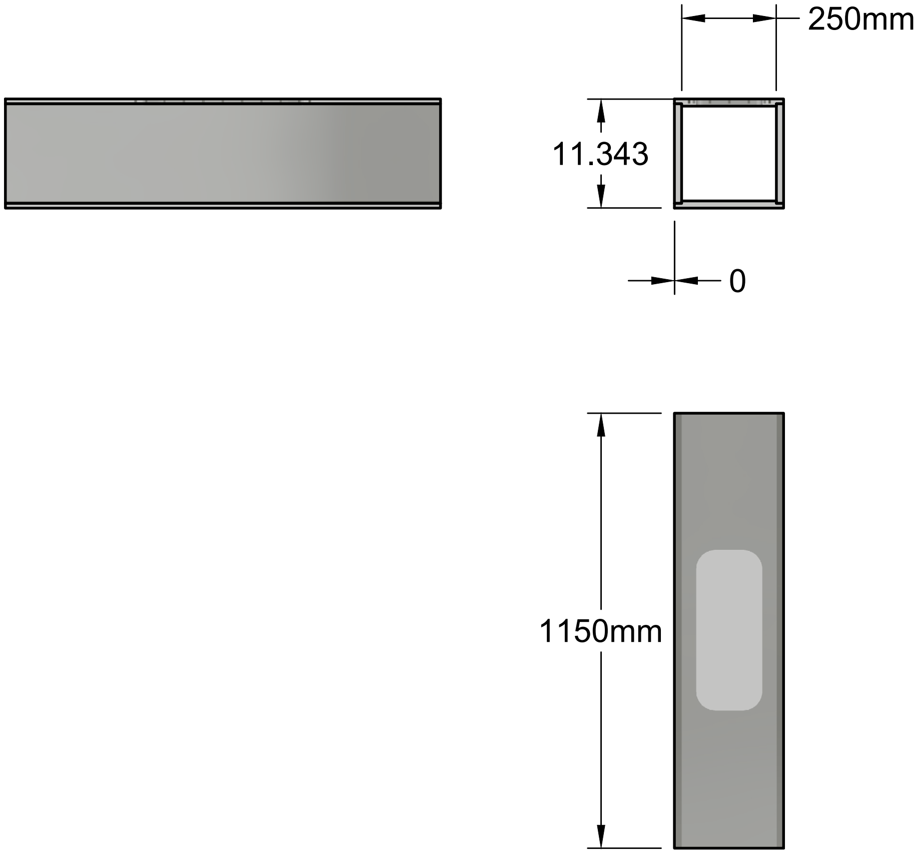


### Bottom section box

----

Scale: 1:20

Sheet: 11/15

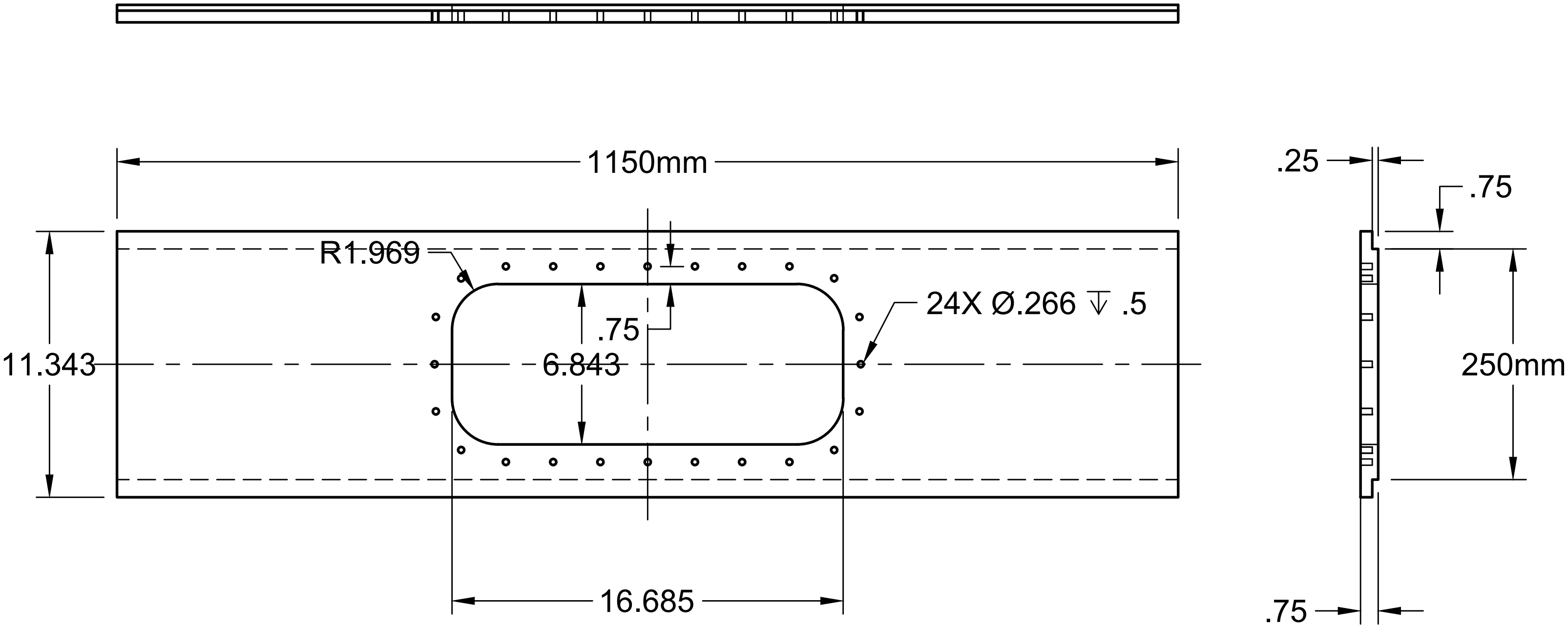


### Bottom section top

\----

Scale: 1:8

Sheet: 12/15

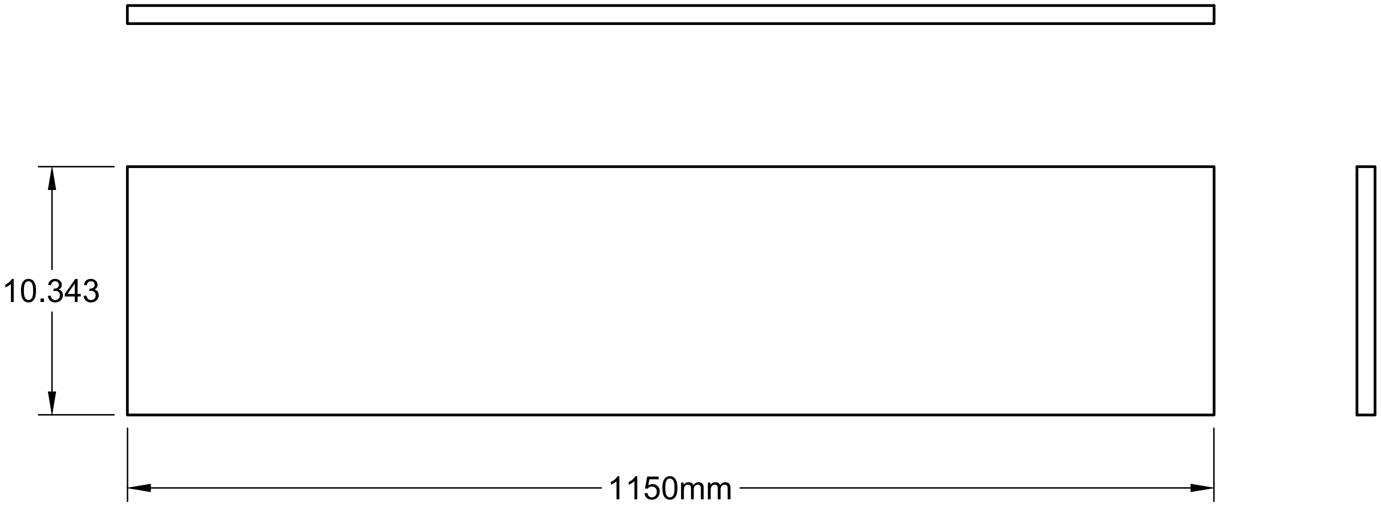


Bottom section left

----

Scale: 1:8

Sheet: 13/15

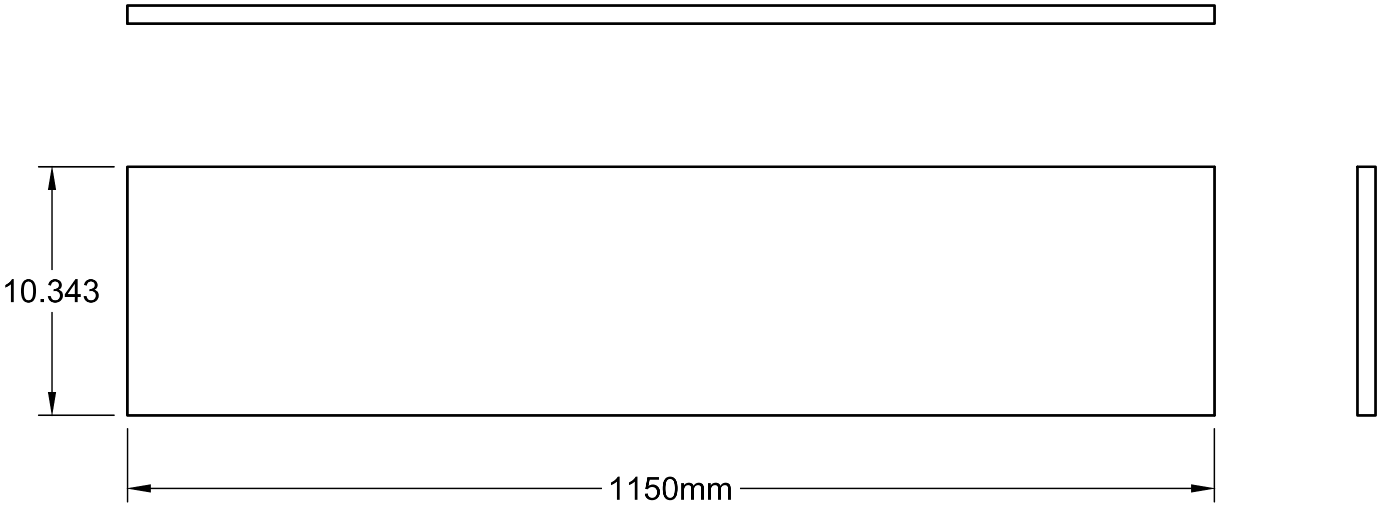


### Bottom section right

----

Scale: 1:8

Sheet: 14/15

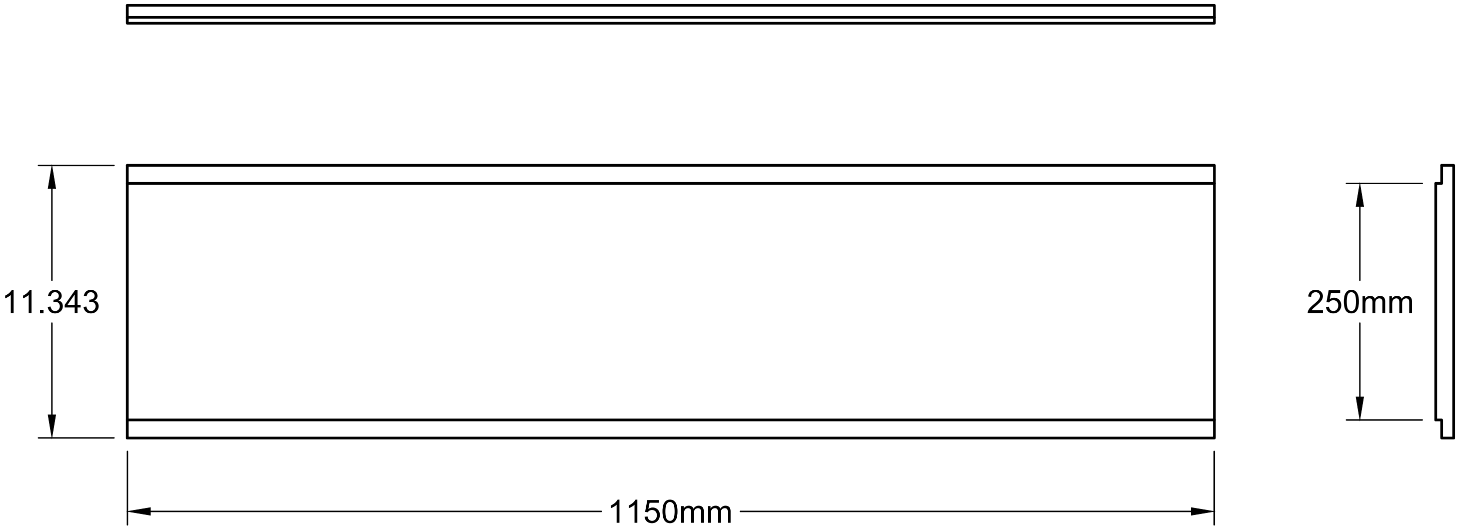


### Bottom section bottom

----

Scale: 1:8

Sheet: 15/15
