## Supplementary material for "Compact recirculating flow tanks for biological experiments": Design files for both tanks: 3D models (STEP, Fusion 360), drawings (PDF), laser-cutting files (DXF) and 3D-printable parts (STL). See README.: Flange drawing.pdf

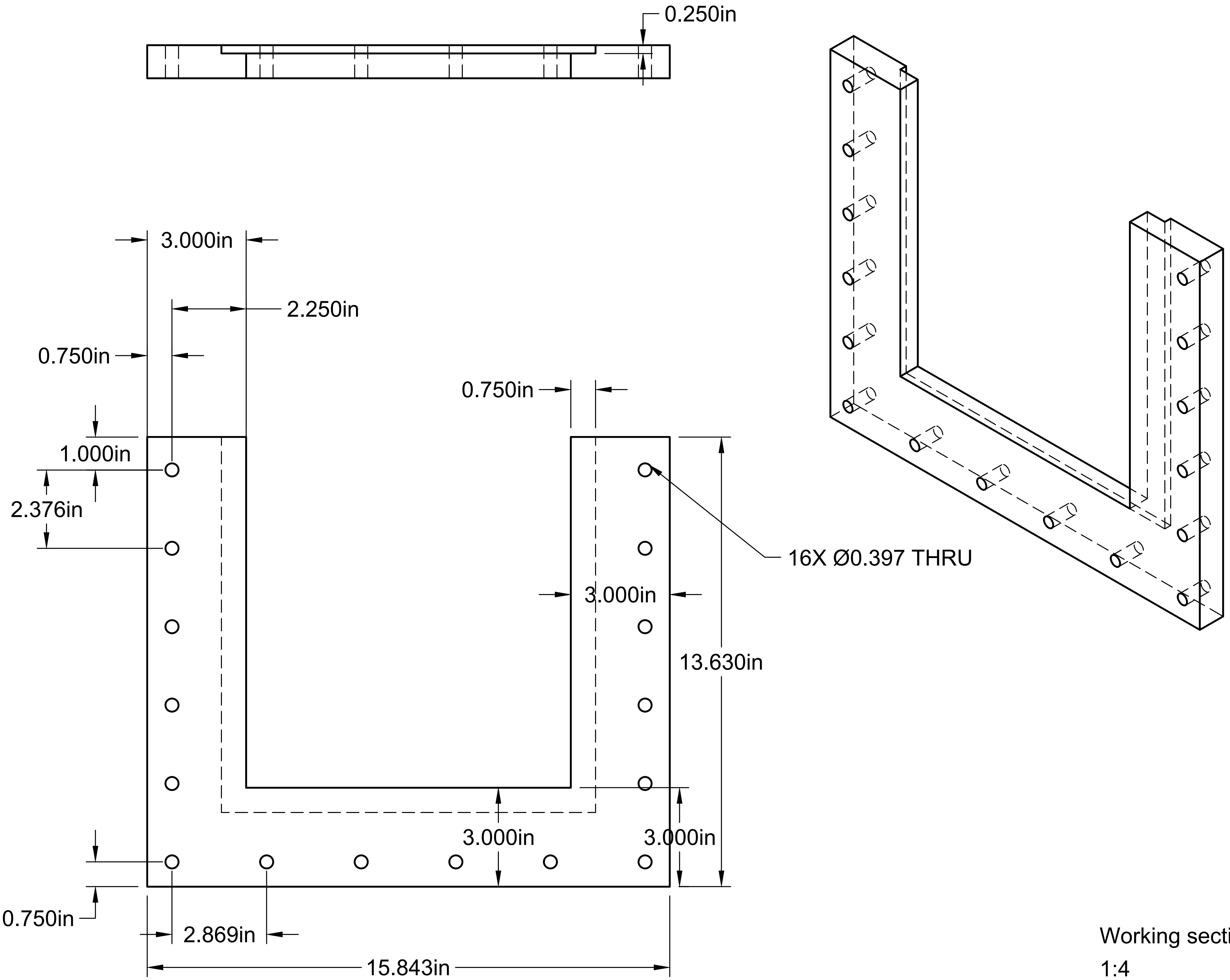


Working section flange (1)

1:4

1/6

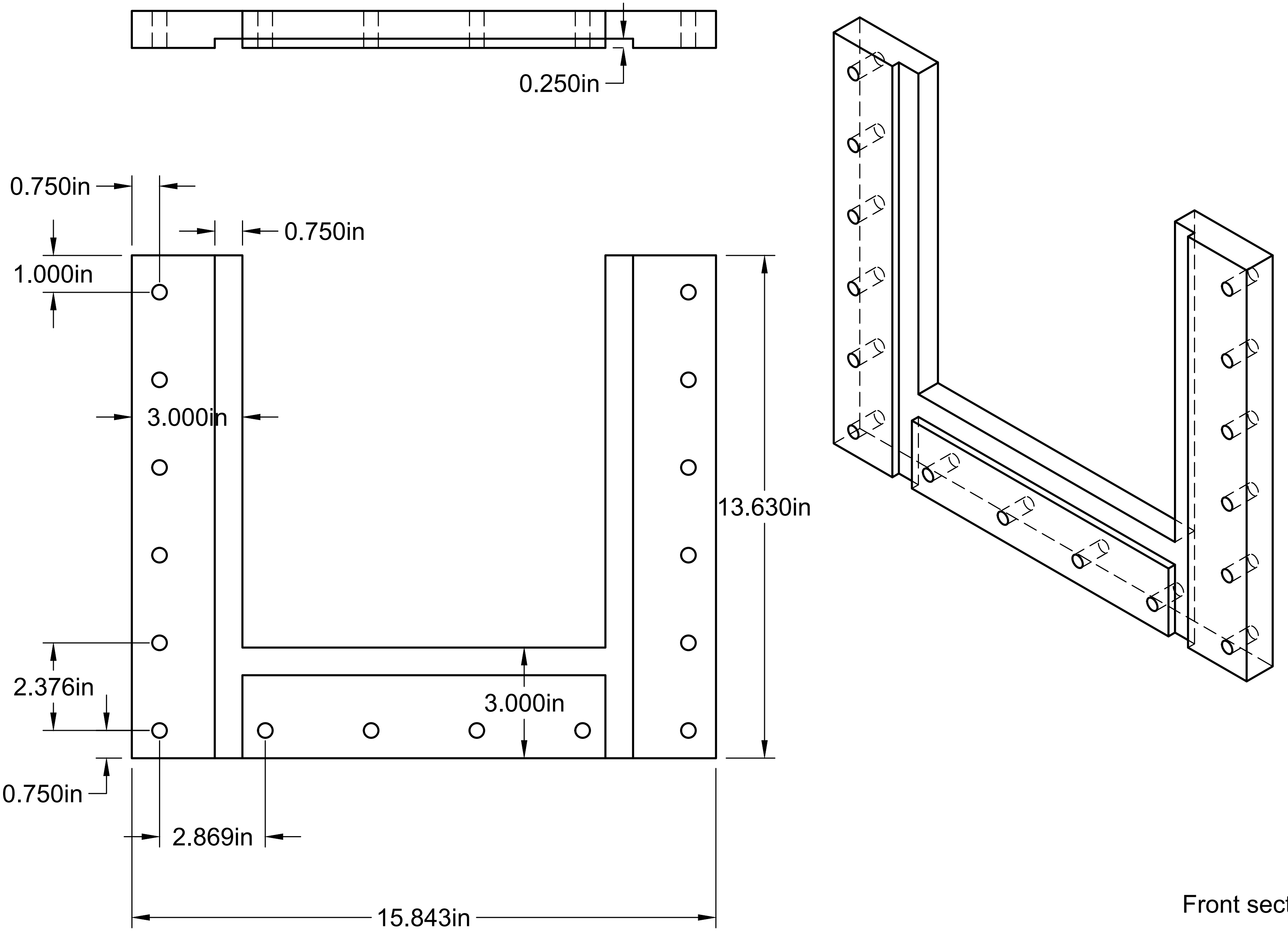


Front section upper flange

1:4

2/6

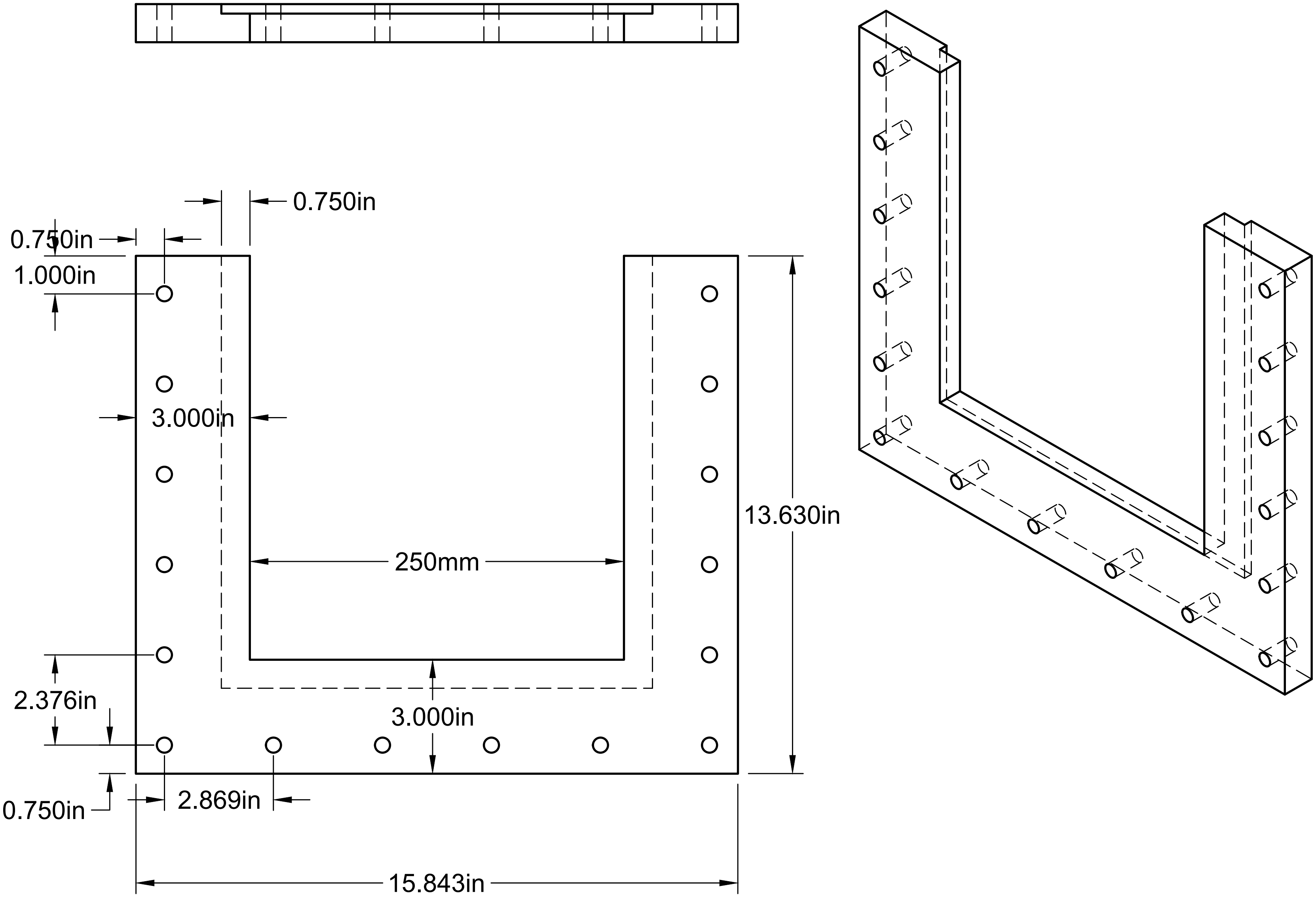


Back section upper flange

1:4

3/6

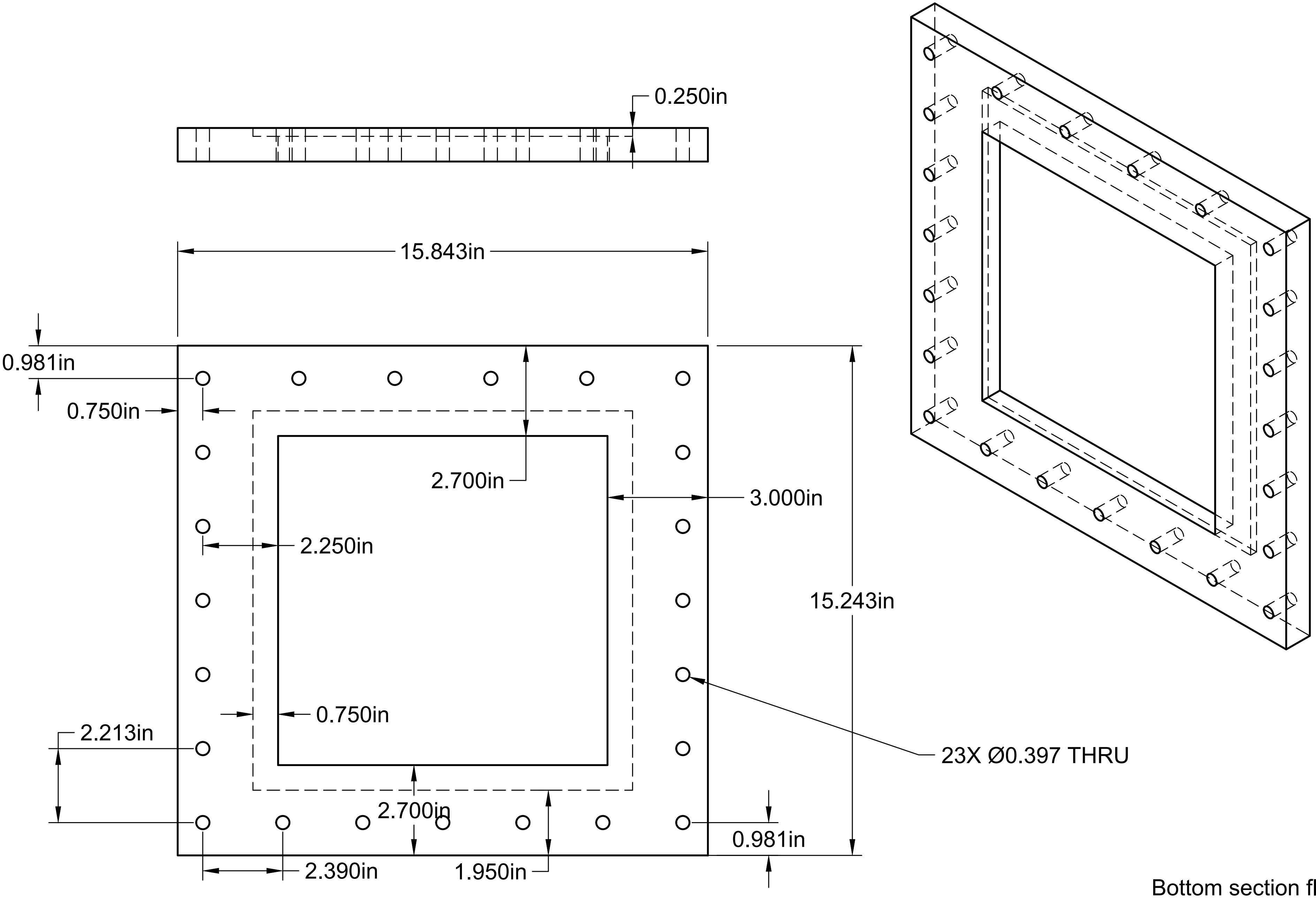


Bottom section flange (1)

1:5

4/6

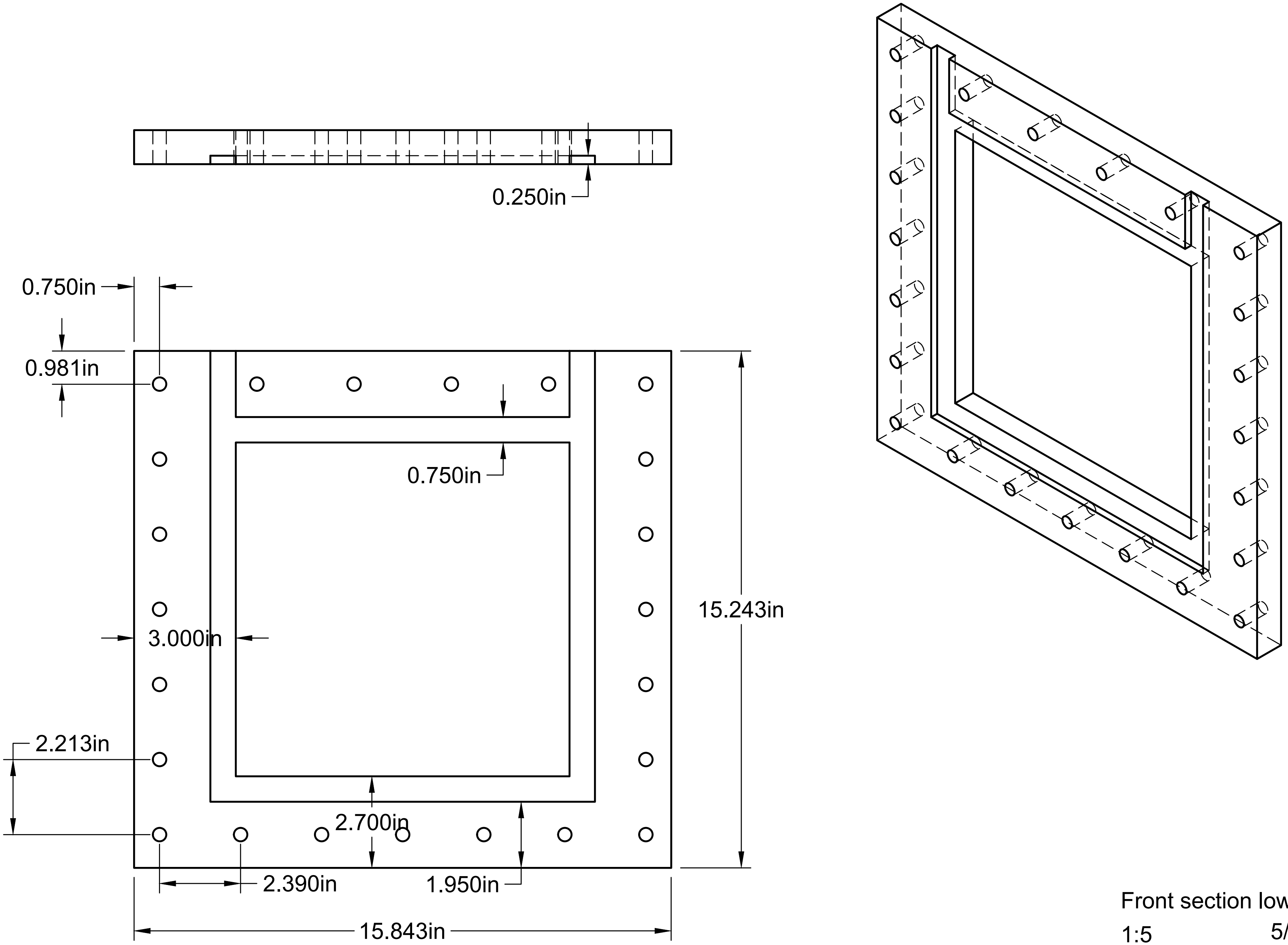


Front section lower flange

1:5

5/6

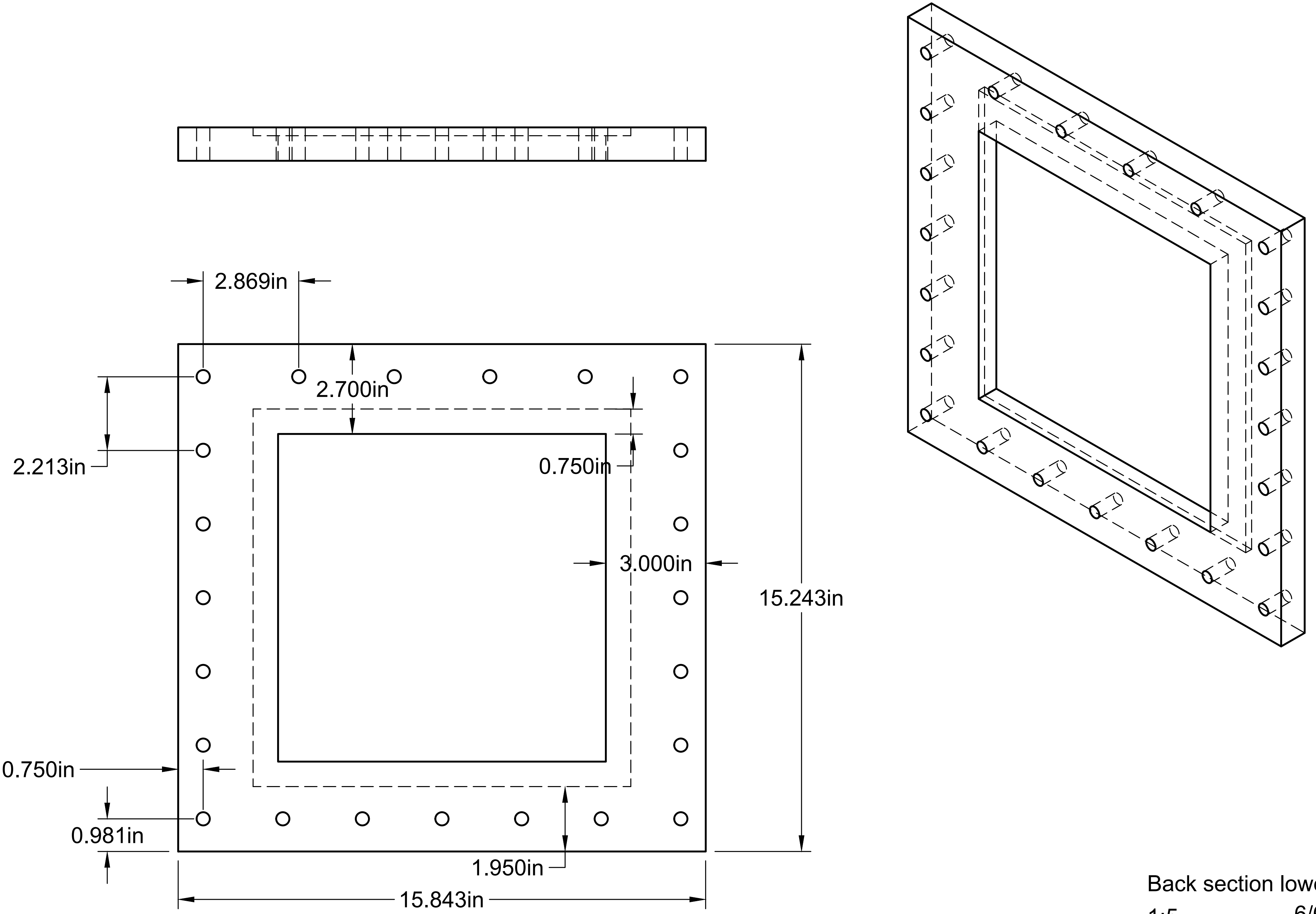


Back section lower flange

1:5

6/6
