## Supplementary material for "Compact recirculating flow tanks for biological experiments": Design files for both tanks: 3D models (STEP, Fusion 360), drawings (PDF), laser-cutting files (DXF) and 3D-printable parts (STL). See README.: Front section drawing.pdf

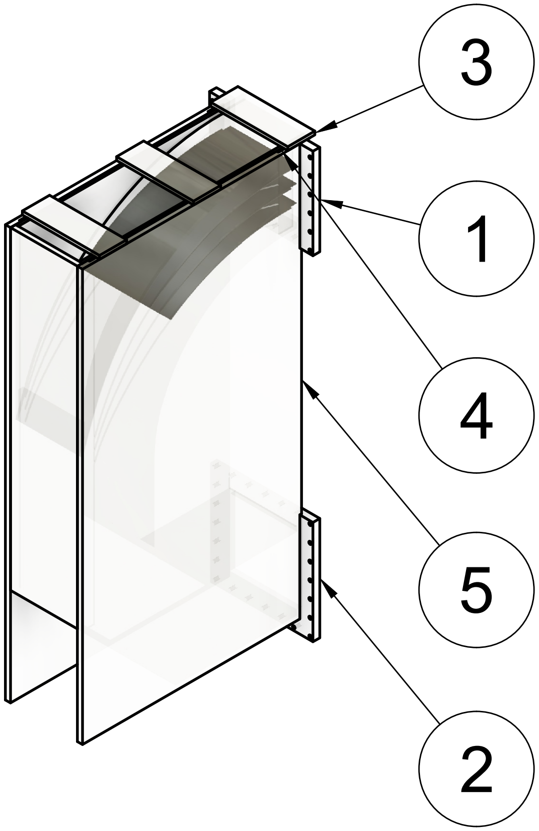


| PARTS LIST | | | |
| --- | --- | --- | --- |
| ITEM | QTY | PART NUMBER | MATERIAL |
| 1 | 1 | Front section upper flange | ACRYLIC, CLEAR |
| 2 | 1 | Front section lower flange | ACRYLIC, CLEAR |
| 3 | 1 | Top curve_67cda744-00c0-4ec5-b44d-a03cb2149f29 | ---- |
| 4 | 1 | Vanes_5951280c-0576-4789-b91e-c4d5cd12b560 | ---- |
| 5 | 1 | Front section box_04d67c38-abc1-4e7a-a534-2005f60acef7 | ACRYLIC, CLEAR |

----

----

Scale: 1:20 Sheet: 1/20

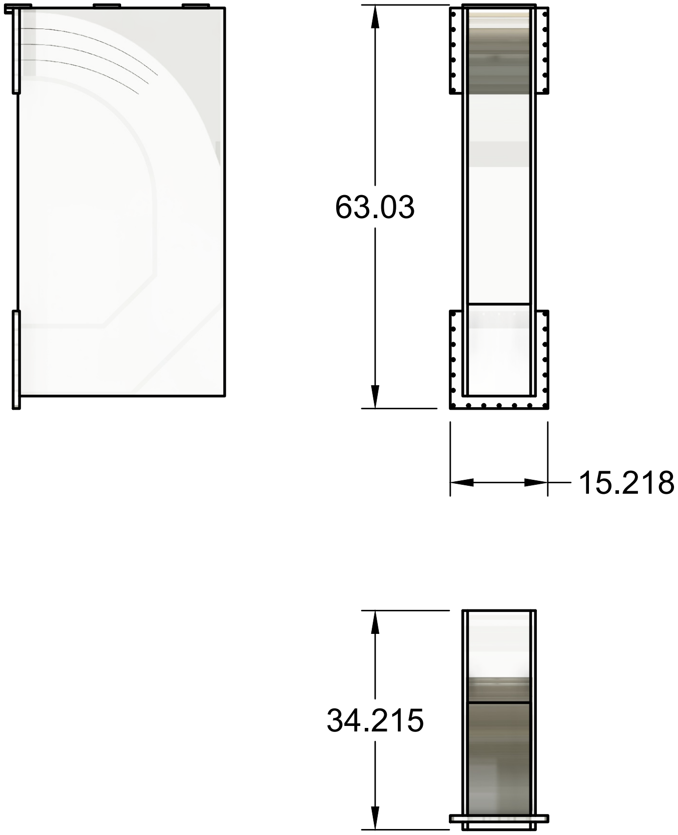


----

----

Scale: 1:30    Sheet: 2/20

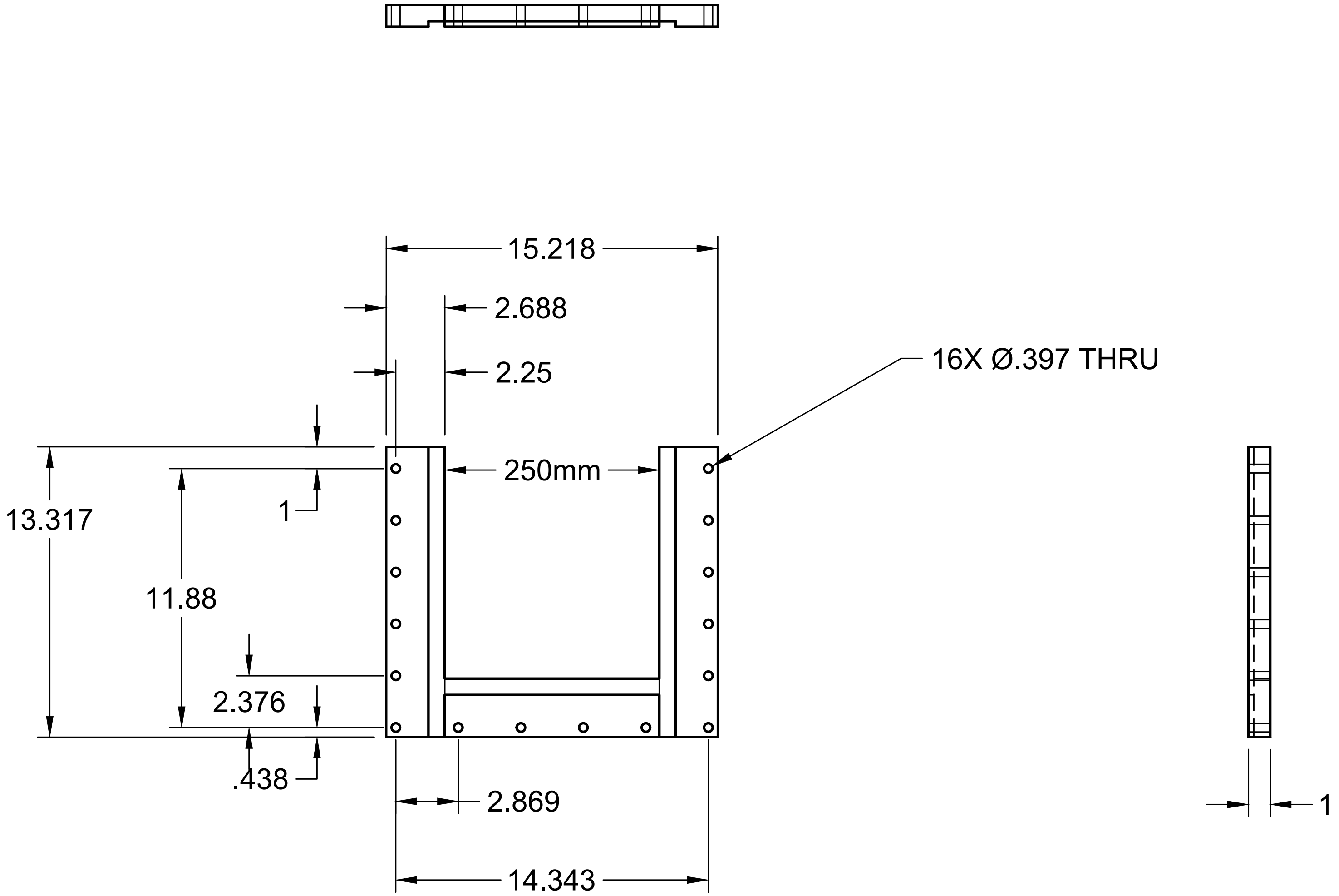


----

----

Scale: 1" = 1'-0" Sheet: 3/20

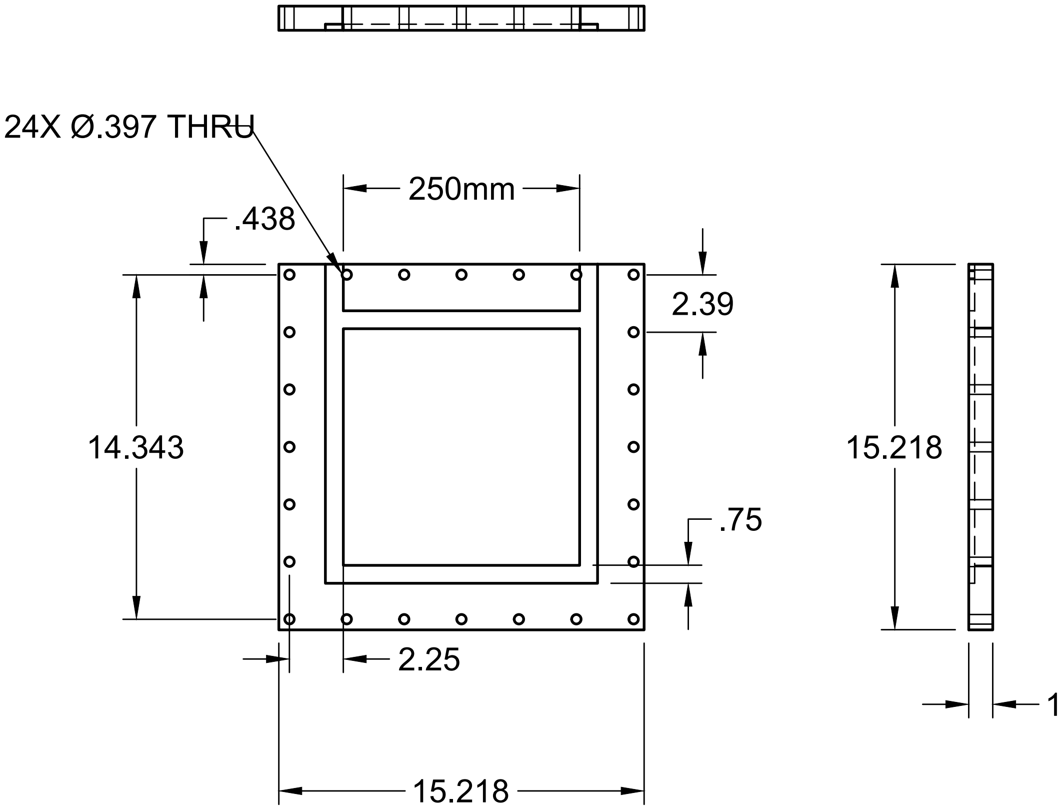


----

----

Scale: 1/2" = 1'-0" Sheet: 4/20

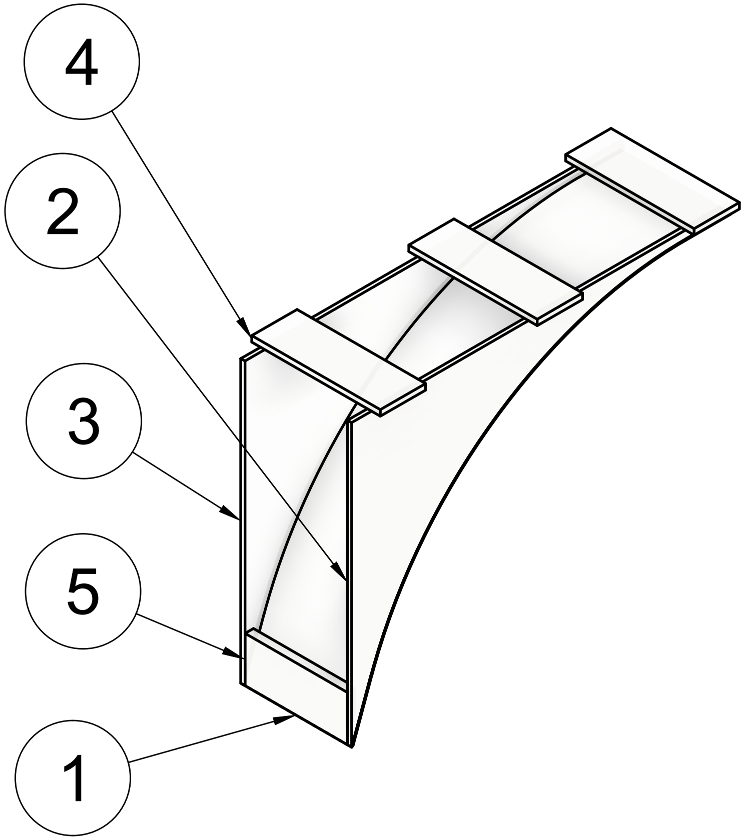


| PARTS LIST | | | |
| --- | --- | --- | --- |
| ITEM | QTY | PART NUMBER | MATERIAL |
| 1 | 1 | Curve_3e2d4262-1d90-42c7-8d47-9c63eb7d20f3 | POLYCARBONATE, CLEAR |
| 2 | 1 | Curve side_263d8e89-d25b-4189-98aa-ed57624354e3 | ACRYLIC, CLEAR |
| 3 | 1 | Curve side (1)_7cb7ffce-df3e-4bf8-92f2-2f991f24713a | ACRYLIC, CLEAR |
| 4 | 1 | Curve top pieces_0485d362-c6cd-4236-a3a3-7d80a7b0c563 | ACRYLIC, CLEAR |
| 5 | 1 | Curve point_62d65ced-8183-476a-8c93-0a9587f27931 | ACRYLIC, CLEAR |

----

----

Scale: 1" = 1'-0" Sheet: 5/20

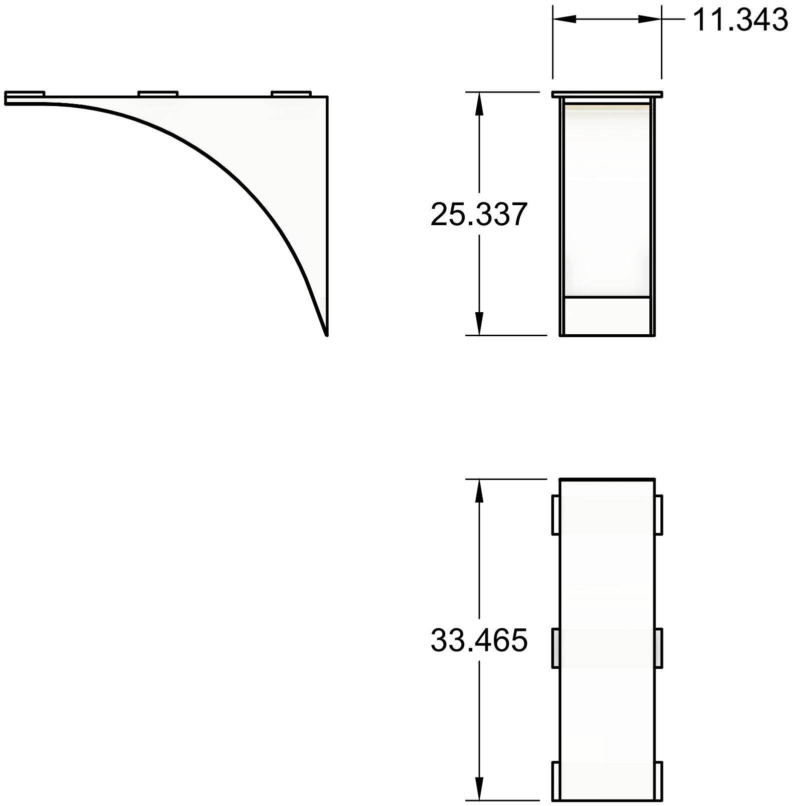


----

----

Scale: 1:20

Sheet: 6/20

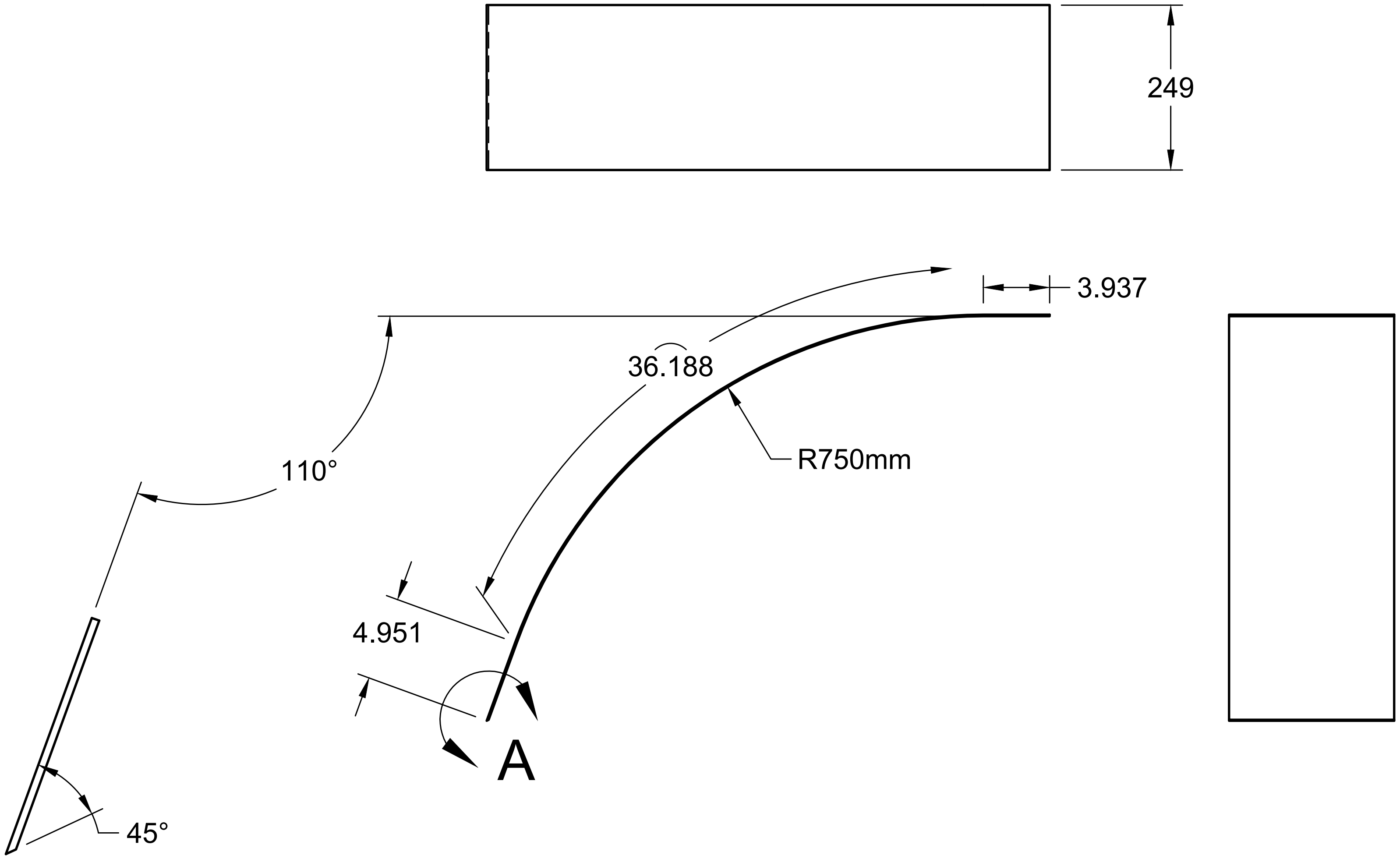


DETAIL A
SCALE 1:2

----

----

Scale: 1:10 Sheet: 7/20

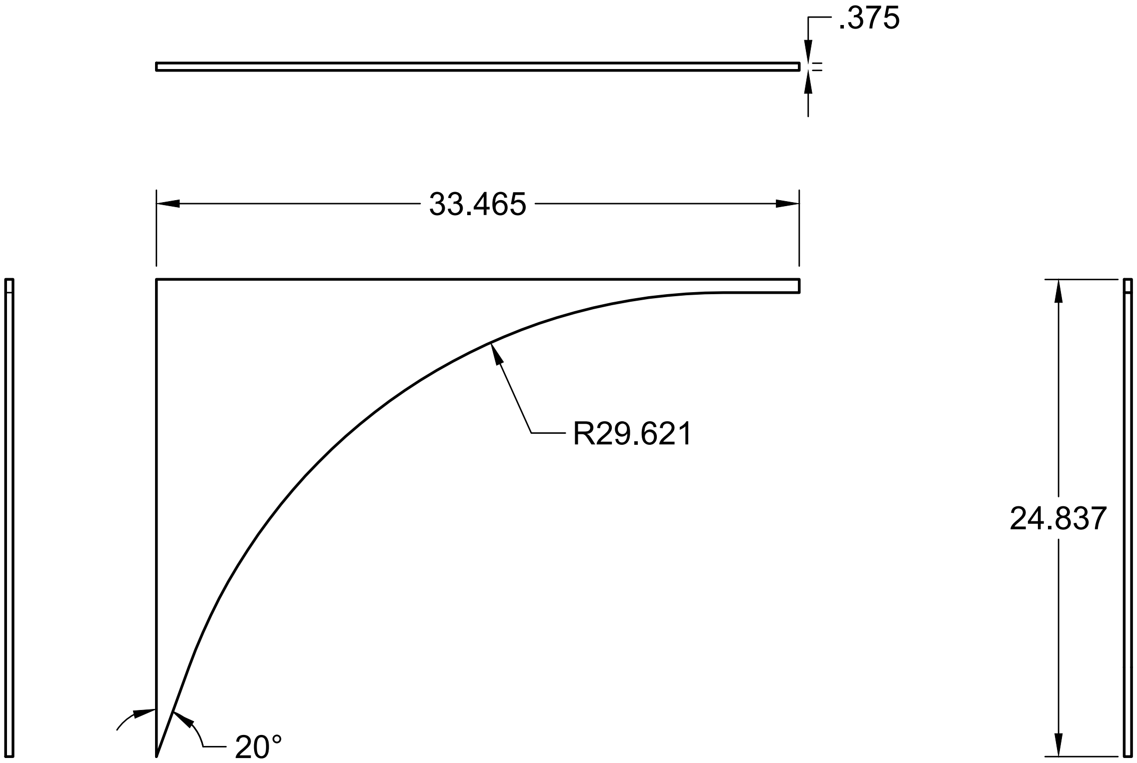


----

----

Scale: 1:10 Sheet: 8/20

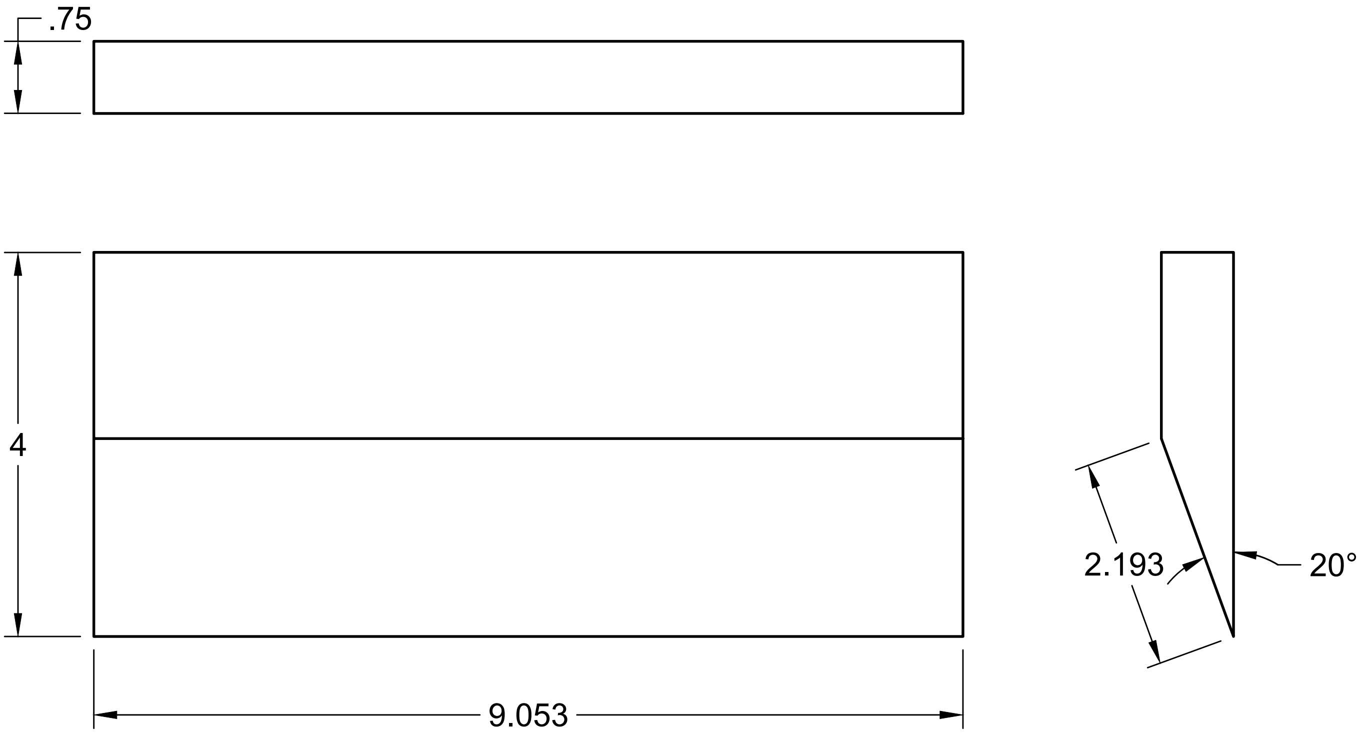


----

----

Scale: 1:2

Sheet: 9/20

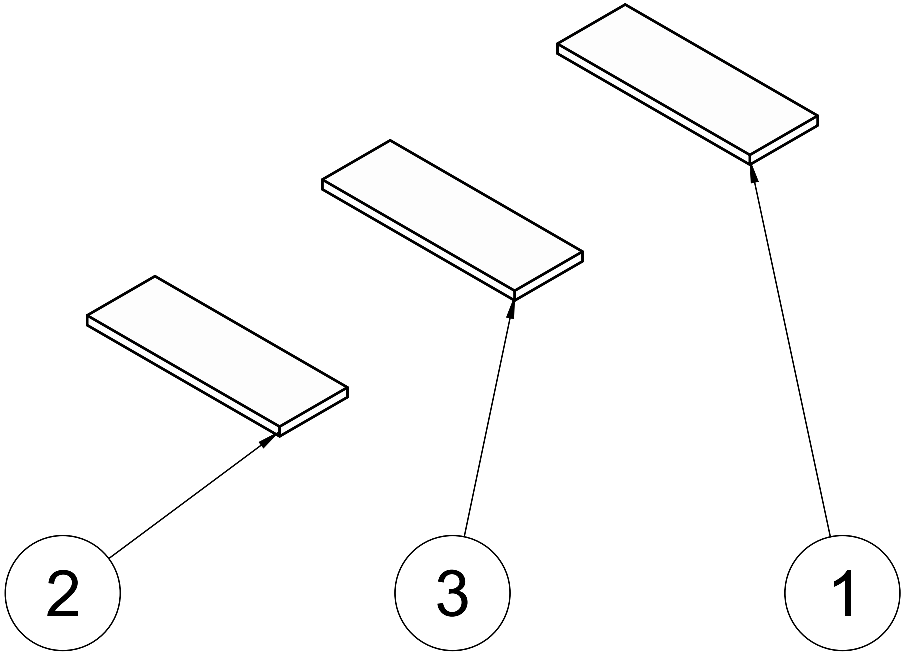


| PARTS LIST | | | |
| --- | --- | --- | --- |
| ITEM | QTY | PART NUMBER | MATERIAL |
| 1 | 1 | Curve top piece_9b9abbbe-7d0c-4392-8950-0f3d8b9666c2 | ACRYLIC, CLEAR |
| 2 | 1 | Curve top piece (1)_1a76432a-daee-48b0-b96b-98bffe289766 | ACRYLIC, CLEAR |
| 3 | 1 | Curve top piece (2)_9b64b974-8d7c-4399-870a-b79c5297d00d | ACRYLIC, CLEAR |

----

----

Scale: 1:8

Sheet: 10/20

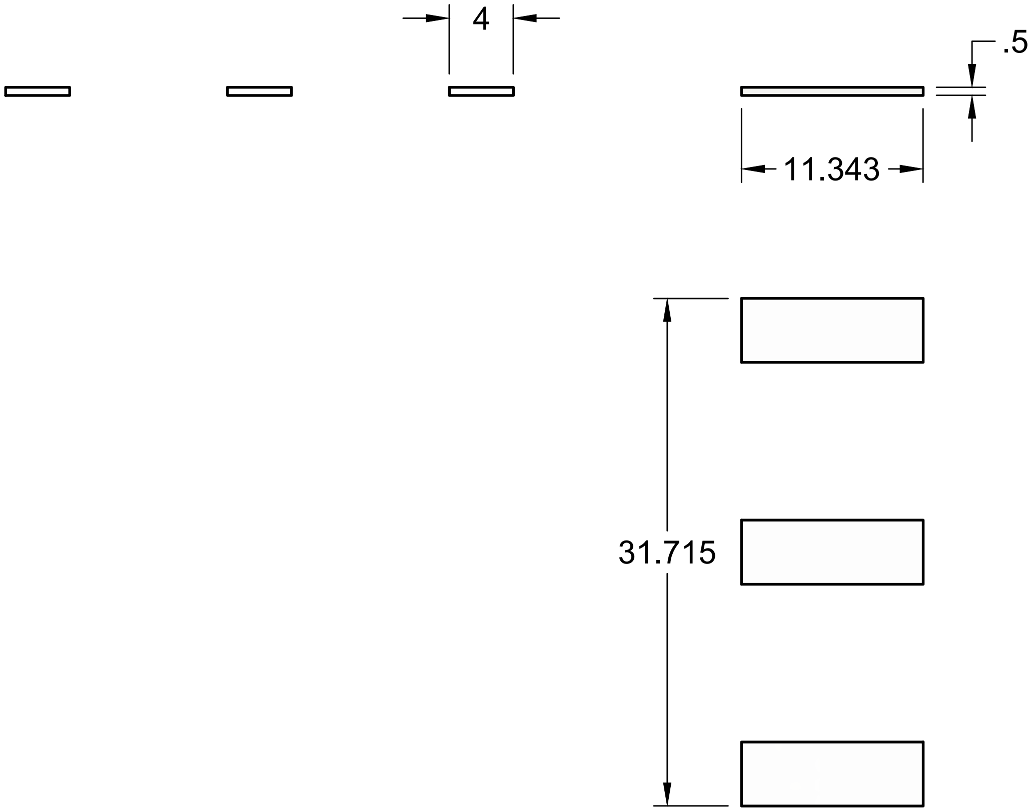


----

----

Scale: 1" = 1'-0" Sheet: 11/20

| PARTS LIST | | | |
| --- | --- | --- | --- |
| ITEM | QTY | PART NUMBER | MATERIAL |
| 1 | 1 | Spacers_626cb22d-e8d6-4d1d-b682-ef589973f410 | ACRYLIC, CLEAR |
| 2 | 1 | Spacers (1)_abd5203e-5ed8-48eb-a4ea-af51d9bd7bdb | ACRYLIC, CLEAR |

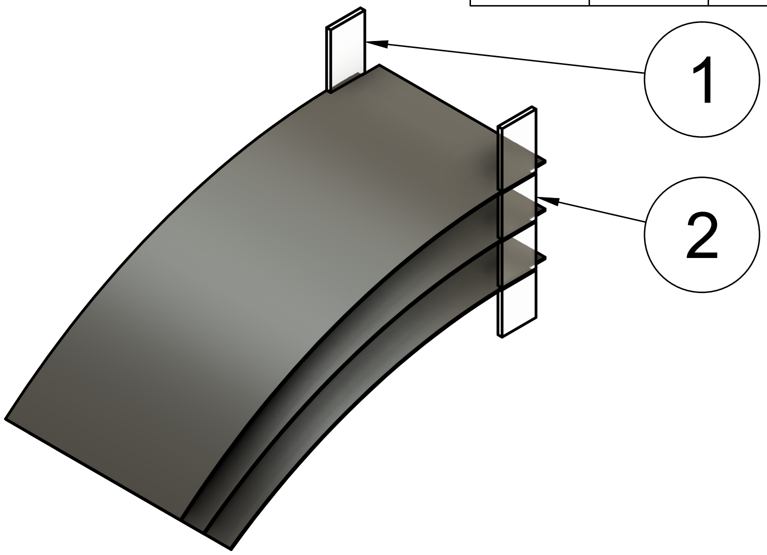


----

----

Scale: 1:8

Sheet: 12/20

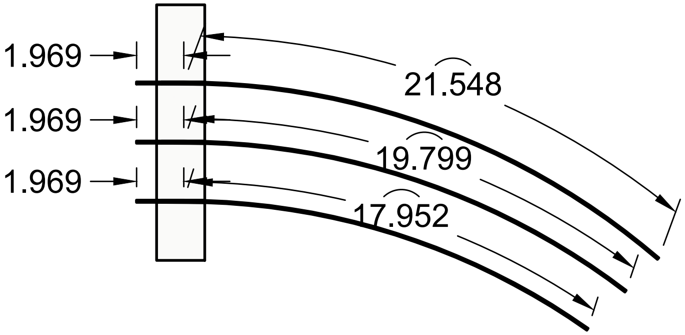


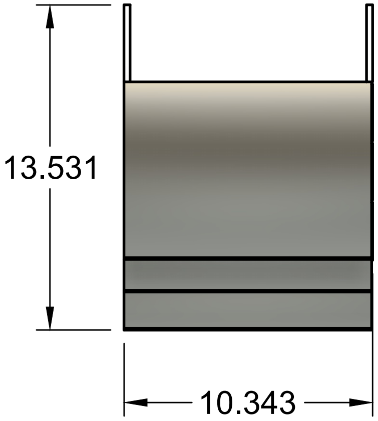


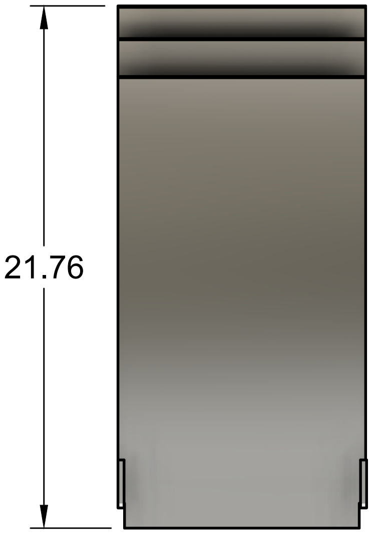


----

----

Scale: 1:8 Sheet: 13/20

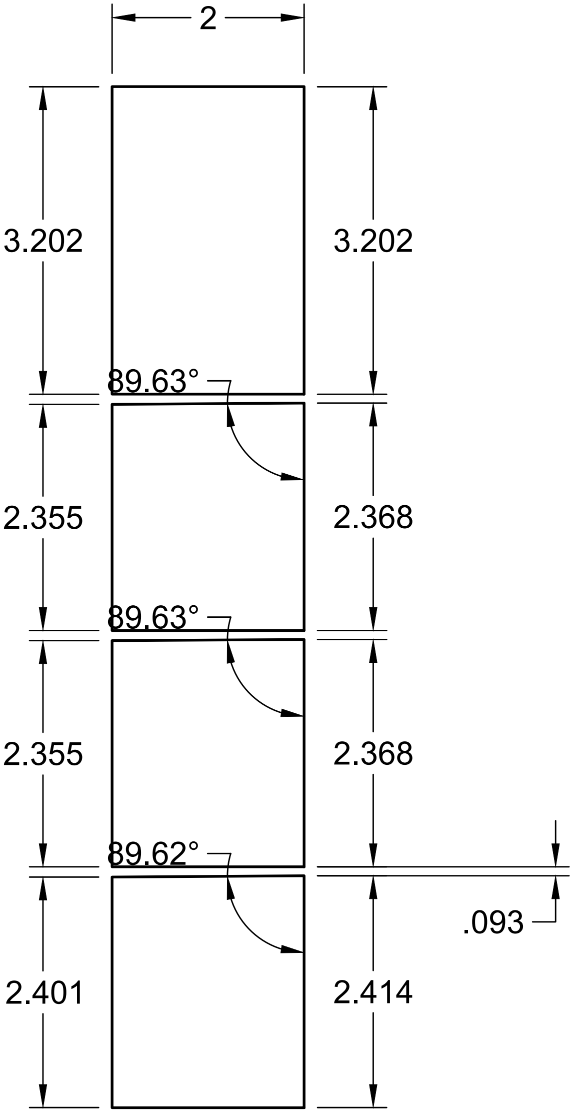


----

----

Scale: 1:2

Sheet: 14/20

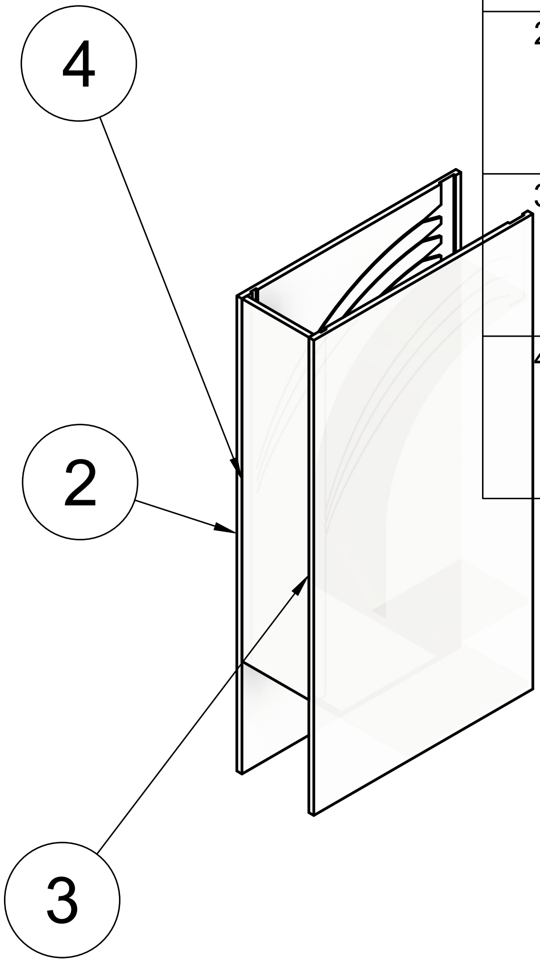


| PARTS LIST | | | |
|---|---|---|---|
| ITEM | QTY | PART NUMBER | MATERIAL |
| 1 | 1 | Front section inner_9a6632f8-051e-4818-93a7-4d1705f46971 | ACRYLIC, CLEAR |
| 2 | 1 | Front section left_d7285f52-5bac-4743-8c8b-d414756dd3b6 | ACRYLIC, CLEAR |
| 3 | 1 | Front section right_86e8a978-683f-4009-be17-748059386886 | ACRYLIC, CLEAR |
| 4 | 1 | Front section outer_5879e7be-379d-4845-af58-0a3ccd7a3deb | ACRYLIC, CLEAR |

----

----

Scale: 1:20 Sheet: 15/20

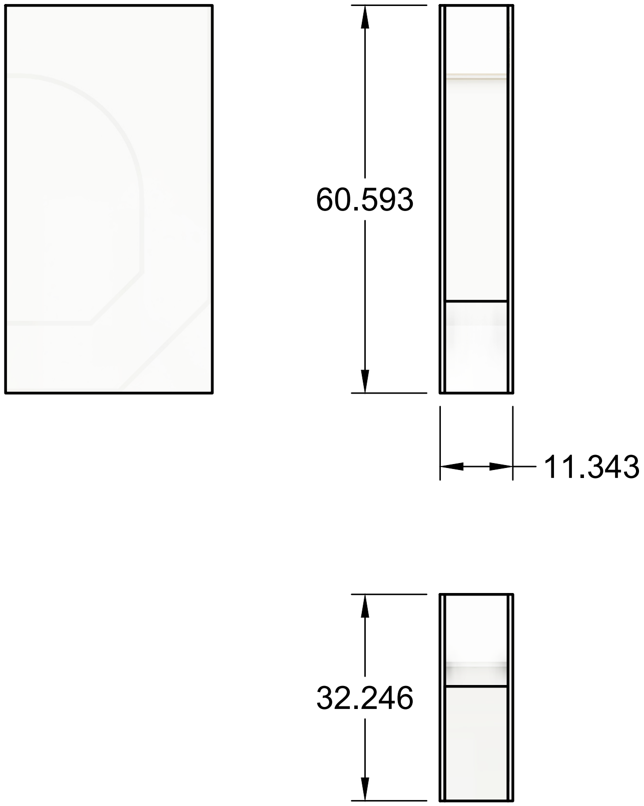


----

----

Scale: 1:30 Sheet: 16/20

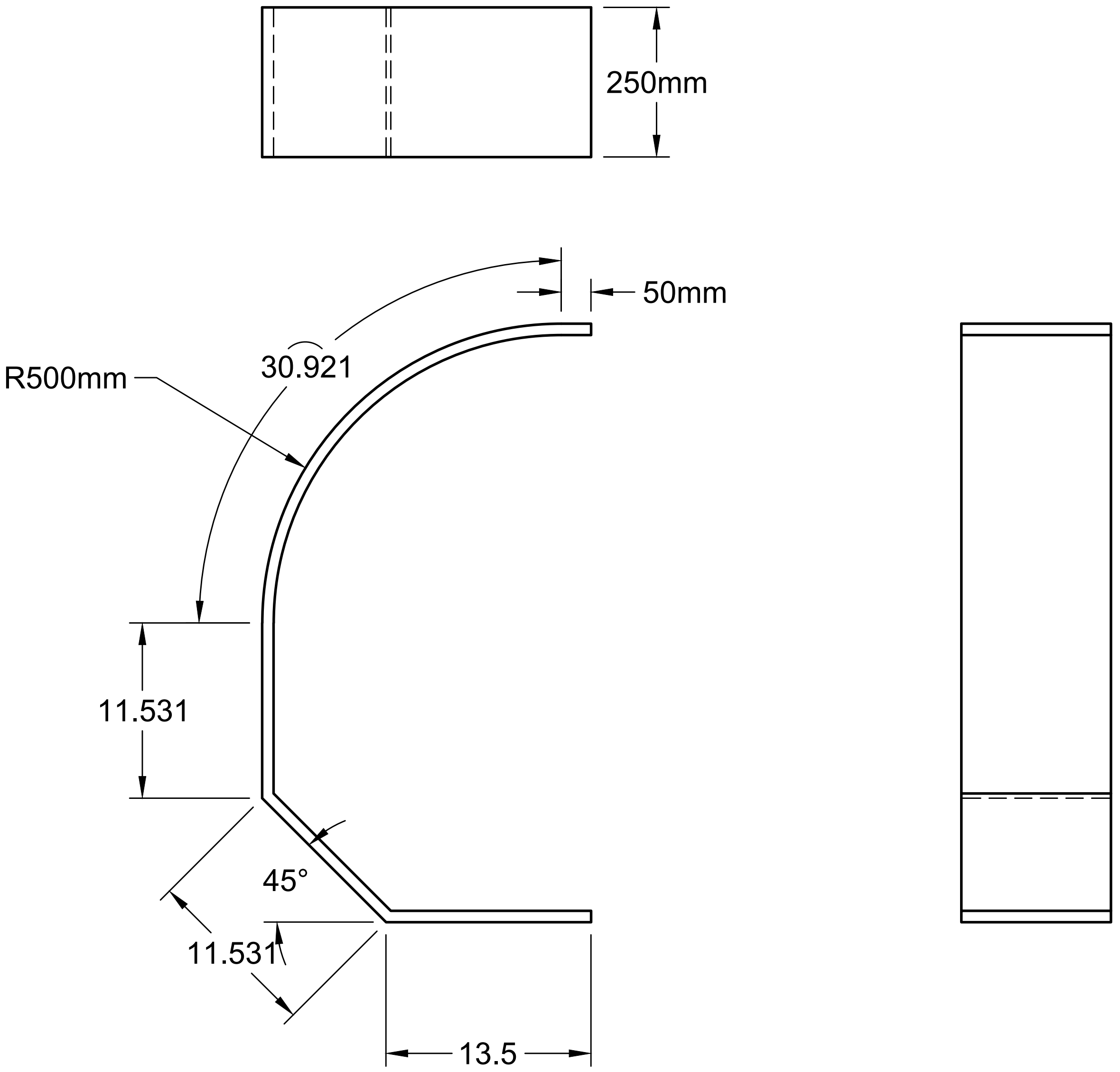


----

----

Scale: 1:30

Sheet: 17/20

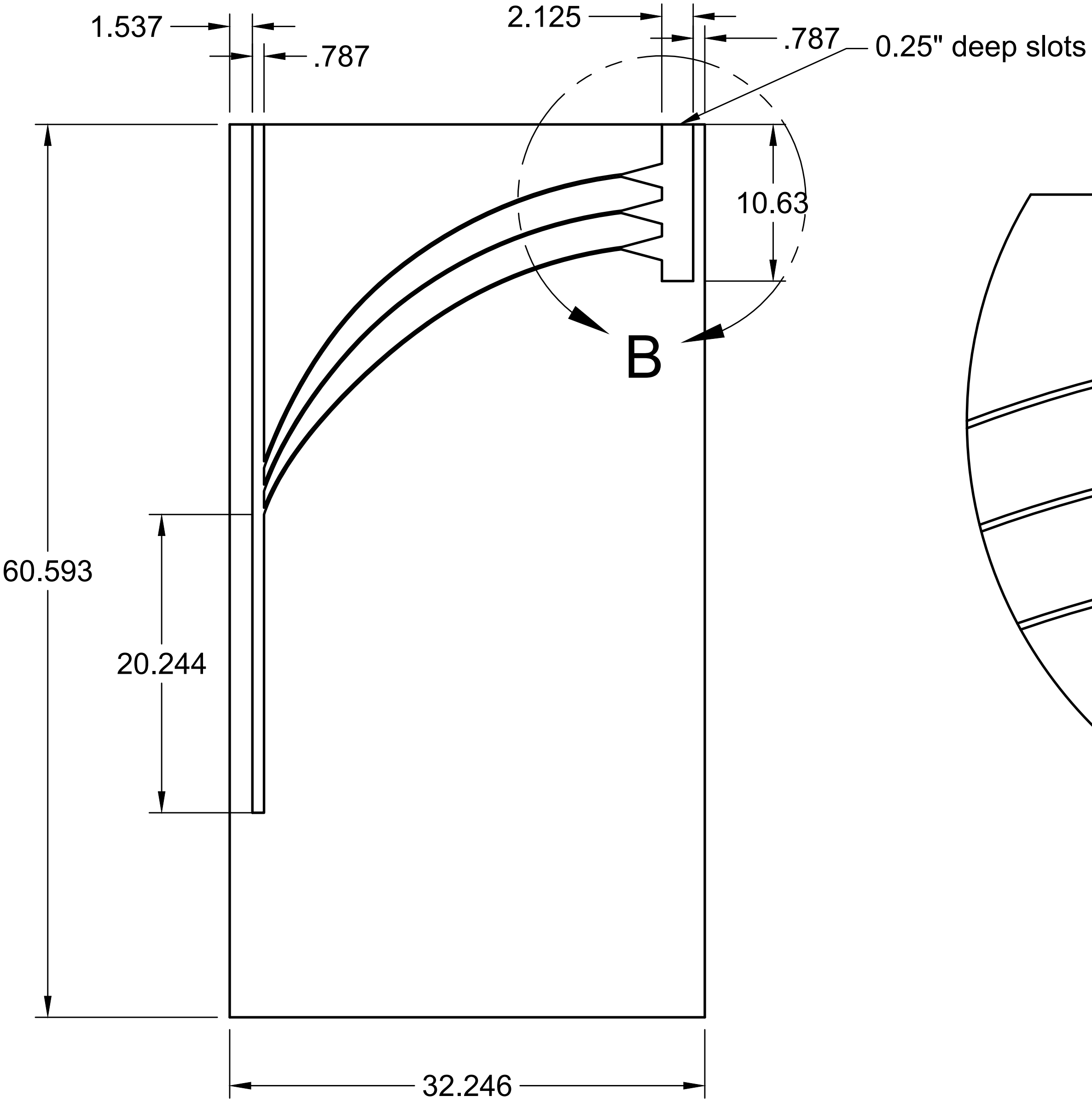


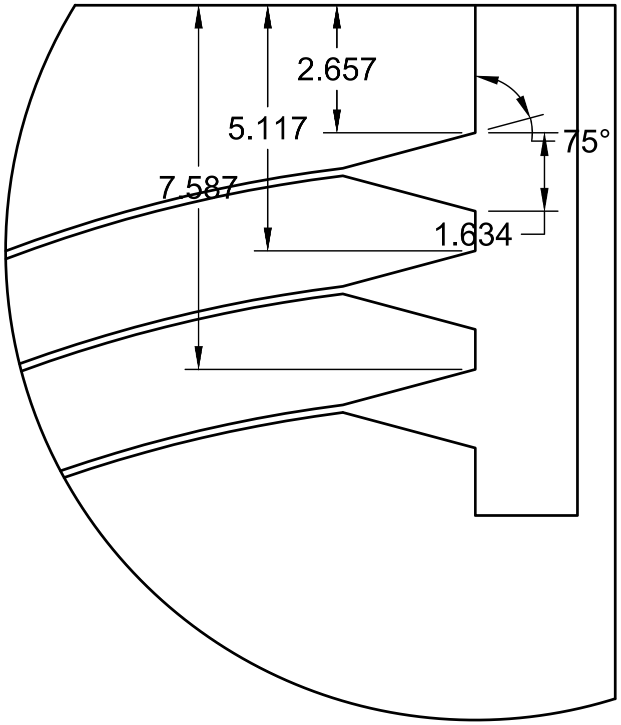


DETAIL B
SCALE 1:4

Front section left

----

Scale: 1/2" = 1'-0" Sheet: 18/20

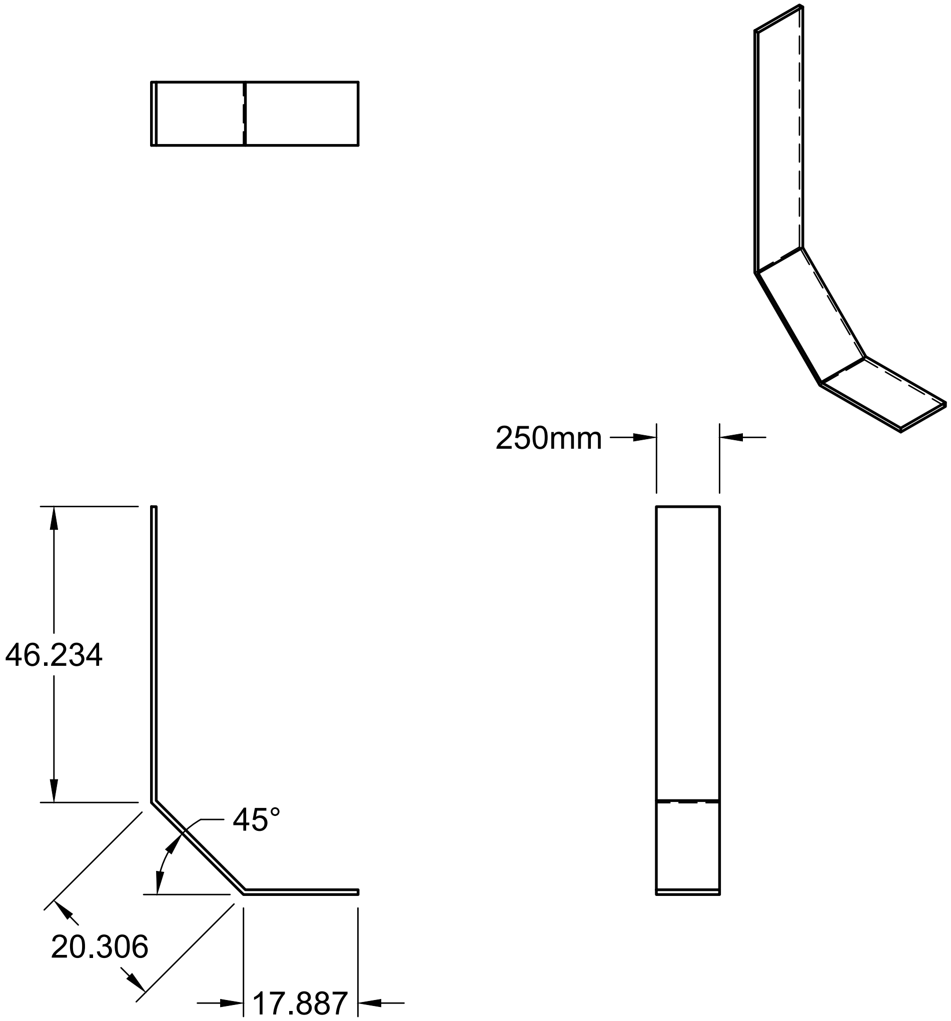


----

----

Scale: 1:30 Sheet: 19/20

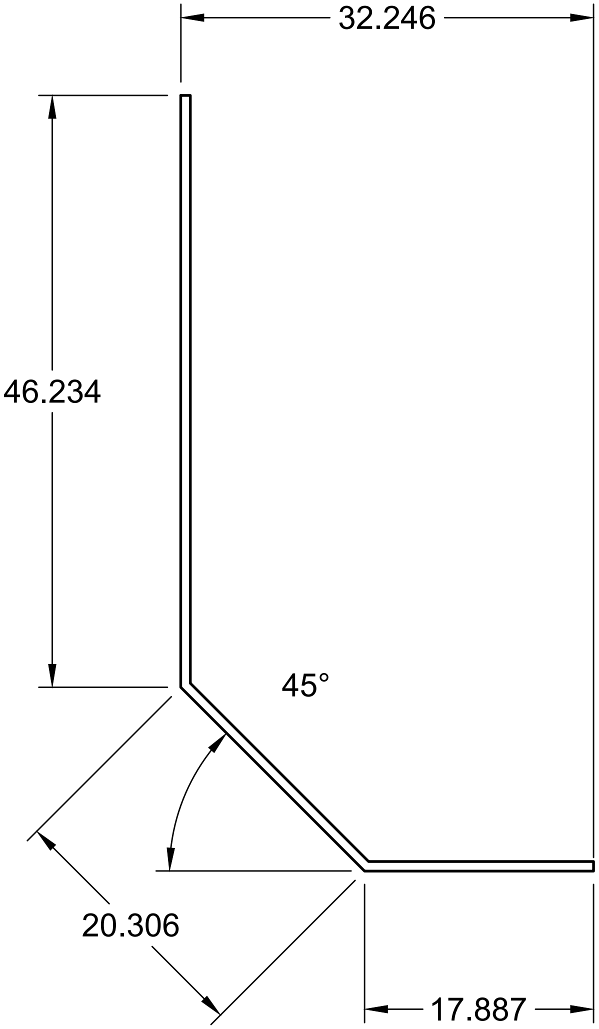


----

----

Scale: 1:15

Sheet: 20/20
