## Supplementary material for "Compact recirculating flow tanks for biological experiments": Design files for both tanks: 3D models (STEP, Fusion 360), drawings (PDF), laser-cutting files (DXF) and 3D-printable parts (STL). See README.: Upper curve piece and curve parts (inches).pdf

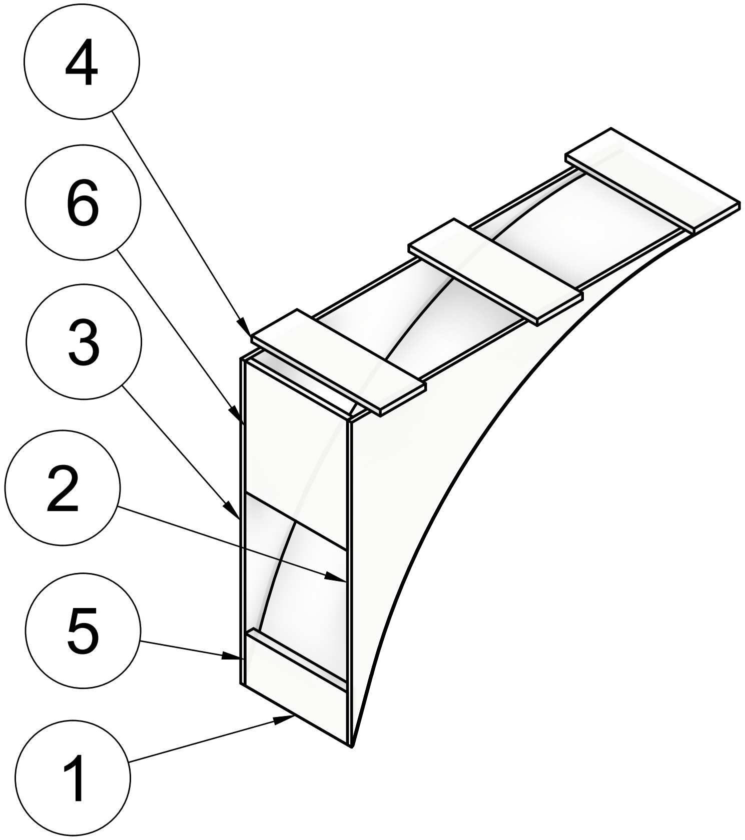


| PARTS LIST | | | |
|---|---|---|---|
| ITEM | QTY | PART NUMBER | MATERIAL |
| 1 | 1 | Curve_3e2d4262-1d90-42c7-8d47-9c63eb7d20f3 | Polycarbonate, Clear |
| 2 | 1 | Curve side_263d8e89-d25b-4189-98aa-ed57624354e3 | Acrylic, Clear |
| 3 | 1 | Curve side (1)_7cb7ffce-df3e-4bf8-92f2-2f991f24713a | Acrylic, Clear |
| 4 | 1 | Curve top pieces_0485d362-c6cd-4236-a3a3-7d80a7b0c563 | Acrylic, Clear |
| 5 | 1 | Curve point_62d65ced-8183-476a-8c93-0a9587f27931 | Acrylic, Clear |
| 6 | 1 | Curve back | Polycarbonate, Clear |

----

1" = 1'-0"    1/10

9/27/24

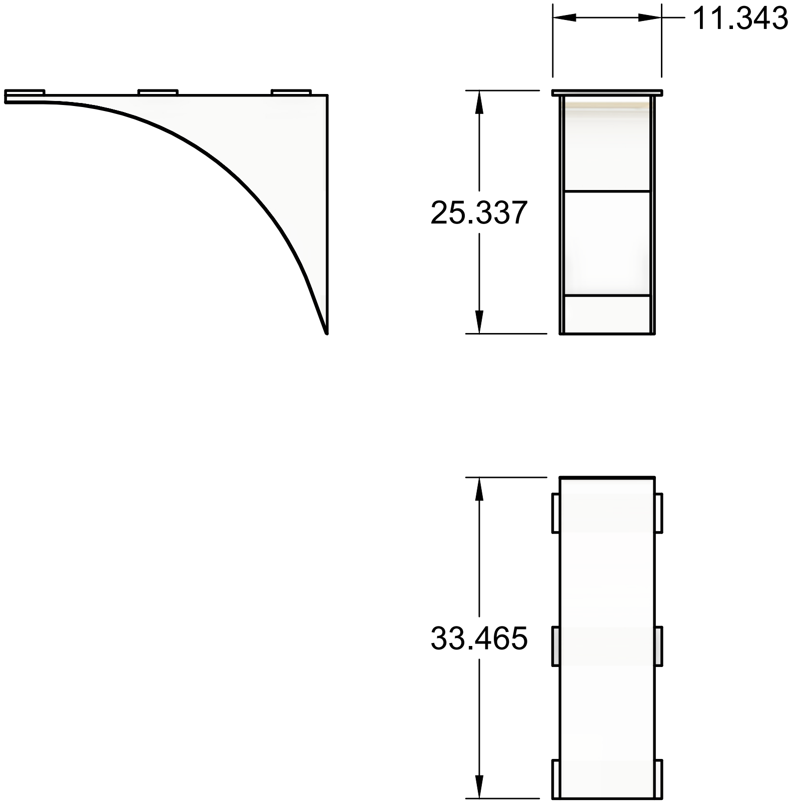


----

1:20

2/10

9/27/24

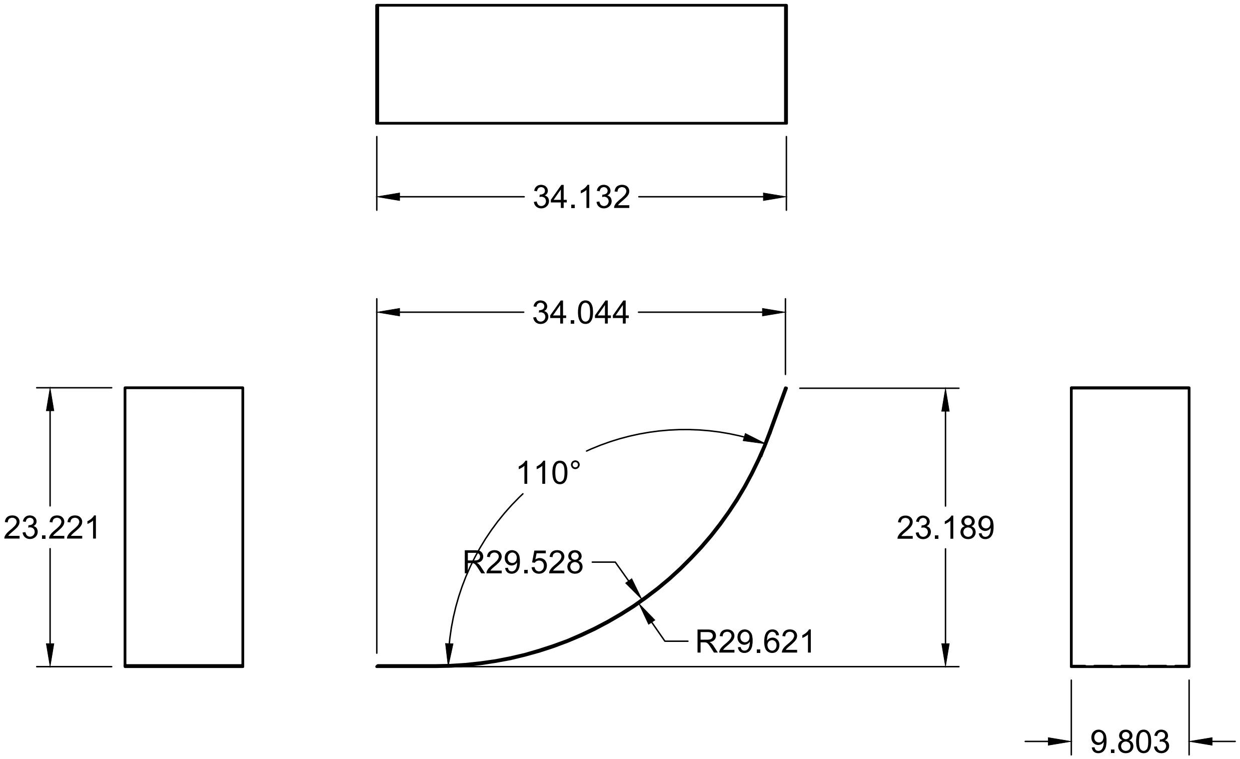


----

1:16



9/27/24

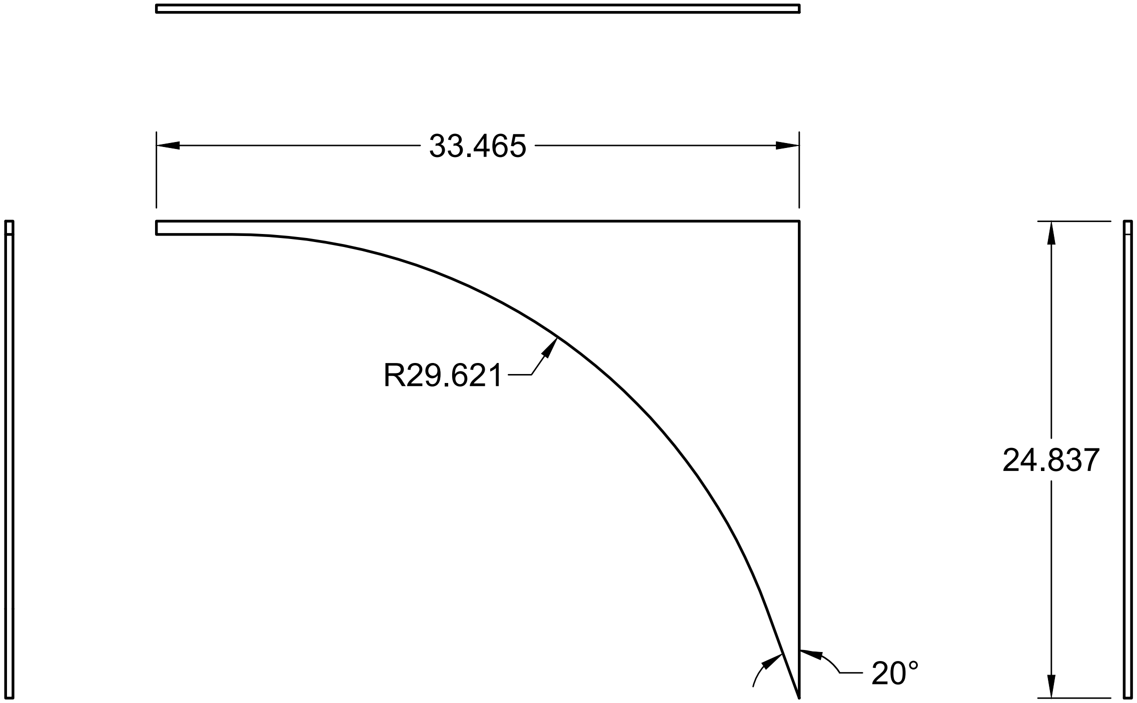


----

1:10 4/10

9/27/24

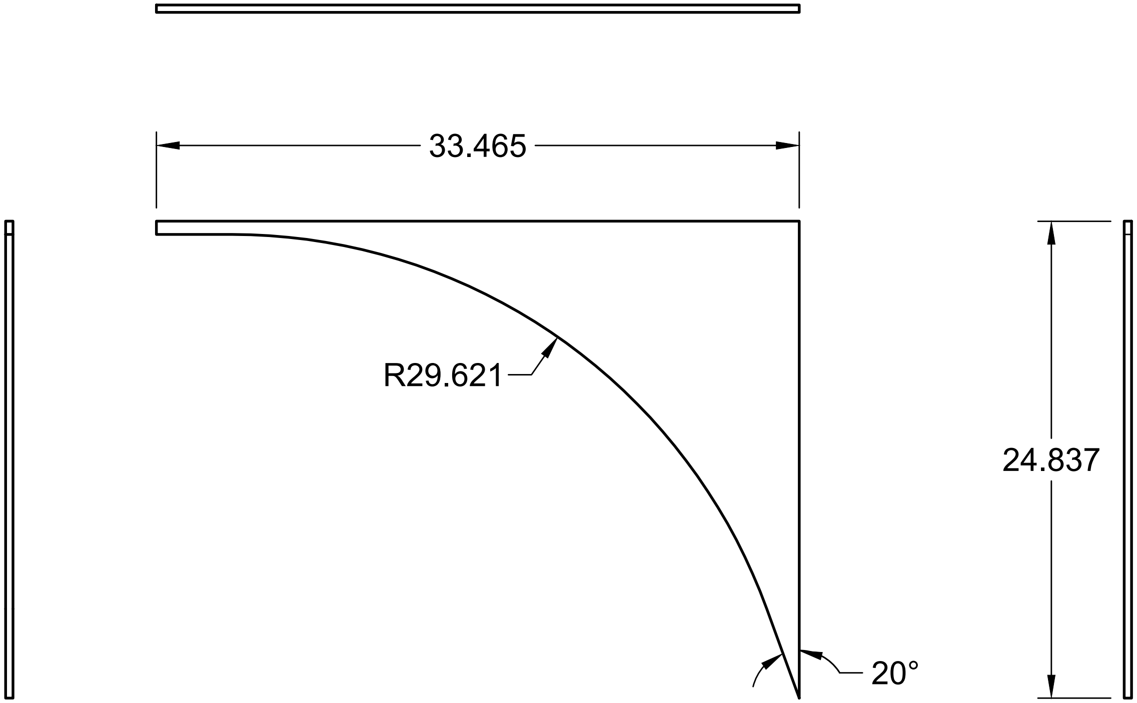


----

1:10 5/10

9/27/24

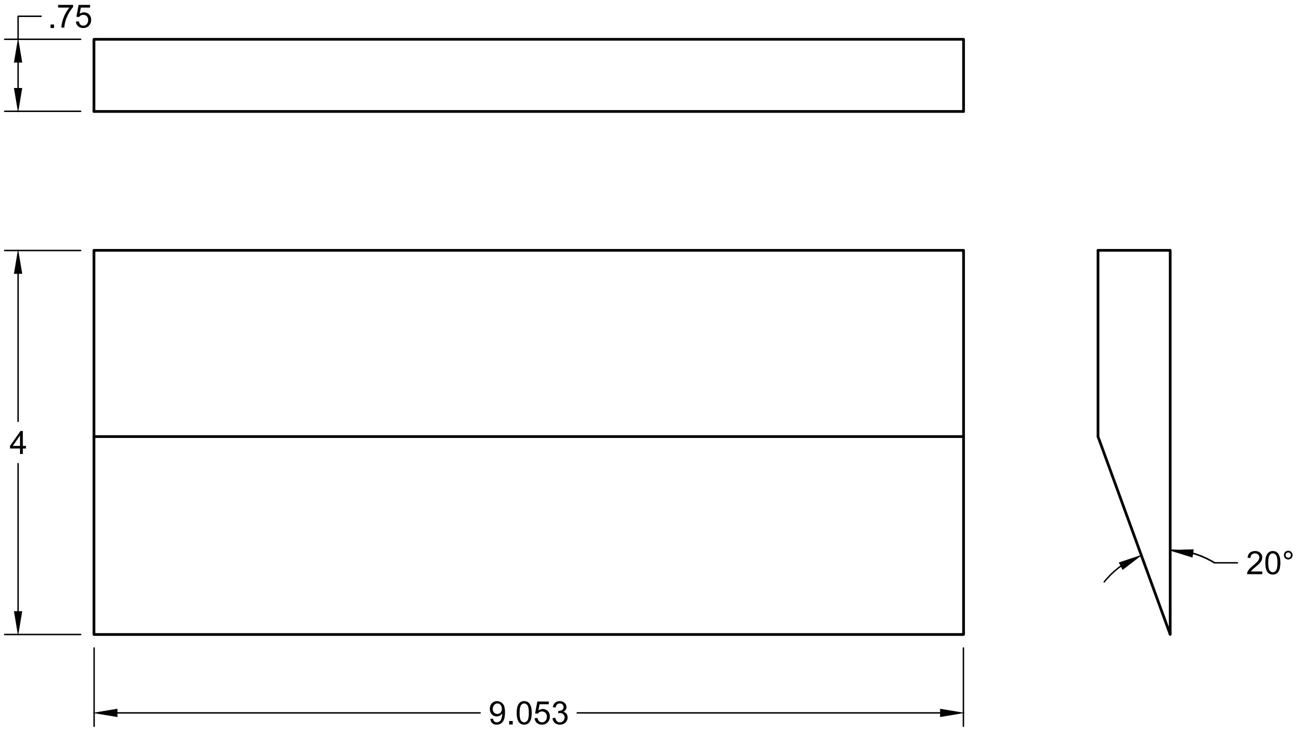


----

1:2

6/10

9/27/24

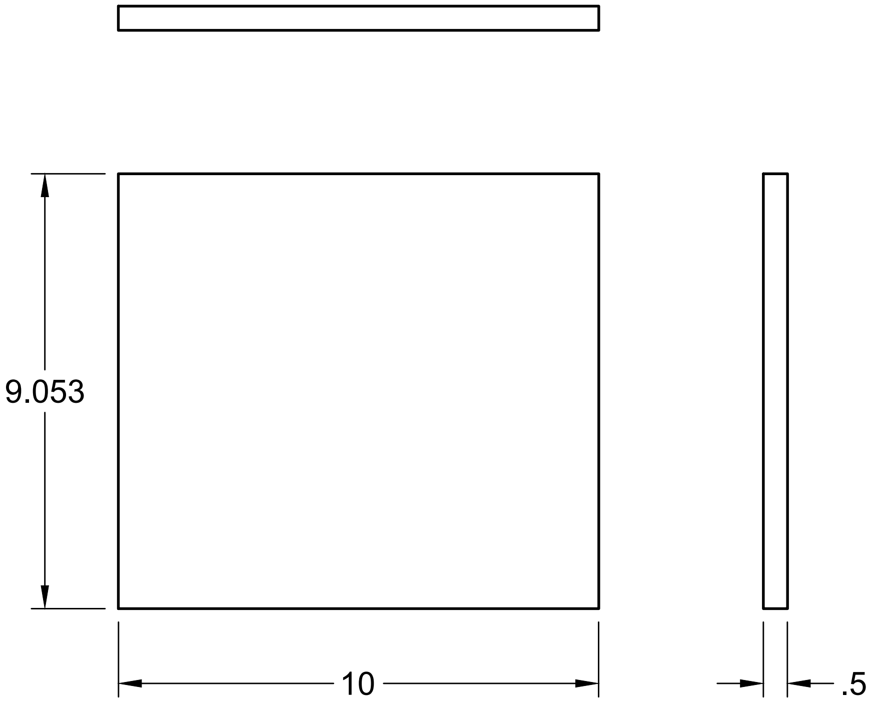


----

1:4

7/10

9/27/24

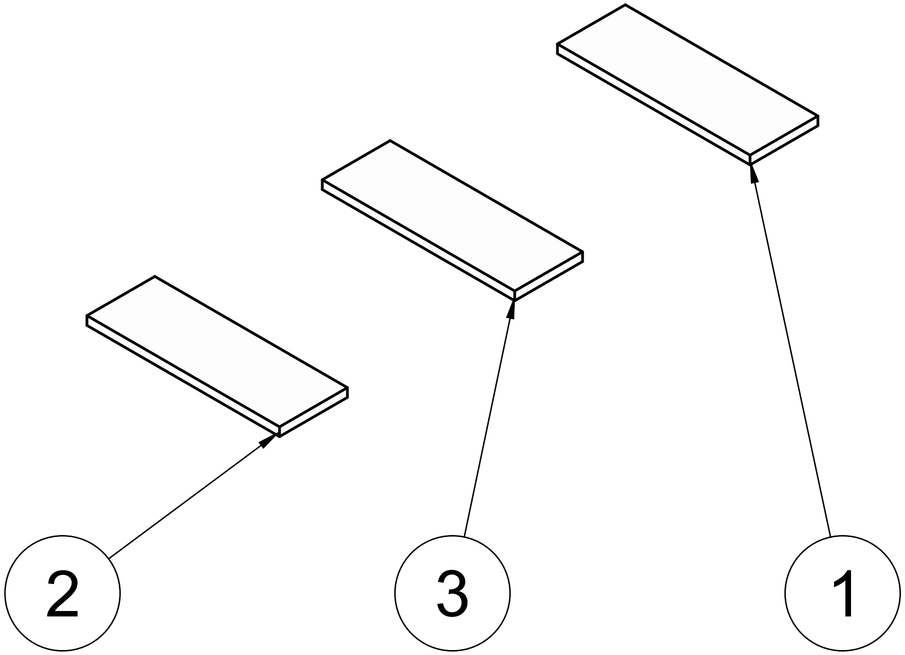


| PARTS LIST | | | |
|---|---|---|---|
| ITEM | QTY | PART NUMBER | MATERIAL |
| 1 | 1 | Curve top piece_9b9abbbe-7d0c-4392-8950-0f3d8b9666c2 | Acrylic, Clear |
| 2 | 1 | Curve top piece (1)_1a76432a-daee-48b0-b96b-98bffe289766 | Acrylic, Clear |
| 3 | 1 | Curve top piece (2)_9b64b974-8d7c-4399-870a-b79c5297d00d | Acrylic, Clear |

----

1:8



9/27/24

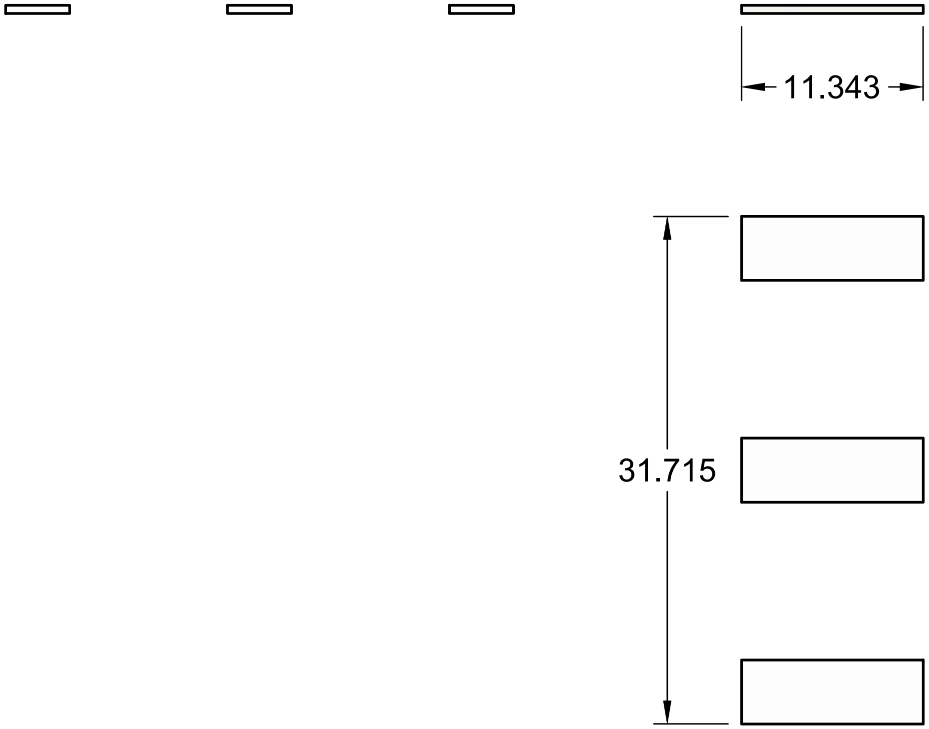


----

1" = 1'-0"    9/10

9/27/24

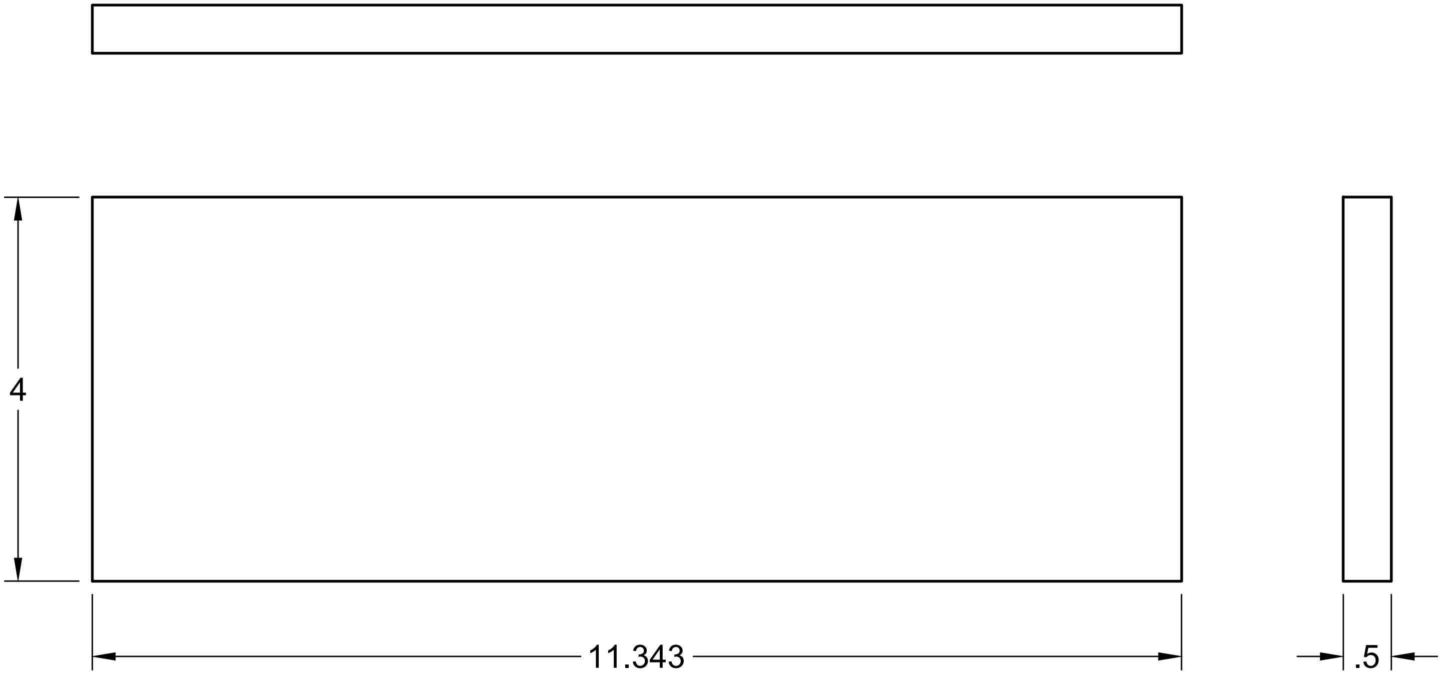


Curve top piece

1:2 10/10

9/27/24
