## Supplementary material for "Compact recirculating flow tanks for biological experiments": Design files for both tanks: 3D models (STEP, Fusion 360), drawings (PDF), laser-cutting files (DXF) and 3D-printable parts (STL). See README.: Working section drawing.pdf

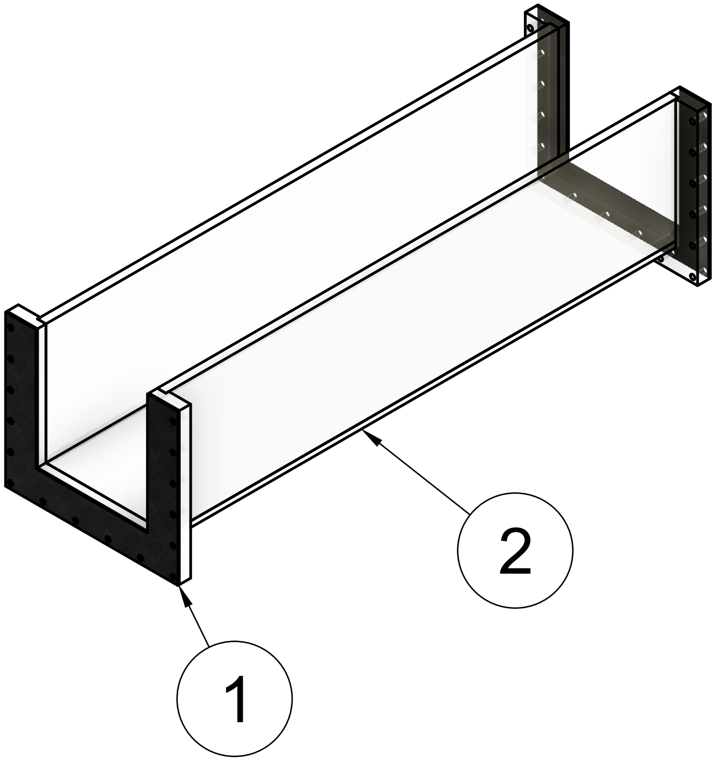


| PARTS LIST | | | |
| --- | --- | --- | --- |
| ITEM | QTY | PART NUMBER | MATERIAL |
| 1 | 2 | Working section flange | ---- |
| 2 | 1 | Working section box_9dec07ff-ba24-4343-8dee-1b60feba2aa4 | Acrylic, Clear |

Working section

\----

Scale: 1" = 1'-0" Sheet: 1/11

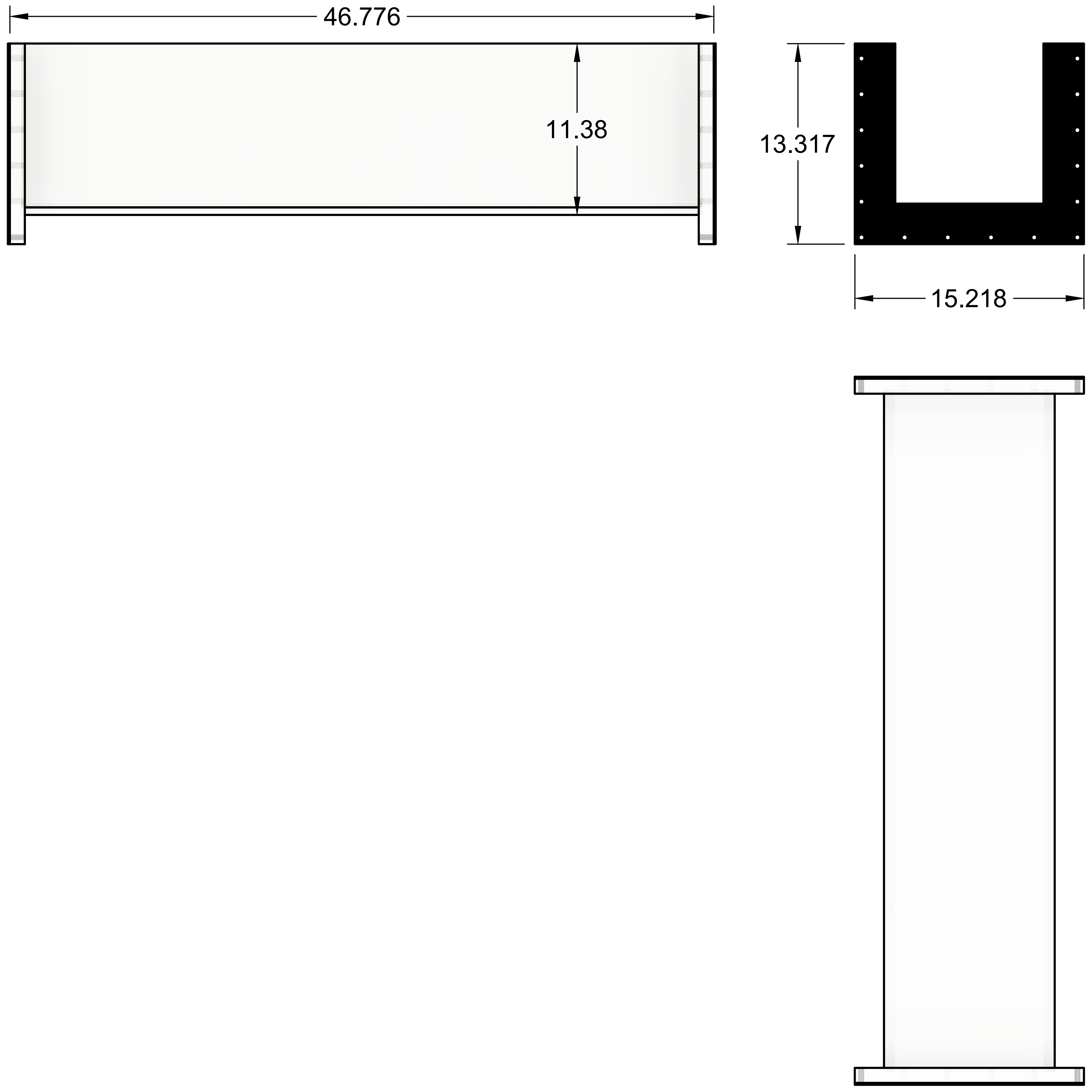


Working section

----

Scale: 1:10  Sheet: 2/11

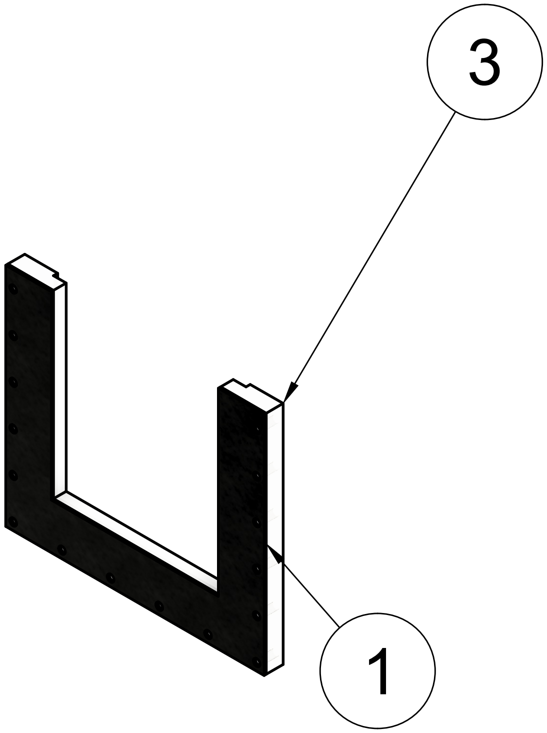


| PARTS LIST | | | |
| --- | --- | --- | --- |
| ITEM | QTY | PART NUMBER | MATERIAL |
| 1 | 1 | Gasket_0cb03d2a-bff6-4642-8b10-f0790d3f7d76 | Rubber, Black |
| 3 | 1 | Working section flange (1) | Acrylic, Clear |

### Working section flange

----

Scale: 1:8

Sheet: 3/11

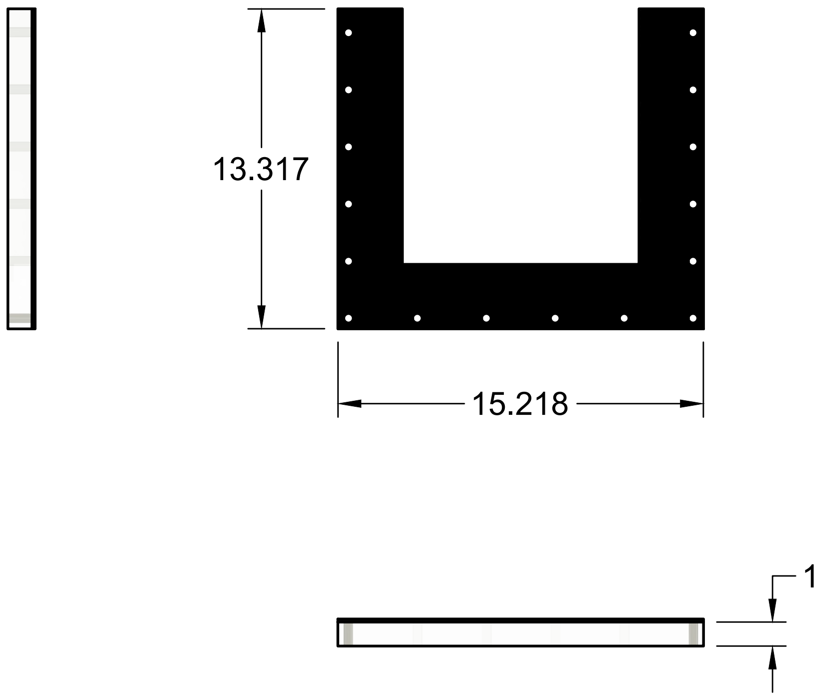


### Working section flange

----

Scale: 1:8

Sheet: 4/11

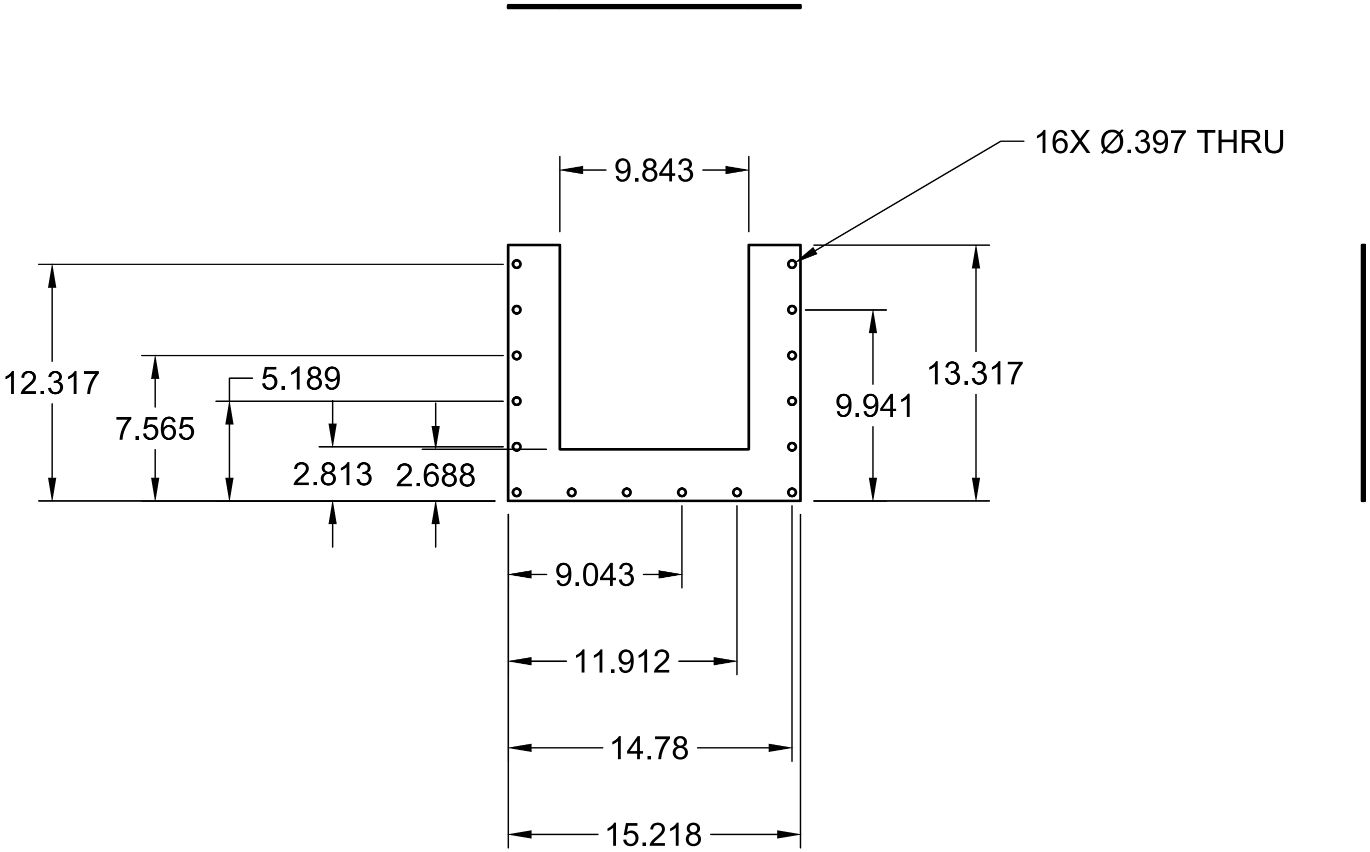


### Gasket

----

Scale: 1:10 Sheet: 5/11

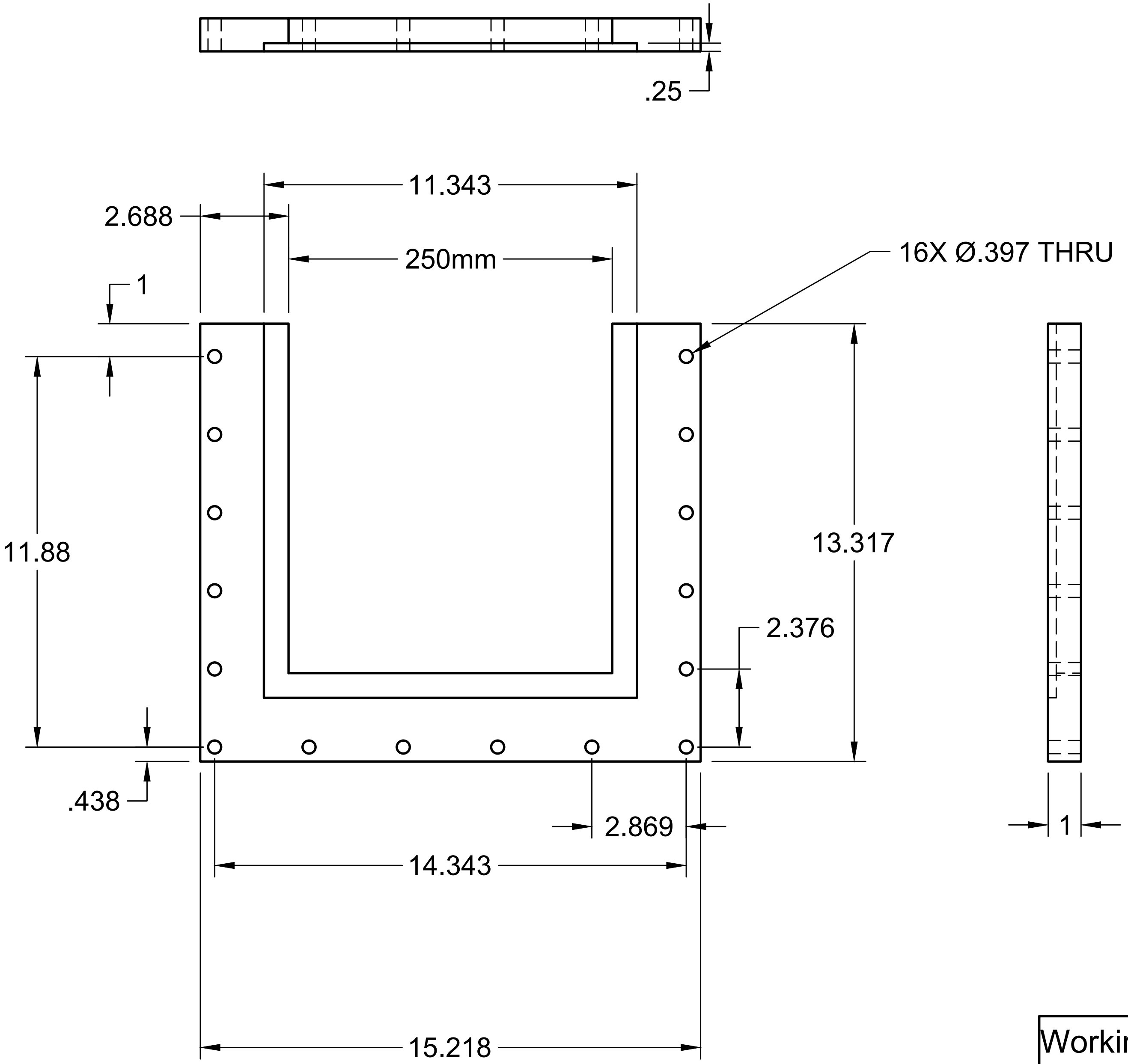


### Working section flange (1)

----

Scale: 1" = 1'-0" Sheet: 6/11

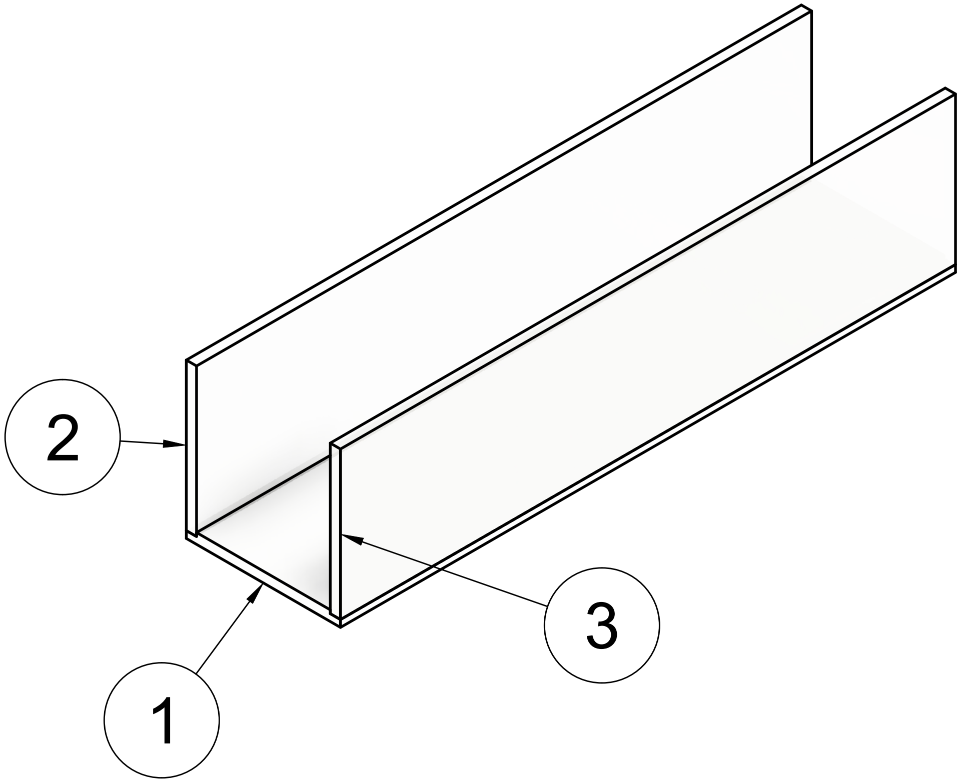


| PARTS LIST | | | |
|---|---|---|---|
| ITEM | QTY | PART NUMBER | MATERIAL |
| 1 | 1 | Working section bottom_f051a176-4b1f-4b76-aa96-80663e6da6db | Acrylic, Clear |
| 2 | 1 | Working section left_40455e76-b60b-4152-9b79-f1c62998ef6a | Acrylic, Clear |
| 3 | 1 | Working section right_18021c9b-0431-45ff-8831-0c258842e030 | Acrylic, Clear |

Working section box

----

Scale: 1:10  Sheet: 7/11

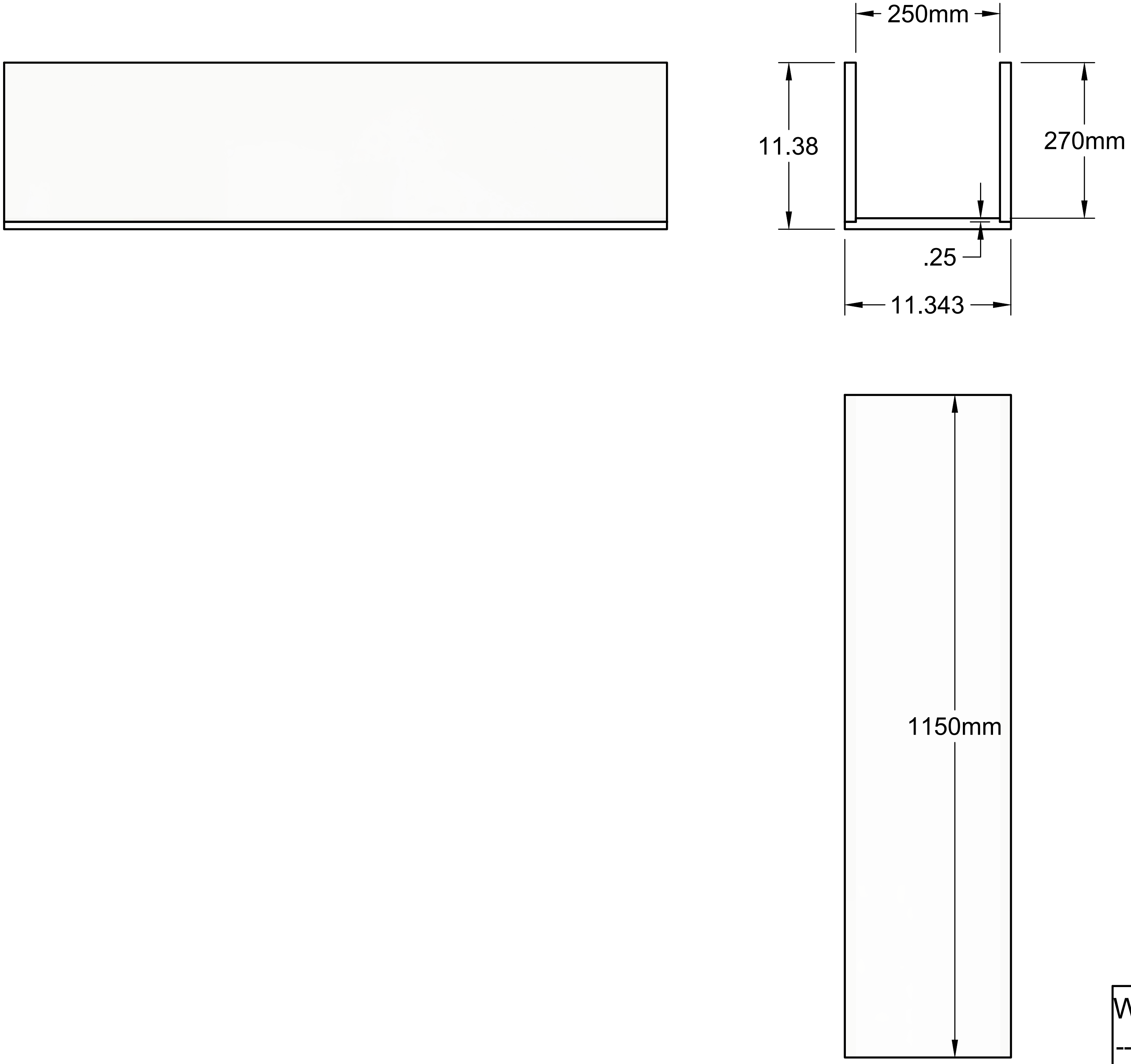


Working section box

----

Scale: 1:20 Sheet: 8/11

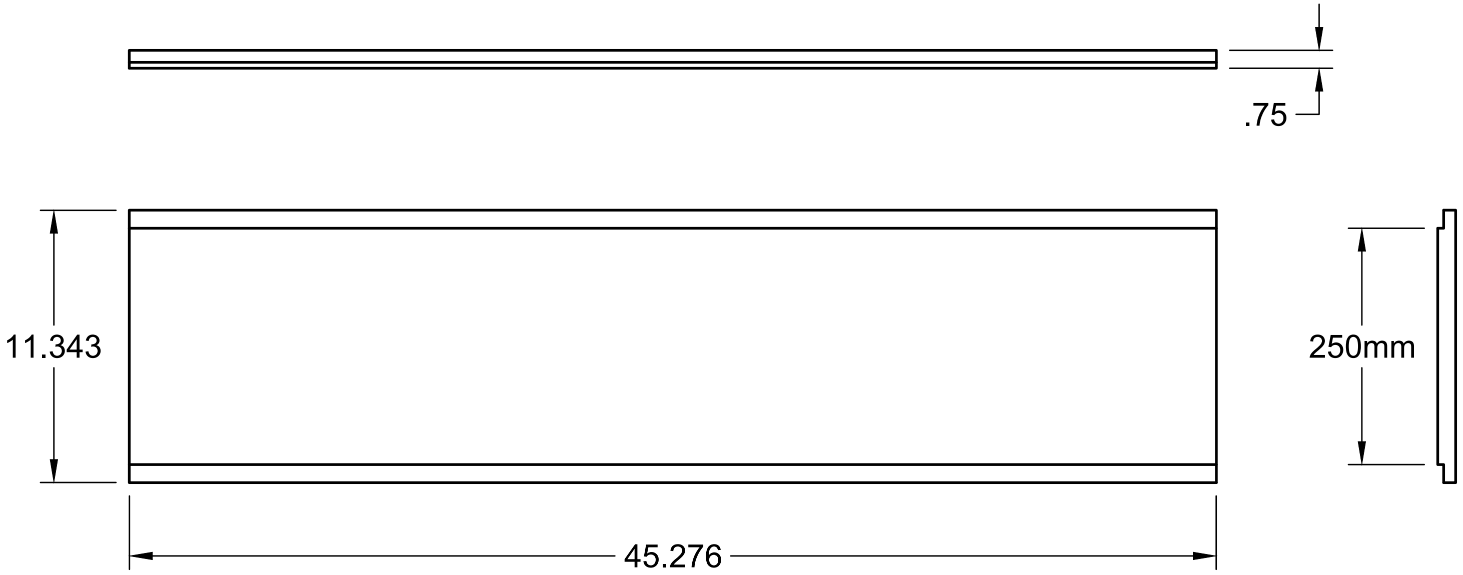


Working section bottom

----

Scale: 1:8 Sheet: 9/11

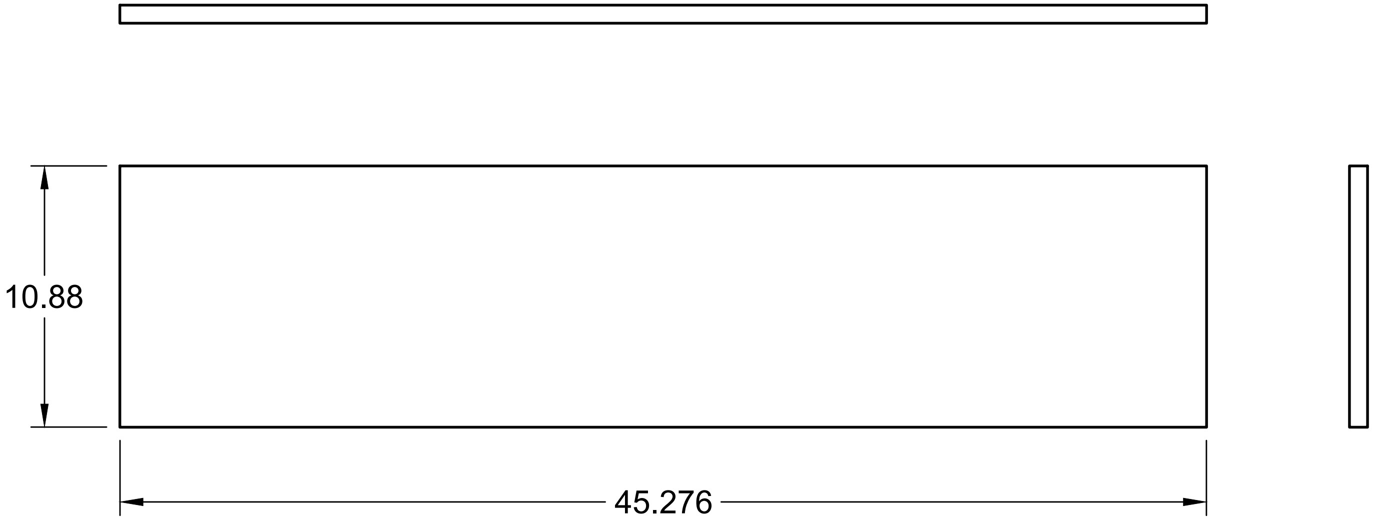


Working section left

----

Scale: 1:8

Sheet: 10/11

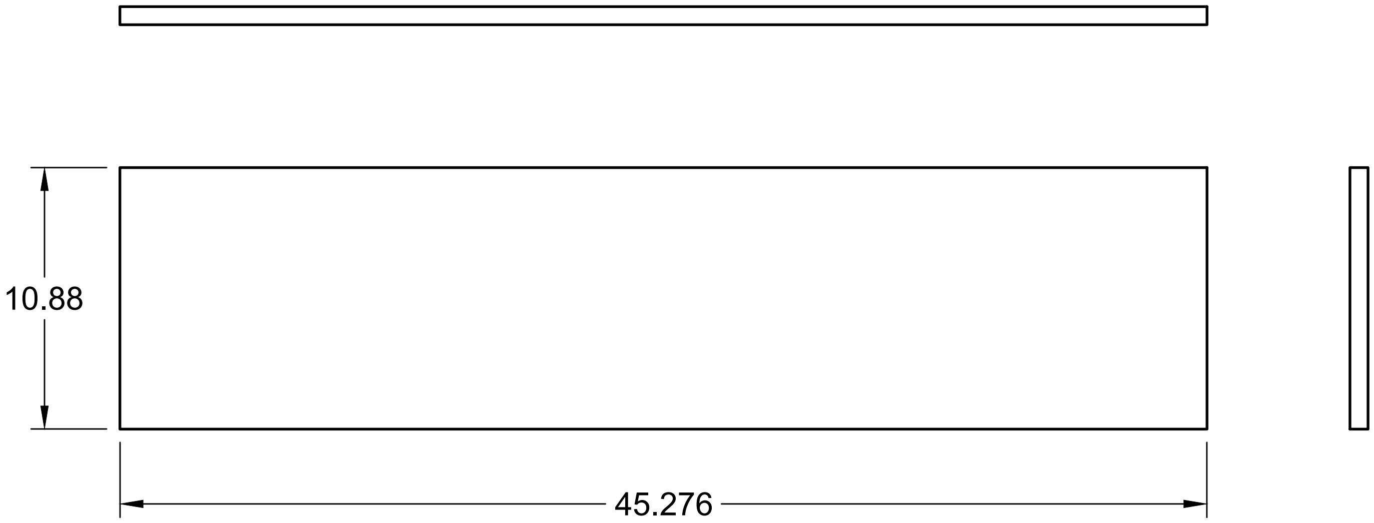


### Working section right

----

Scale: 1:8

Sheet: 11/11
