## Supplementary material for "Compact recirculating flow tanks for biological experiments": Design files for both tanks: 3D models (STEP, Fusion 360), drawings (PDF), laser-cutting files (DXF) and 3D-printable parts (STL). See README.: Mini tank overview drawing.pdf

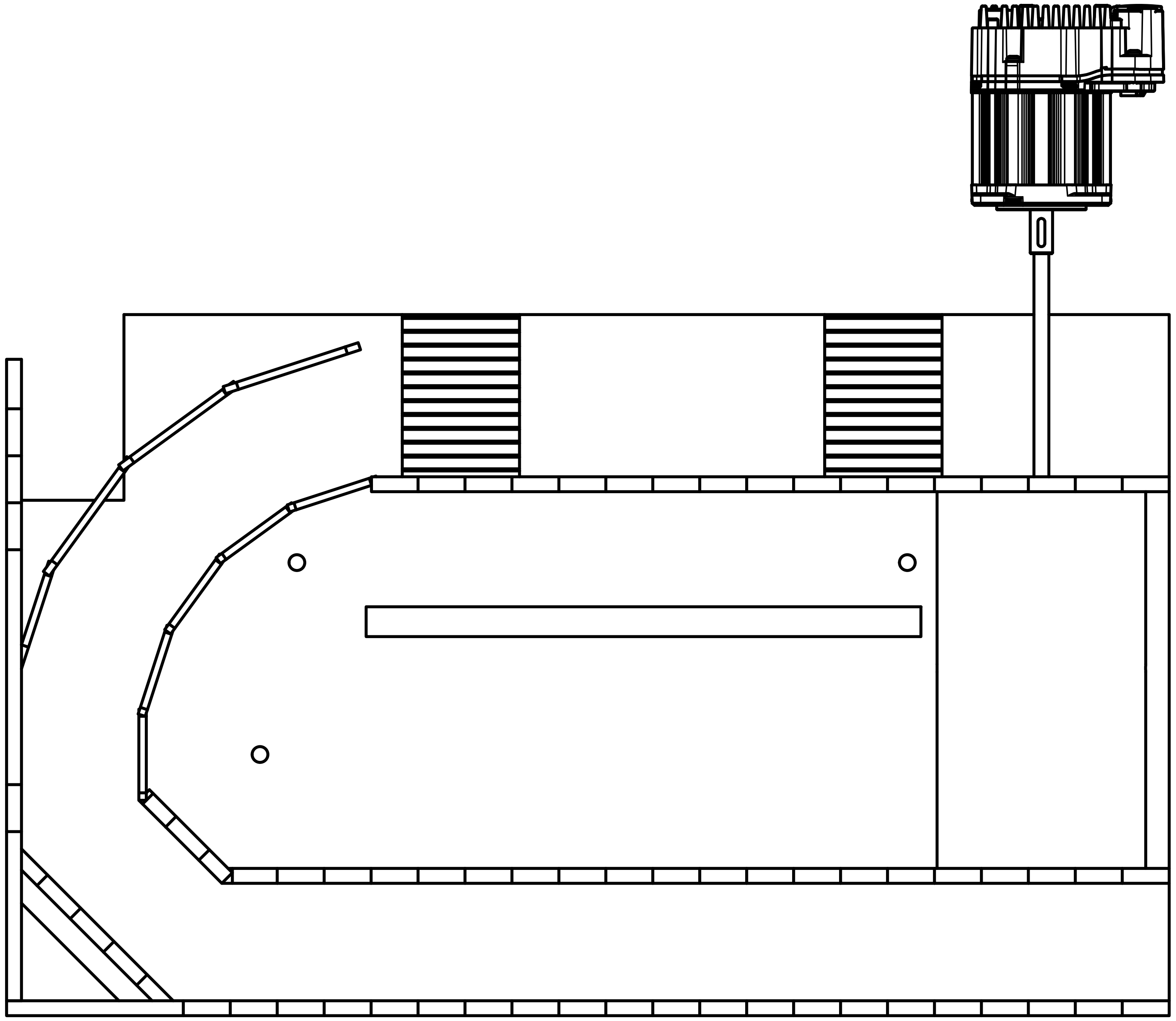

| | | | |
|---|---|---|---|
| Dept. | Technical reference | Created by<br>Naman Daga 11/15/26 | Approved by |
| | | Document type | Document status |
| | | Title<br>Mini flow tank R2 | DWG No. |
| | | | Rev. |
| | | | Date of issue |
| | | | Sheet<br>1/1 |
