## Supplementary material for "Compact recirculating flow tanks for biological experiments": Design files for both tanks: 3D models (STEP, Fusion 360), drawings (PDF), laser-cutting files (DXF) and 3D-printable parts (STL). See README.: Mini tank part drawings.pdf

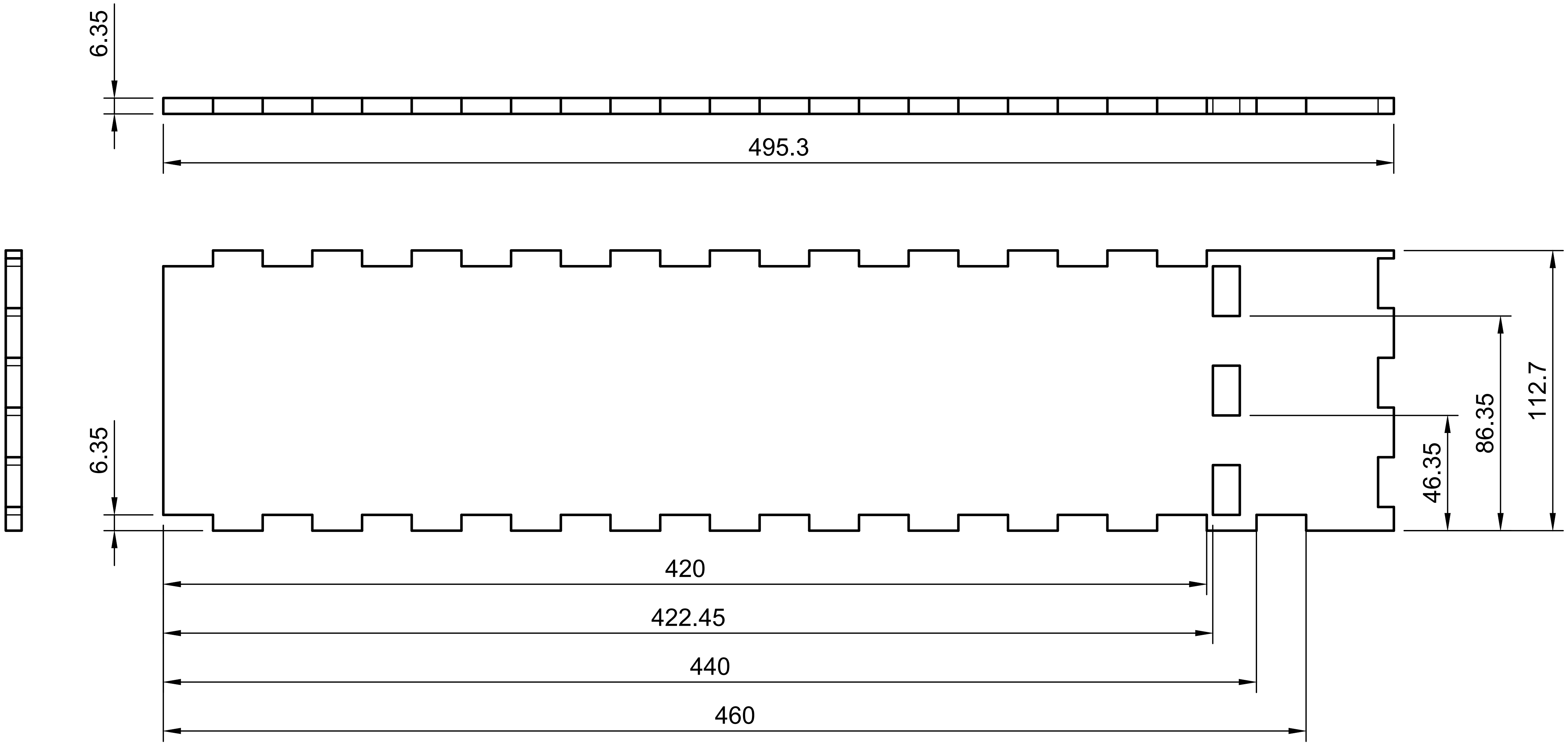




| | | | |
|---|---|---|---|
| Dept. | Technical reference | Created by<br>Naman Daga 11/15/26 | Approved by |
| | | Document type | Document status |
| | | Title<br>Mini flow tank R2 | DWG No. |
| | | | Rev. / Date of issue / Sheet<br>1/13 |

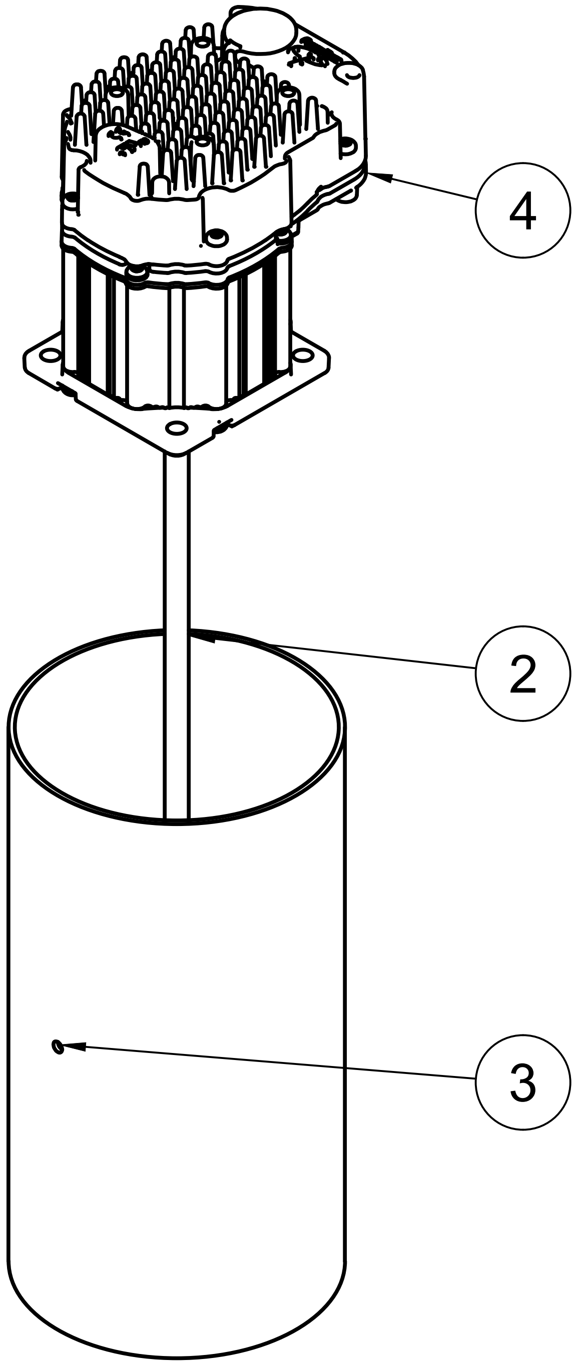


| Parts List | | | |
| --- | --- | --- | --- |
| Item | Qty | Part Number | Material |
| 1 | 1 | Small propeller | Steel |
| 2 | 1 | Shaft | Plastic |
| 3 | 1 | Shaft mount | Acrylic, Clear |
| 4 | 1 | 2026-08-27-15-09-37-963 | Steel |

| | | | |
| --- | --- | --- | --- |
| Dept. | Technical reference | Created by<br>Naman Daga 11/15/26 | Approved by |
| | | Document type | Document status |
| | | Title<br>Mini flow tank R2 | DWG No. |
| | | | Rev. |
| | | | Date of issue |
| | | | Sheet<br>2/13 |



A B C D E F


A B C D E F



1 2 3 4 5 6 7 8

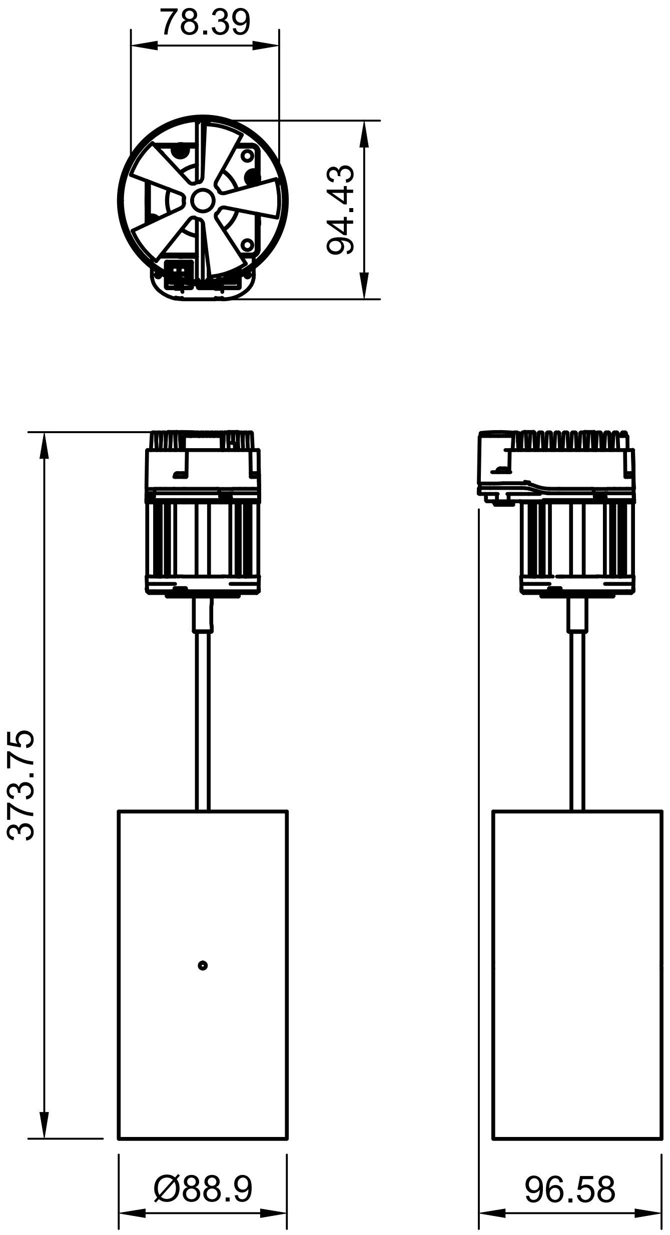


<table>
<tr><td>Dept.</td><td>Technical reference</td><td>Created by<br>Naman Daga 11/15/26</td><td colspan="3">Approved by</td></tr>
<tr><td colspan="2" rowspan="3"></td><td>Document type</td><td colspan="3">Document status</td></tr>
<tr><td rowspan="2">Title<br>Mini flow tank R2</td><td colspan="3">DWG No.</td></tr>
<tr><td>Rev.</td><td>Date of issue</td><td>Sheet<br>3/13</td></tr>
</table>




1 2 3 4 5 6 7 8
A B C D E F

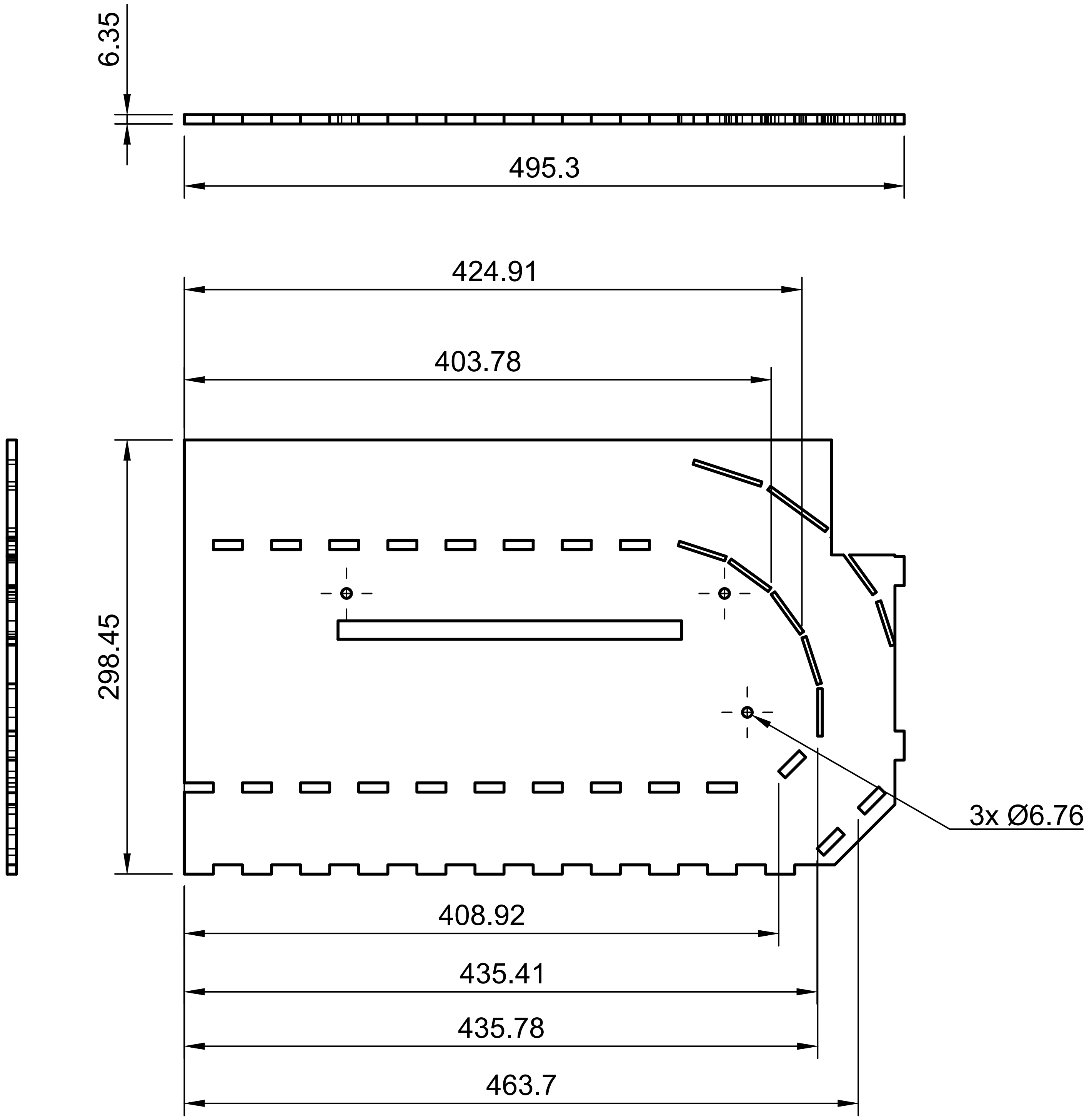


| | | | |
|---|---|---|---|
| Dept. | Technical reference | Created by<br>Naman Daga 11/15/26 | Approved by |
| | | Document type | Document status |
| | | Title<br>Mini flow tank R2 | DWG No. |
| | | | Rev. |
| | | | Date of issue |
| | | | Sheet<br>4/13 |



A B C D E F


A B C D E F



1 2 3 4 5 6 7 8

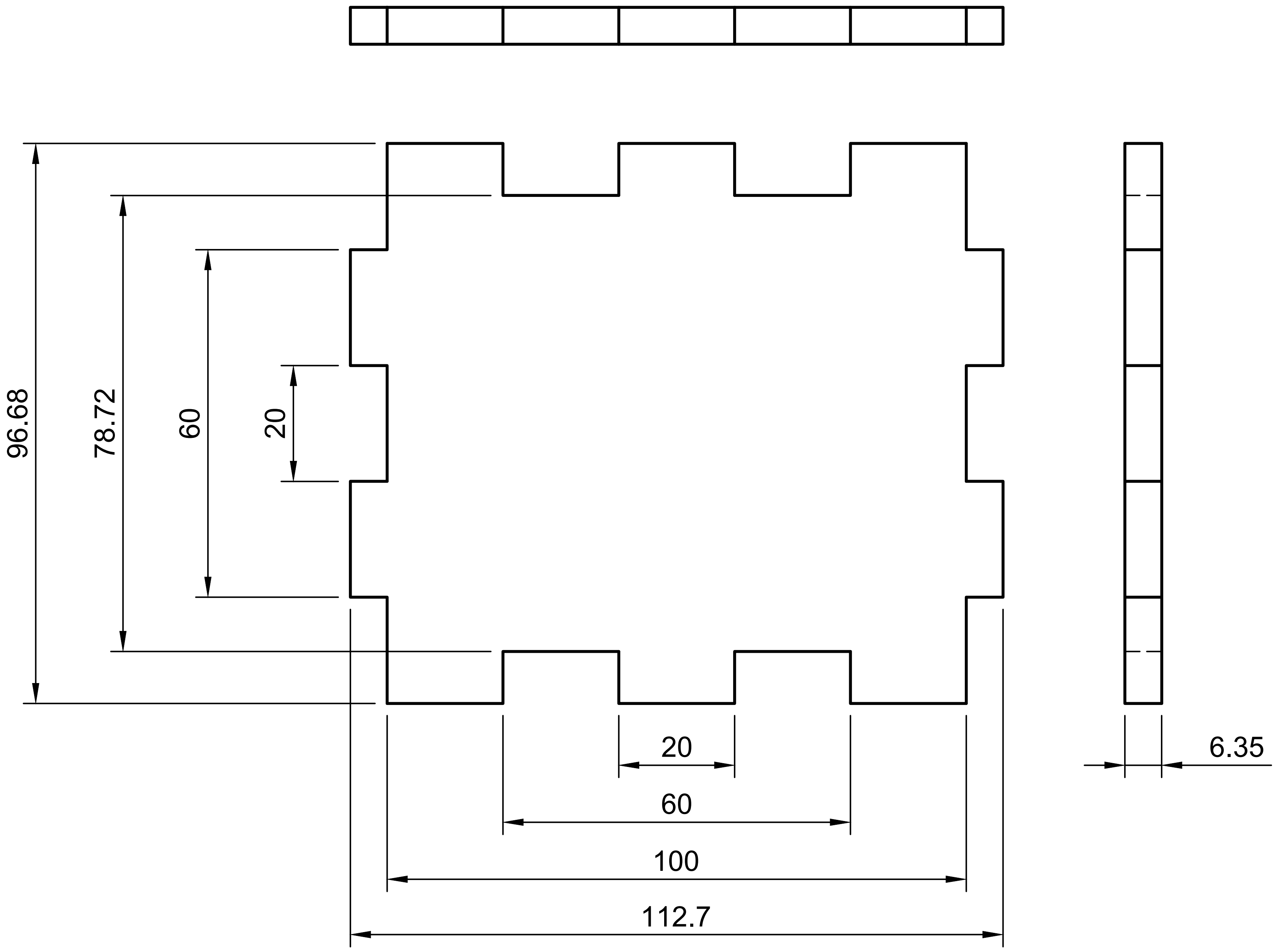


| | | | |
|---|---|---|---|
| Dept. | Technical reference | Created by<br>Naman Daga 11/15/26 | Approved by |
| | | Document type | Document status |
| | | Title<br>Mini flow tank R2 | DWG No. |
| | | | Rev. |
| | | | Date of issue |
| | | | Sheet<br>5/13 |




A B C D E F



A B C D E F



1 2 3 4 5 6 7 8

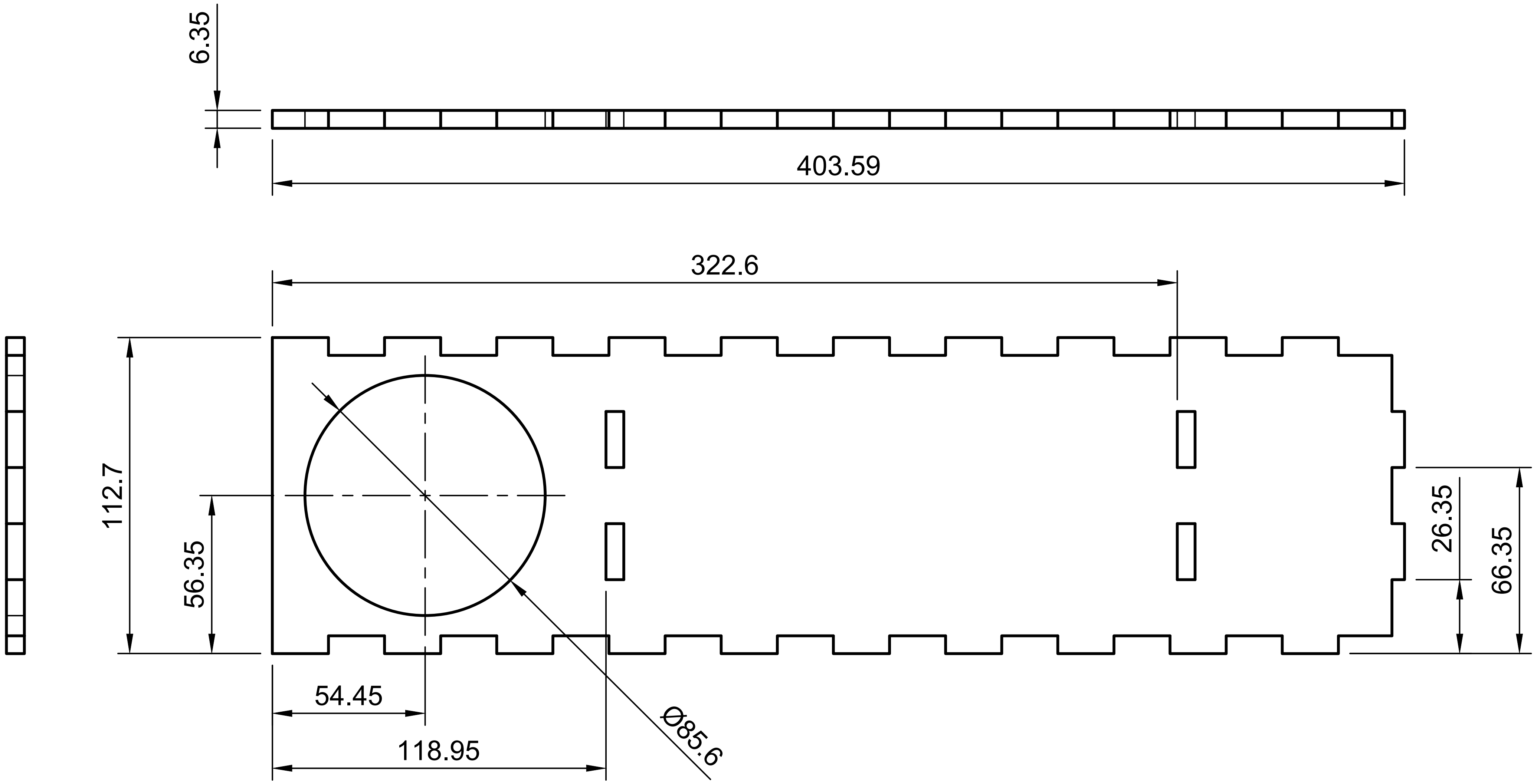


<table>
<tr><td>Dept.</td><td>Technical reference</td><td>Created by<br>Naman Daga 11/15/26</td><td colspan="3">Approved by</td></tr>
<tr><td colspan="2" rowspan="3"></td><td>Document type</td><td colspan="3">Document status</td></tr>
<tr><td rowspan="2">Title<br>Mini flow tank R2</td><td colspan="3">DWG No.</td></tr>
<tr><td>Rev.</td><td>Date of issue</td><td>Sheet<br>6/13</td></tr>
</table>



A B C D E F


A B C D E F



1 2 3 4 5 6 7 8

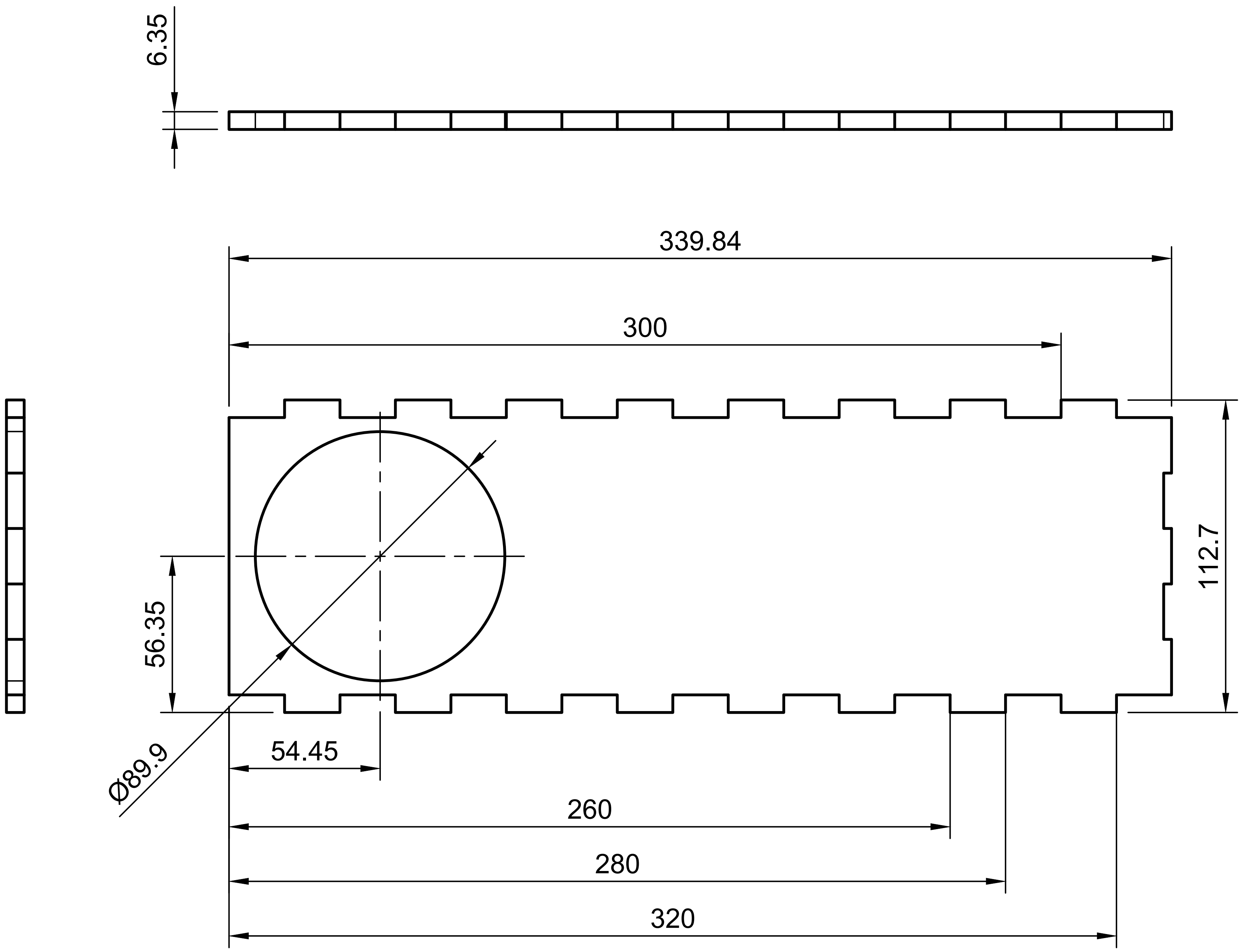


<table>
<tr><td>Dept.</td><td>Technical reference</td><td>Created by<br>Naman Daga 11/15/26</td><td colspan="3">Approved by</td></tr>
<tr><td colspan="2" rowspan="3"></td><td>Document type</td><td colspan="3">Document status</td></tr>
<tr><td rowspan="2">Title<br>Mini flow tank R2</td><td colspan="3">DWG No.</td></tr>
<tr><td>Rev.</td><td>Date of issue</td><td>Sheet<br>7/13</td></tr>
</table>




1 2 3 4 5 6 7 8
A B C D E F

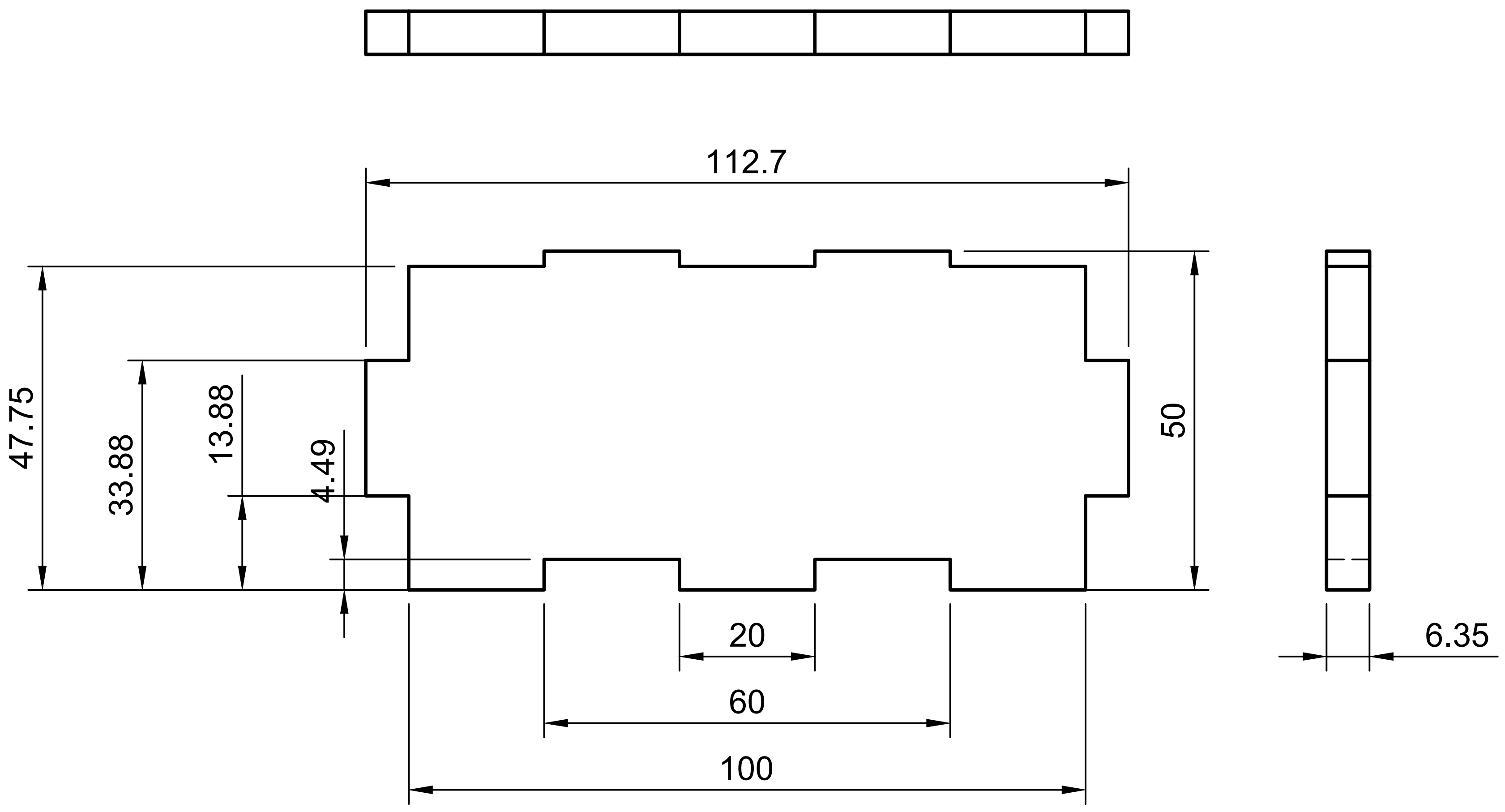




| | | | |
|---|---|---|---|
| Dept. | Technical reference | Created by<br>Naman Daga 11/15/26 | Approved by |
| | | Document type | Document status |
| | | Title<br>Mini flow tank R2 | DWG No. |
| | | | Rev. |
| | | | Date of issue |
| | | | Sheet<br>8/13 |

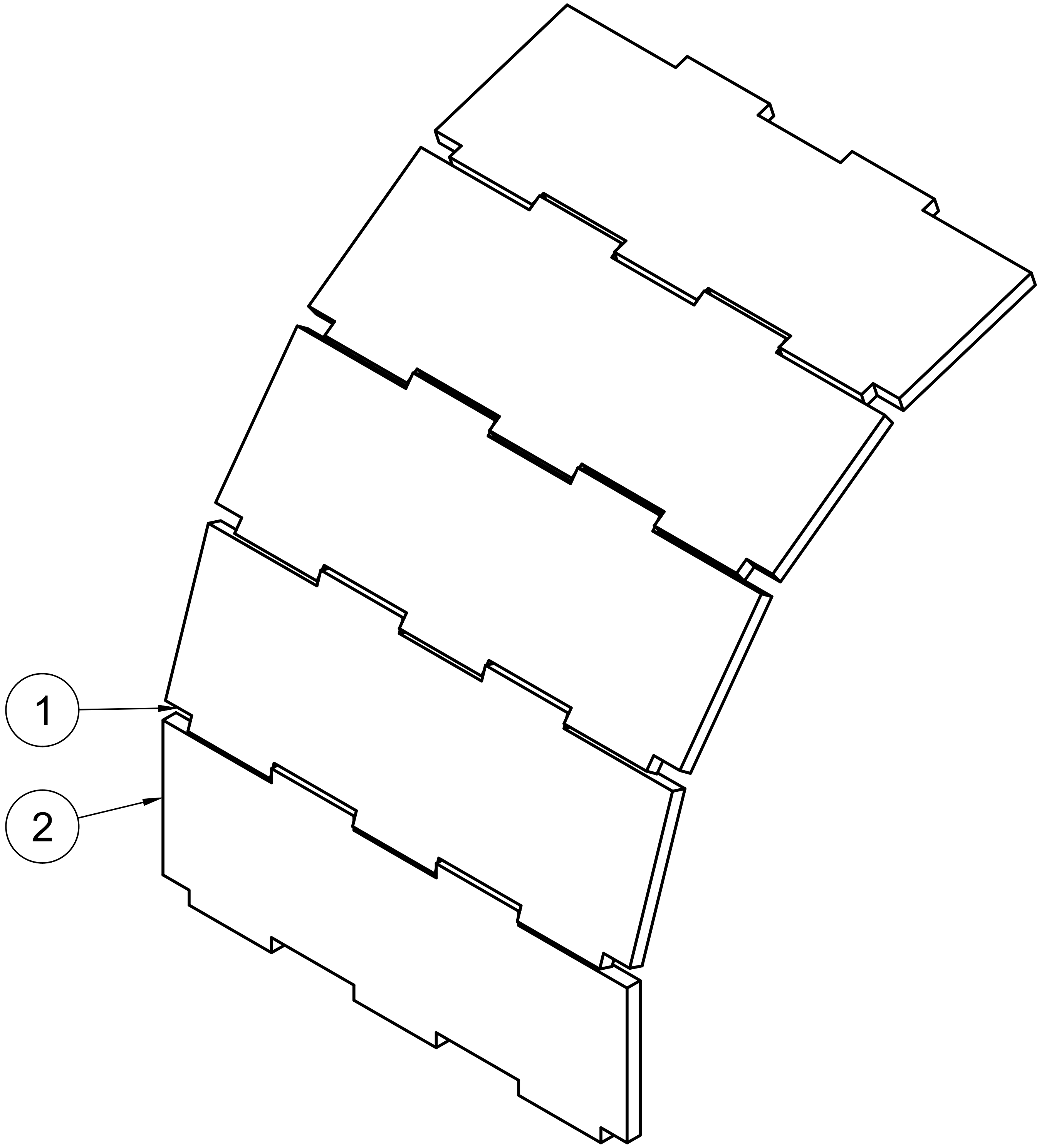


**Parts List**

| Item | Qty | Part Number | Material |
| --- | --- | --- | --- |
| 1 | 4 | Middle curve | Acrylic, Clear |
| 2 | 1 | Bottom curve | Acrylic, Clear |

| | |
| --- | --- |
| Dept. | |
| Technical reference | |
| Created by | Naman Daga 11/15/26 |
| Approved by | |
| Document type | |
| Document status | |
| Title | Mini flow tank R2 |
| DWG No. | |
| Rev. | |
| Date of issue | |
| Sheet | 9/13 |



A B C D E F


A B C D E F



1 2 3 4 5 6 7 8

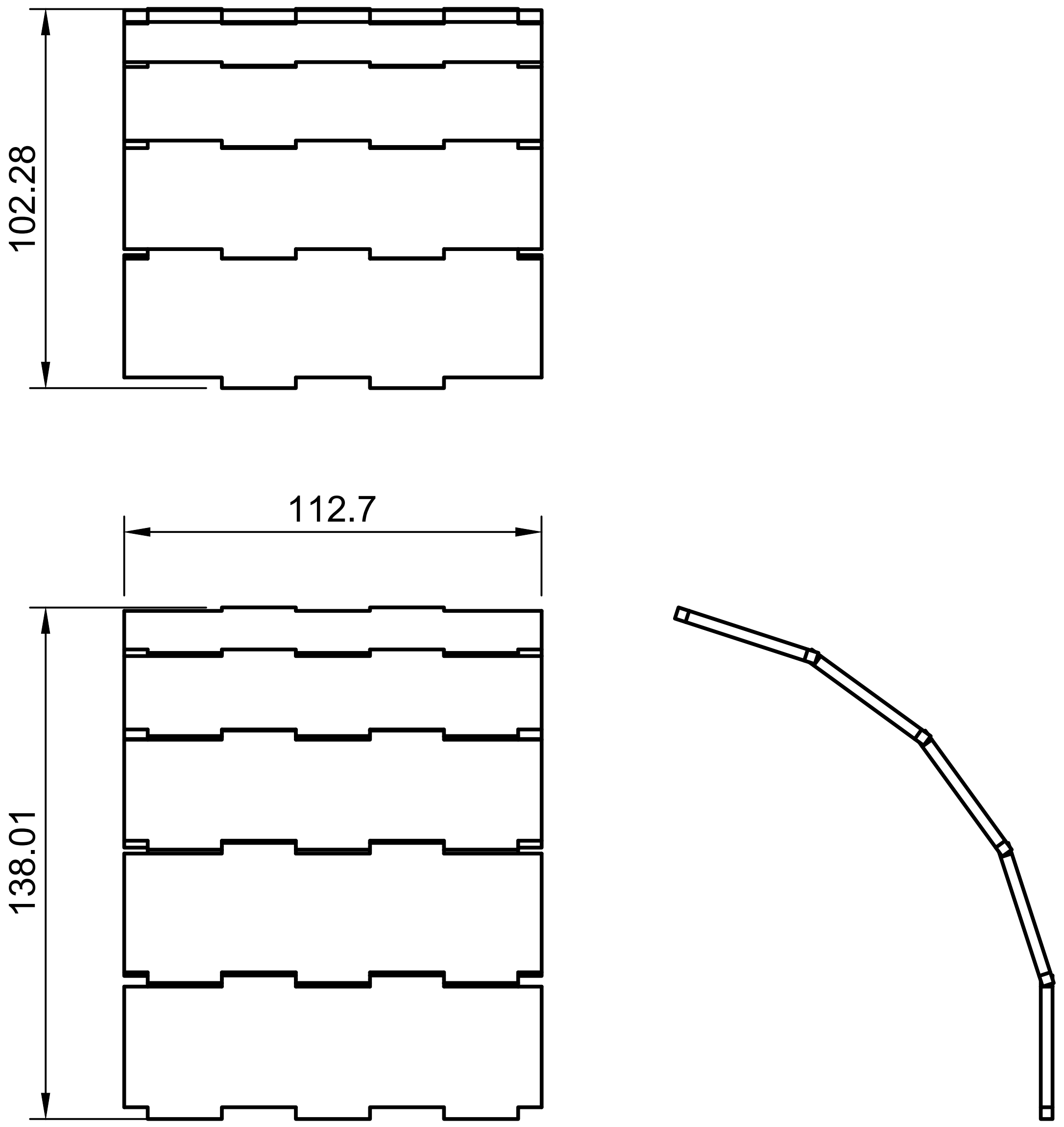


| | | | |
| --- | --- | --- | --- |
| Dept. | Technical reference | Created by<br>Naman Daga 11/15/26 | Approved by |
| | | Document type | Document status |
| | | Title<br>Mini flow tank R2 | DWG No. |
| | | | Rev. |
| | | | Date of issue |
| | | | Sheet<br>10/13 |

| Parts List | | | |
|---|---|---|---|
| Item | Qty | Part Number | Material |
| 1 | 3 | Outer curve middle | Acrylic, Clear |
| 2 | 1 | Outer curve bottom | Acrylic, Clear |

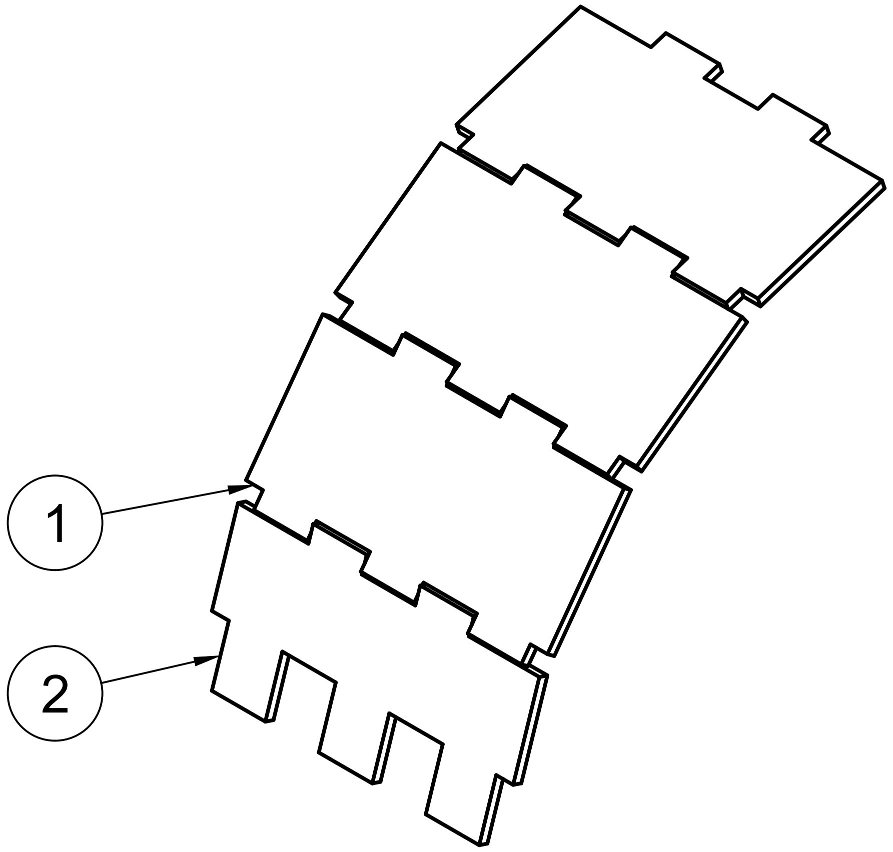


| | | | |
|---|---|---|---|
| Dept. | Technical reference | Created by<br>Naman Daga 11/15/26 | Approved by |
| | | Document type | Document status |
| | | Title<br>Mini flow tank R2 | DWG No. |
| | | | Rev. |
| | | | Date of issue |
| | | | Sheet<br>11/13 |

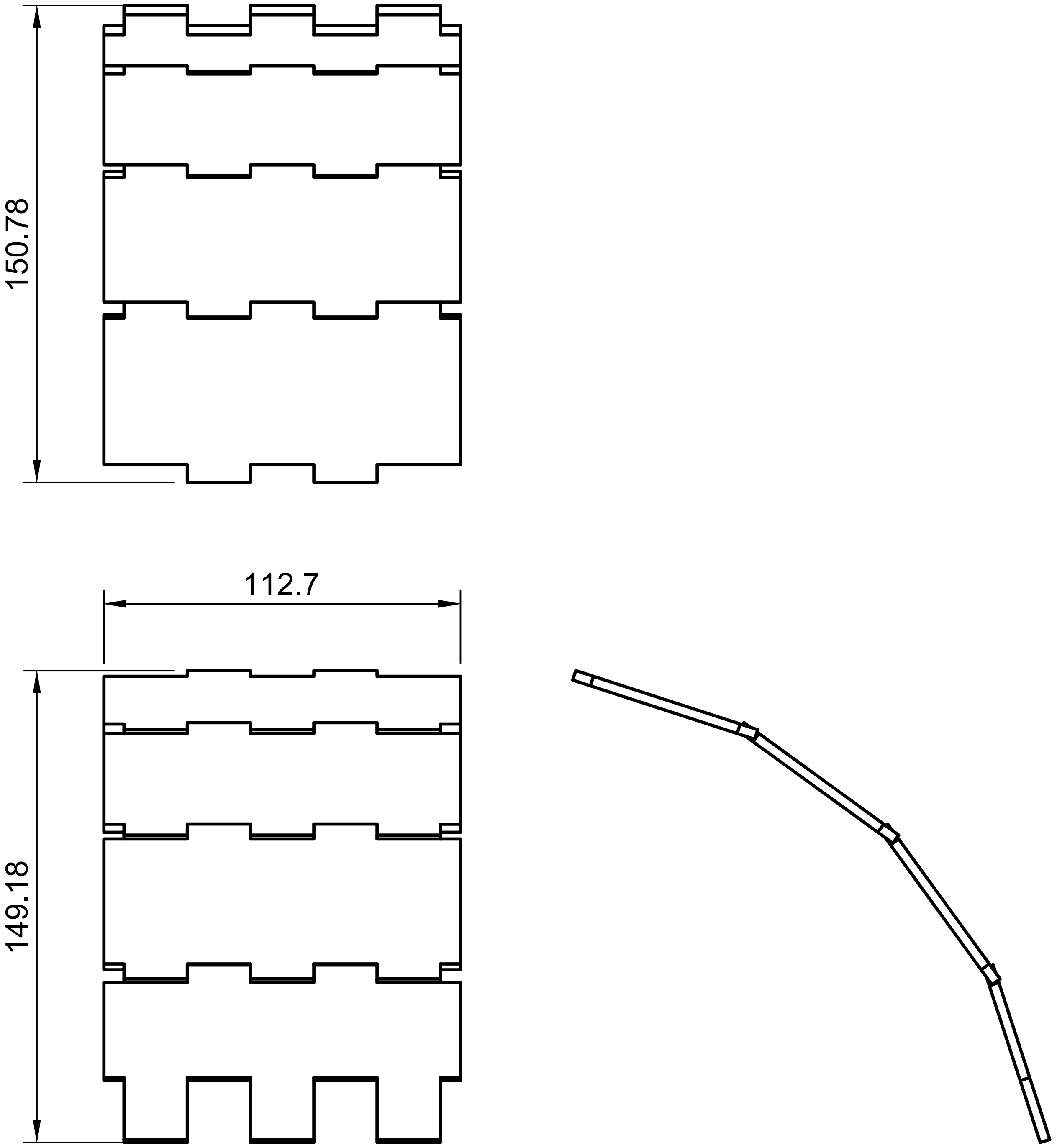


<table>
<tr><td>Dept.</td><td>Technical reference</td><td>Created by<br>Naman Daga 11/15/26</td><td colspan="3">Approved by</td></tr>
<tr><td colspan="2" rowspan="3"></td><td>Document type</td><td colspan="3">Document status</td></tr>
<tr><td rowspan="2">Title<br>Mini flow tank R2</td><td colspan="3">DWG No.</td></tr>
<tr><td>Rev.</td><td>Date of issue</td><td>Sheet<br>12/13</td></tr>
</table>

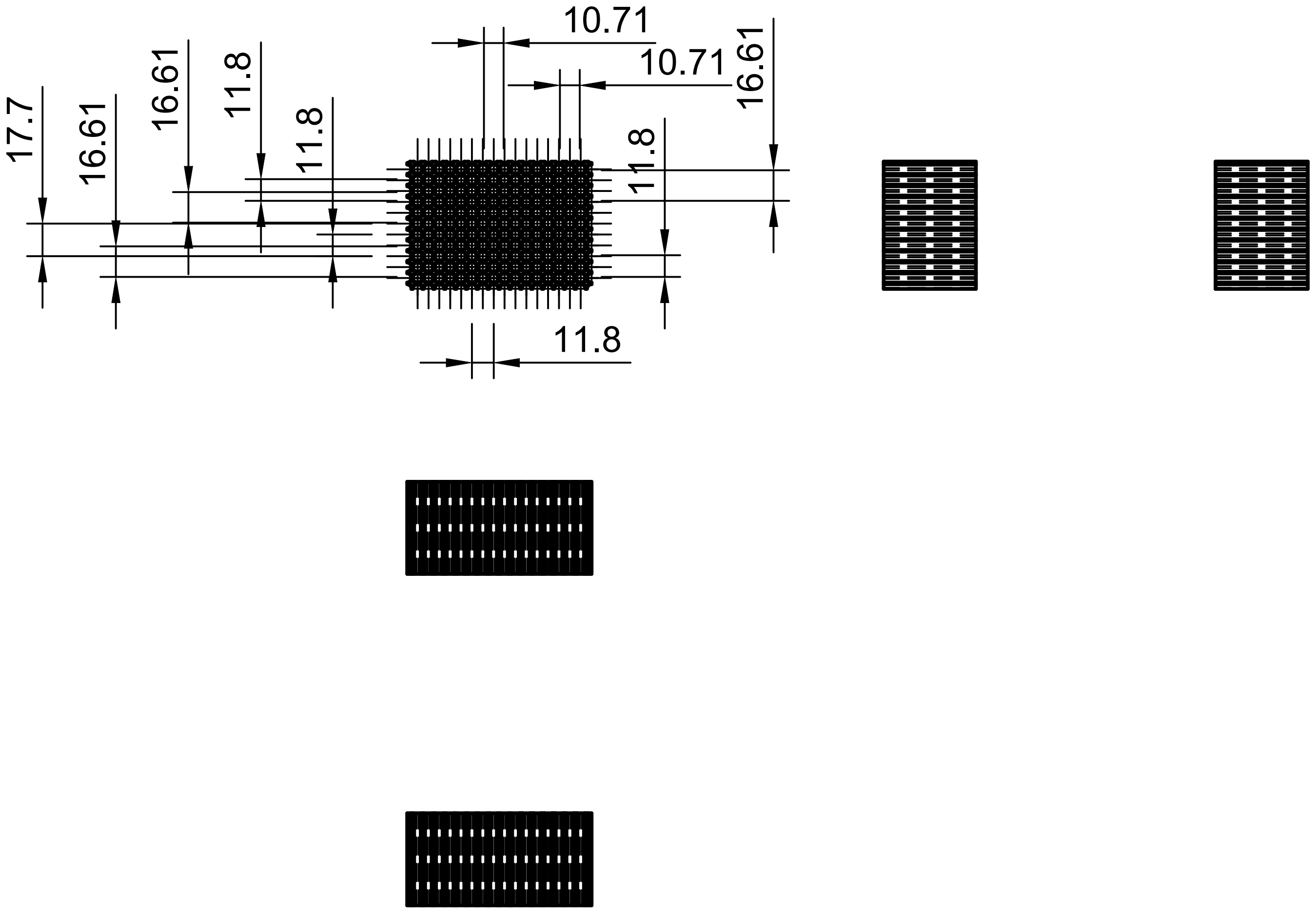


<table>
<tr><td>Dept.</td><td>Technical reference</td><td>Created by<br>Naman Daga 11/15/26</td><td colspan="3">Approved by</td></tr>
<tr><td colspan="2" rowspan="3"></td><td>Document type</td><td colspan="3">Document status</td></tr>
<tr><td rowspan="2">Title<br>Mini flow tank R2</td><td colspan="3">DWG No.</td></tr>
<tr><td>Rev.</td><td>Date of issue</td><td>Sheet<br>13/13</td></tr>
</table>
