## Supplementary material for "Compact recirculating flow tanks for biological experiments": Design files for both tanks: 3D models (STEP, Fusion 360), drawings (PDF), laser-cutting files (DXF) and 3D-printable parts (STL). See README.: README.txt

FLOW TANK SUPPLEMENTAL MATERIALS
Tytell and Daga, "Compact recirculating flow tanks for biological experiments"

Design files for building the large flow tank and the mini flow tank.


FILE TYPES
  .step   3D model. Opens in any CAD program (Fusion 360, SolidWorks, Onshape, FreeCAD).
  .f3z    Original Fusion 360 file, with the full design history.
  .pdf    Dimensioned drawings. Print at 100% scale.
  .dxf    Flat cutting outlines for a laser cutter or CNC router.
  .stl    Ready to 3D print.

Units: drawings and DXF files are in inches unless marked mm. STL files are in mm.


=====================================================================
LARGE TANK
=====================================================================

1. 3D model
   Large flow tank.step / .f3z
     The full tank: four acrylic sections, flanges, gaskets, vanes,
     curve pieces, access panel, propeller fairing and fasteners.

2. Drawings (PDF)
   Large tank overview drawing.pdf   Side view with main dimensions
   Front section drawing.pdf         Walls, flanges, curved inner wall,
                                     upper curve piece, vanes and spacers
   Upper curve piece and curve parts (inches).pdf
                                     Newer version (Jul 2025) of the
                                     upper curve piece sheets
   Working section drawing.pdf       Walls and flanges
   Back section drawing.pdf          Walls and flanges
   Back section new holes.pdf        Newer version (Aug 2024) of the back
                                     section sheets, with added holes
   Bottom section drawing.pdf        Walls, flanges and access panel
   Bottom section X insert drawing.pdf   X-shaped insert in the bottom section
   Flange drawing.pdf                Flanges that join the sections
   Propeller faring drawing.pdf      Fairing around the propeller

3. DXF cutting files (folder: DXF files inches)
   One file per acrylic piece, named by section:
     Front section     8 files   sides, formed profiles, flanges
     Working section   4 files   bottom, side, inside and outside flanges
     Back section     12 files   walls, inner pieces, removable top, flanges
     Bottom section    7 files   walls, flanges, access panel (top and bottom)
     Top curve side    1 file

4. 3D printed parts (STL, plus STEP for editing)
   Fast propeller                    For the higher speed range
   Slow propeller                    For the lower speed range
   Shaft holder (bearing guide)      Holds the bearing that guides the drive shaft

5. Motor mount
   Freestanding Motor Mount.step / .f3z   Aluminum (80/20) frame that holds
                                          the motor above the tank
   Freestanding motor mount drawing.pdf
   Motor face plate drawing.pdf           Plate that bolts the motor to the mount


=====================================================================
MINI TANK
=====================================================================

1. 3D model
   Mini flow tank R2.step / .f3z     The full mini tank

2. Drawings (PDF)
   Mini tank overview drawing.pdf    Side view with main dimensions
   Mini tank part drawings.pdf       One sheet per laser-cut piece

3. DXF cutting files (folder: Mini flow tank DXFs inches)
   13 files, one per laser-cut piece, all from 0.25 in acrylic:
     Front, Left Side, Right side, Bottom, Bottom Section Top,
     Working Section Bottom, Inner curve 4, Inner Curve bottom,
     Inner Diagonal, Outer curve 3, Outer curve bottom,
     Outer Diagonal, Mirror Support 2

4. 3D printed parts (STL)
   Small propeller.stl
   Shaft mount.stl                   Holds the motor shaft


=====================================================================
NOT INCLUDED
=====================================================================
   The aluminum frame under the large tank (standard 80/20 extrusion
   cut to length), the stairs, the motors and other bought parts.
   Part numbers for the motors are given in Table 1 of the paper.
