## Supplementary figures and images for "Compact recirculating flow tanks for biological experiments"

### Bottom section X insert drawing.pdf

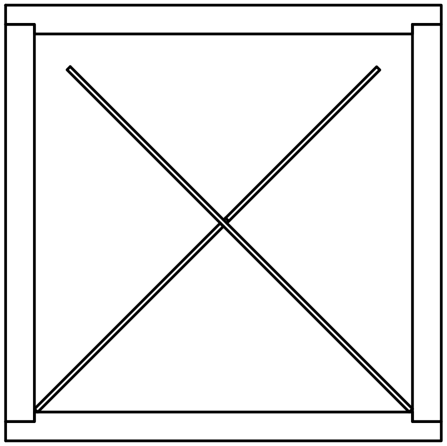

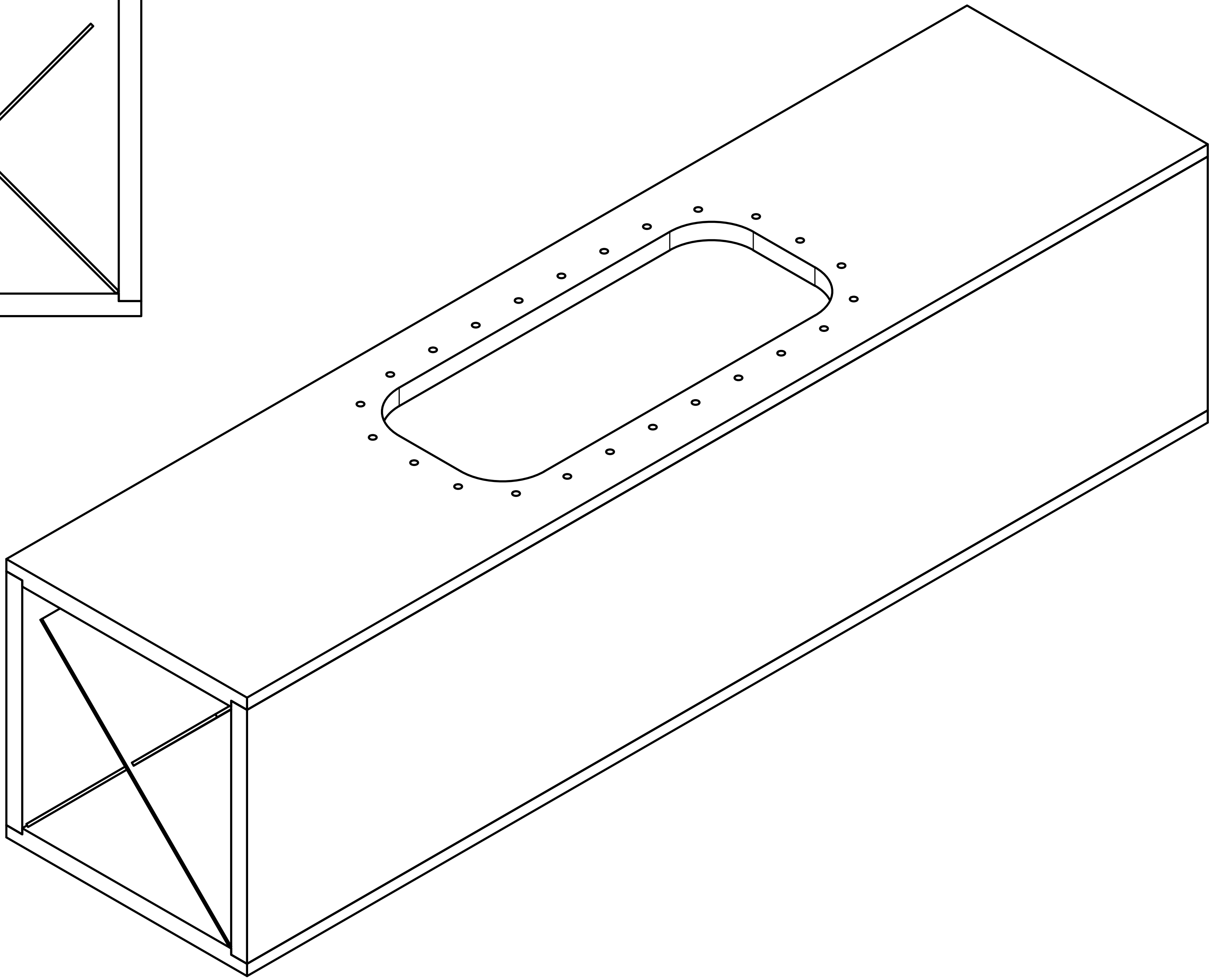

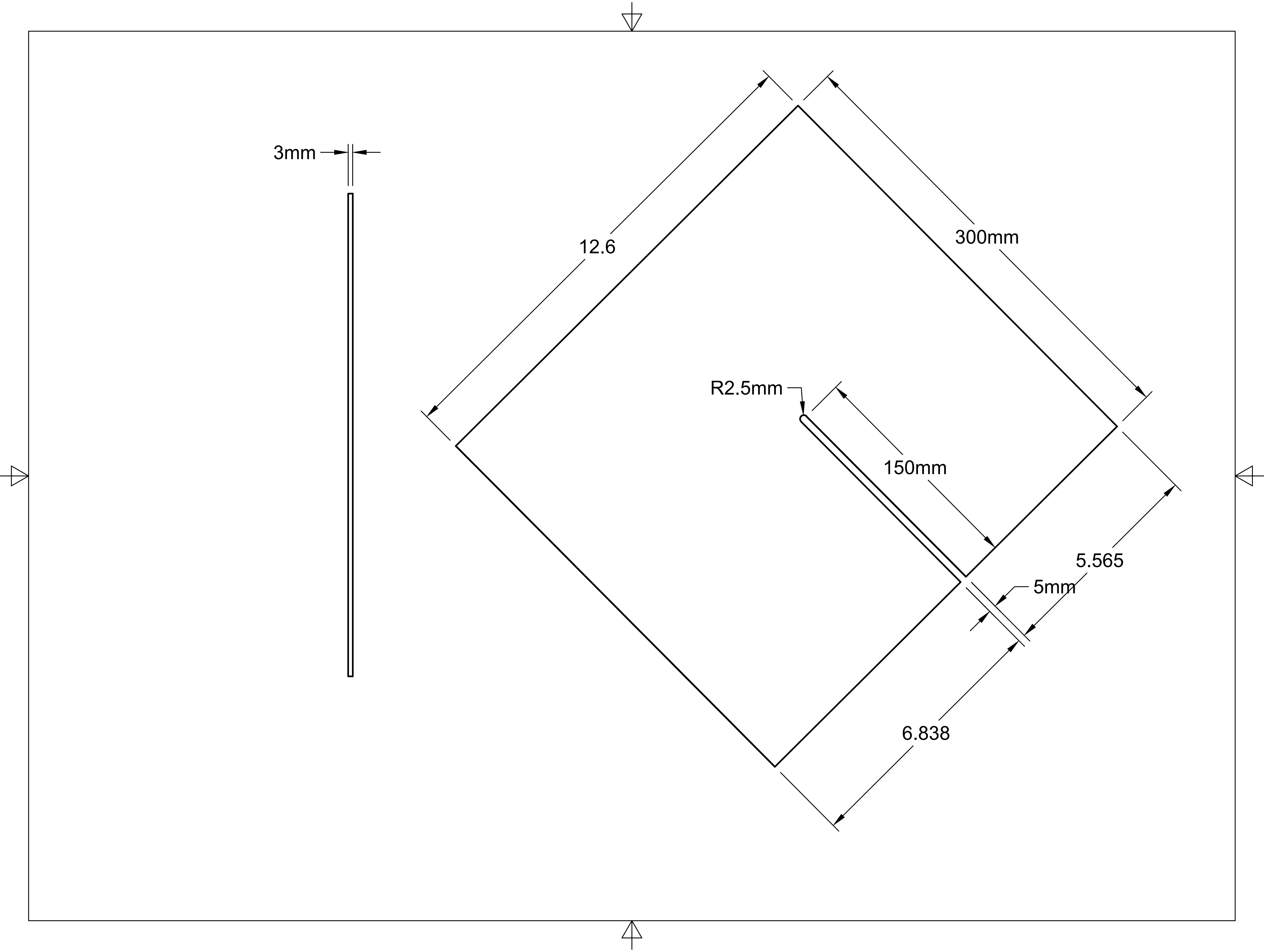

3mm
12.6
300mm
R2.5mm
150mm
5.565
5mm
6.838

### Freestanding motor mount drawing.pdf

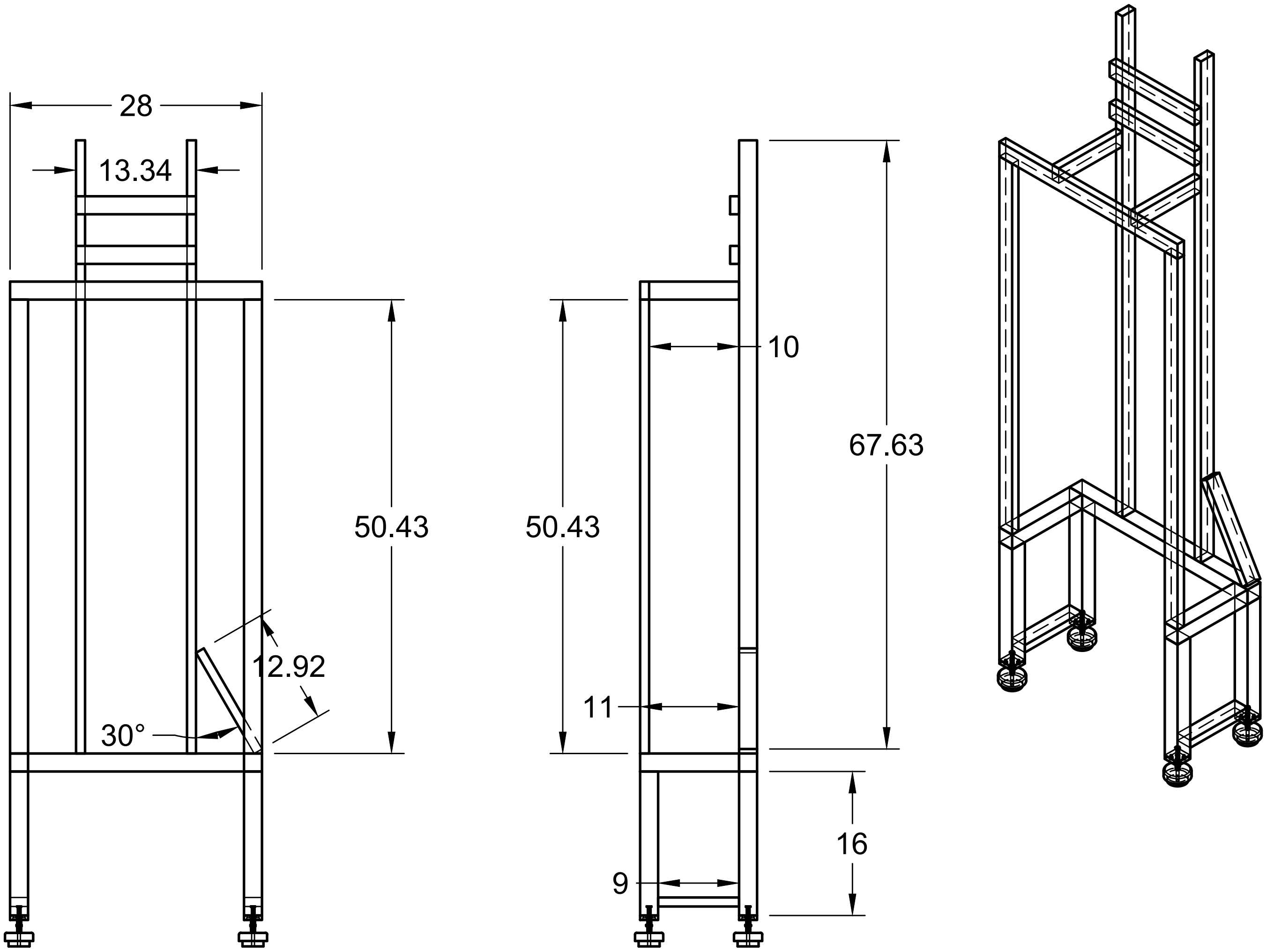


Freestanding motor mount
1:20

### Large tank overview drawing.pdf

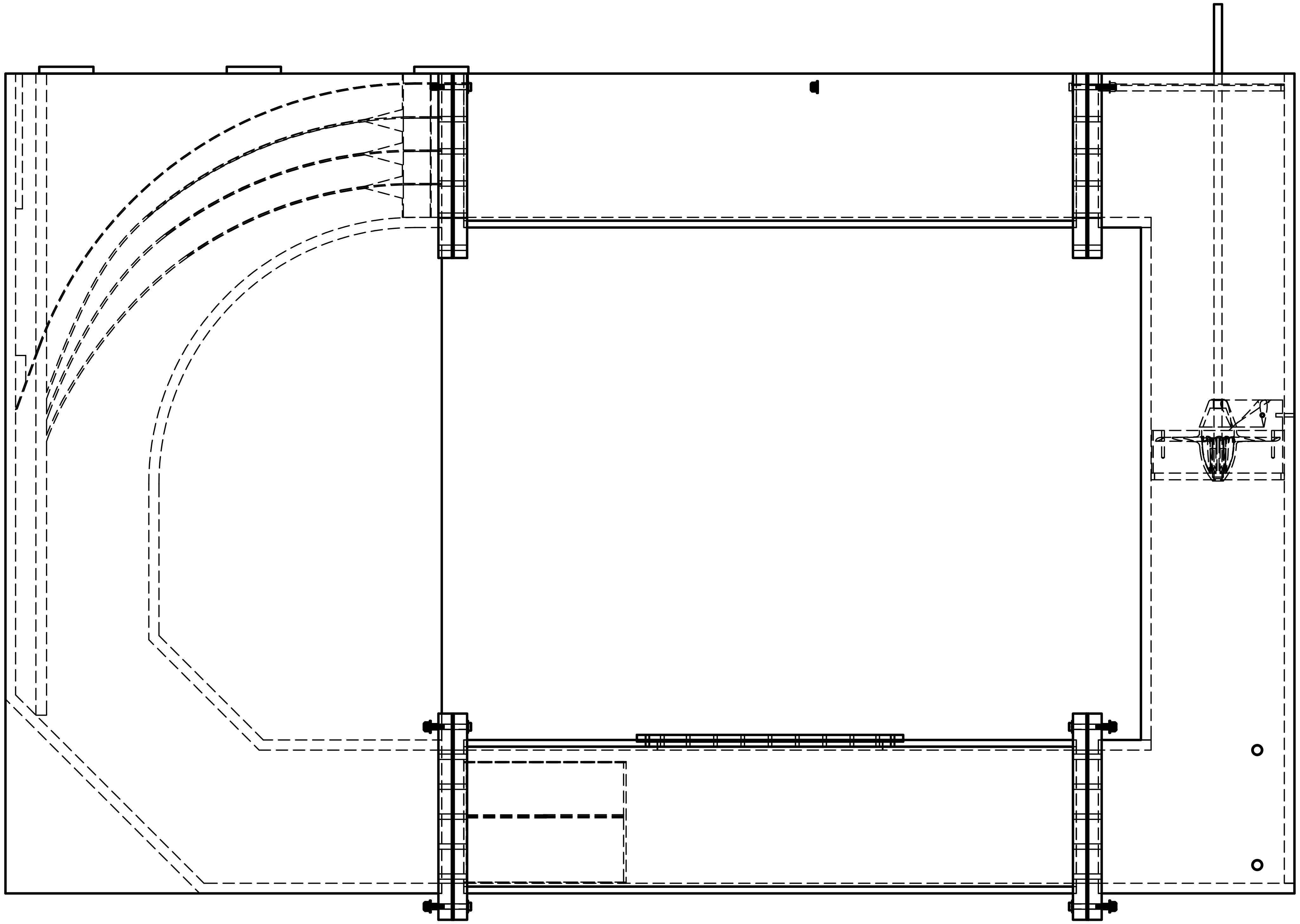

### Motor face plate drawing.pdf

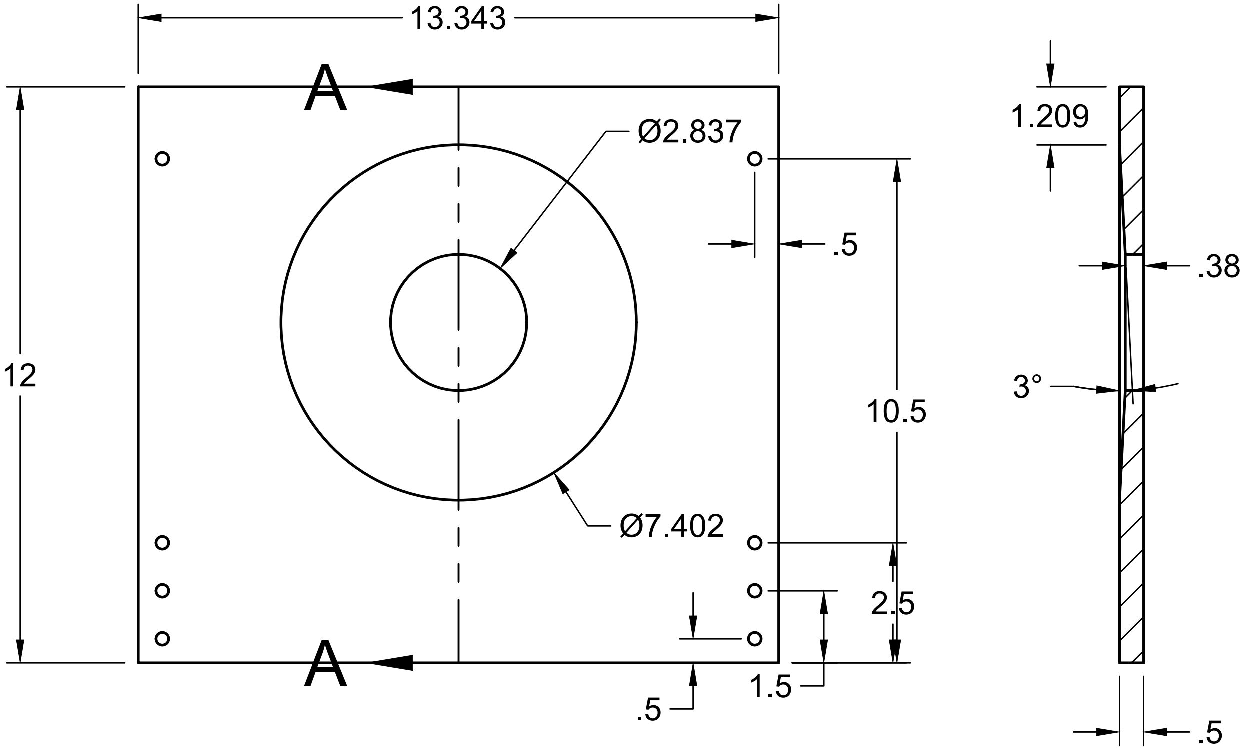


SECTION A-A
SCALE 1:4

### Propeller faring drawing.pdf

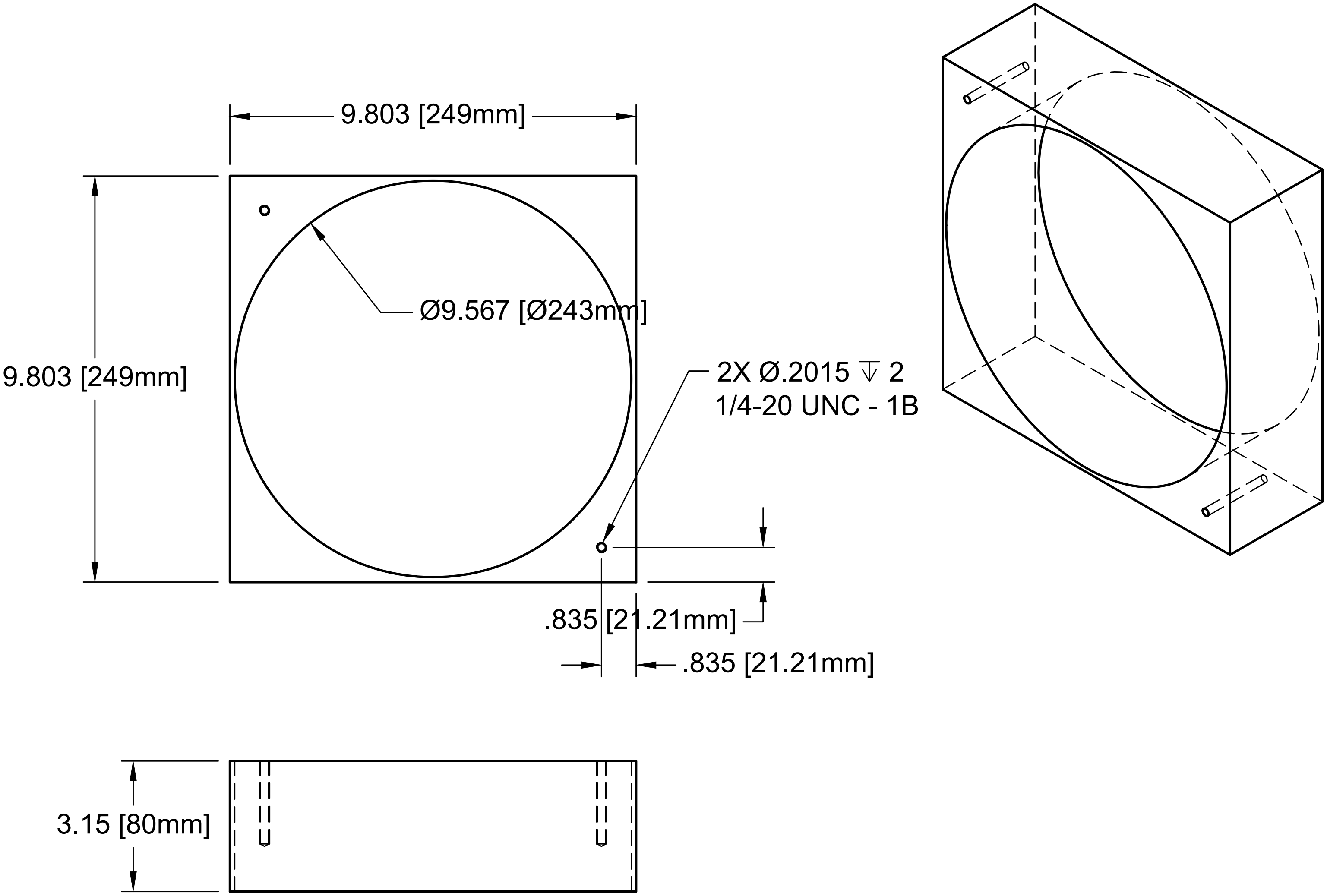


#### Propeller faring (1)

Propeller faring (1)

ABS Plastic

----

Scale: 1:4

Sheet: 1/1
